# Anthropogenic threats accelerate species extinction rates

**DOI:** 10.64898/2026.12.04.771353

**Authors:** Jörg Albrecht, Eike Lena Neuschulz, Aidin Niamir, Thomas Mueller, Matthias Schleuning

## Abstract

Estimates of species extinction rates have sparked intense debate over the true magnitude, trajectory, and drivers of global biodiversity loss^1–19^. This is largely because historical records are confounded by uncertain extinction timing and biases in species discovery, assessment, and detection^4,20–22^. Equally unresolved is how concurrent anthropogenic threats combine to shape extinction risk^23,24^. Here we use a Bayesian survival model across 148,763 species on the IUCN Red List to account for these uncertainties and biases, showing that global extinction rates have accelerated 2.8-fold since 1750. This acceleration reflects a regime shift from island-dominated extinctions before 1900 to rapidly rising rates on continents (8.4-fold) and in freshwater ecosystems (16.4-fold). Counterfactual simulations attribute 55% of historical extinctions to anthropogenic threats, chiefly invasive species, habitat loss, and direct exploitation. Threats neither add up nor amplify one another. Instead, a species’ extinction risk is governed by its dominant threat, and weaker threats become unmasked as the dominant threat is removed. Slowing species loss therefore requires prioritized conservation interventions that simultaneously address multiple threats, which could prevent up to 54% of projected extinctions this century. Our estimates and forecasts provide a quantitative benchmark for informing progress towards global conservation targets.

## Main text

Species extinctions are irreversible and can have far-reaching consequences for biosphere integrity and human well-being^25–28^. Consequently, extensive effort has been dedicated to quantifying the pace at which species extinctions have occurred since pre-industrial times^1–14^. Yet, these efforts have yielded conflicting conclusions regarding the true magnitude and trajectory of global biodiversity loss^15–17^. In particular, it remains contested whether extinction rates are accelerating, constant, or decelerating^13–18^. Similarly, it remains unclear to what extent specific anthropogenic threats have driven species extinctions^19^, and whether concurrent threats add up independently, amplify one another, or are masked by a species’ dominant threat. This distinction directly determines whether single-threat conservation interventions succeed or fail^23,24^.

This uncertainty arises largely because existing methods for estimating extinction rates do not fully account for how species are discovered, assessed for extinction risk, and documented as extinct (Figure 1 a,b). First, a species enters the historical record only if it survives long enough to be discovered and named^4^, excluding species that vanished earlier (a statistical filter known as ‘left-truncation’; Figure 1 a,b). Second, extinction is rarely witnessed directly^20,21^. For extant species, we know only that they remained alive at their latest assessment, whereas extinctions occur within uncertain windows bounded by discovery, last confirmed sightings, and formal extinction listing (‘right- and interval-censoring’; Figure 1 a,b). Third, biodiversity records are shaped by three systematic biases that pull estimated rates and trajectories in opposing directions (Figure 1 b). ‘Discovery bias’ inflates recent rates and exaggerates acceleration because widespread, resilient species were described earlier than narrow-range, vulnerable species^22^; ‘assessment bias’ inflates apparent rates in partially assessed groups because Red List evaluations disproportionately target species already suspected to be at risk. Conversely, ‘detection bias’ inflates earlier rates and masks acceleration because rare species often persist undetected for years to decades after their last sighting, so equating last sightings with extinction dates shifts losses backwards in time^21^.

**Figure 1.**
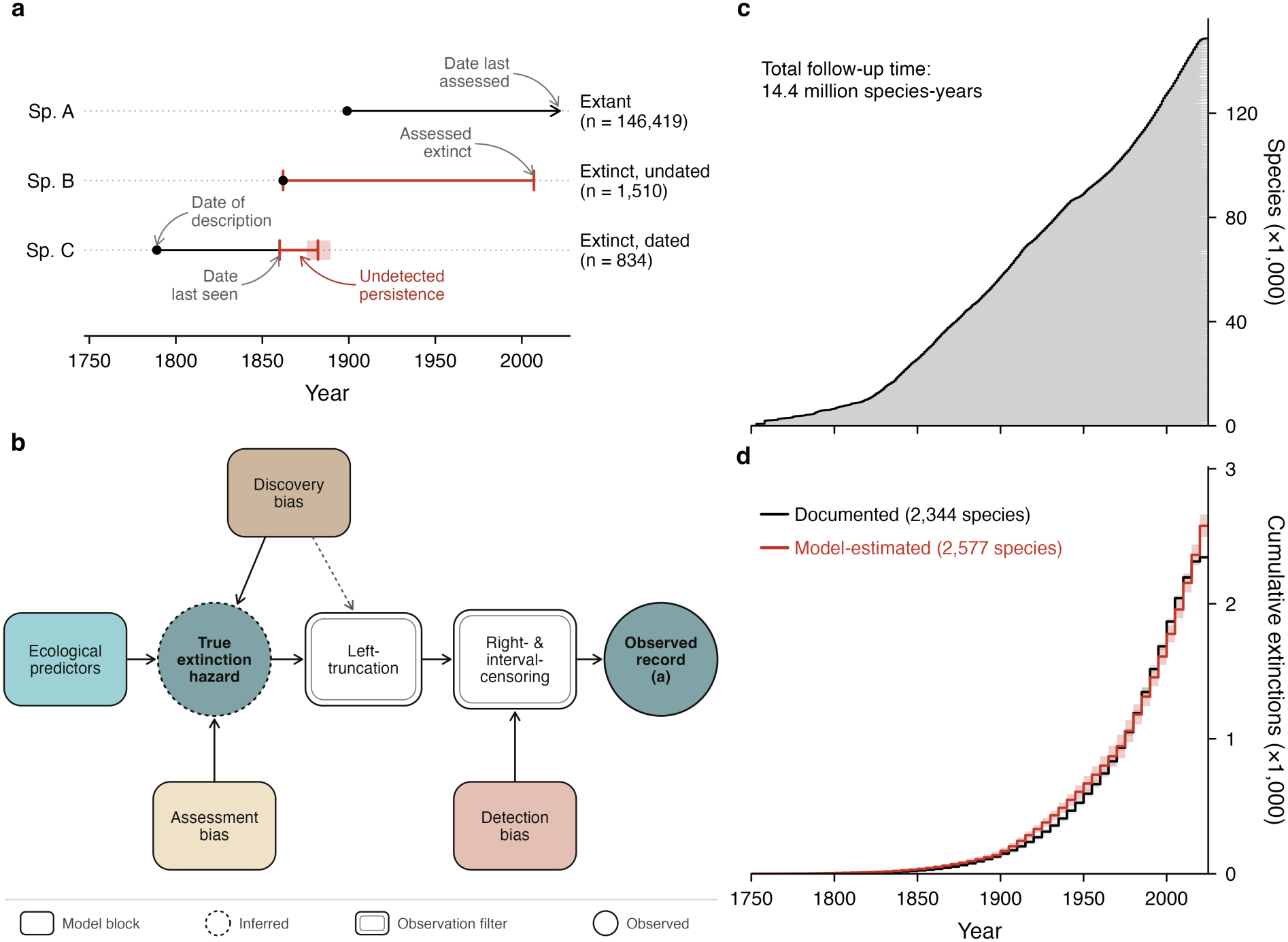
Conceptual framework for estimating extinction rates from left-truncated and censored biodiversity records. **a**, Representative species observation histories (1750–2025) illustrating delayed entry at scientific description (black points) and three empirical Red List observation regimes: extant species right-censored at their last assessment (Sp. A; arrow; *n* = 146,419), extinct species without dated sightings interval-censored between description and extinction assessment (Sp. B; red interval; *n* = 1,510), and extinct species with dated last sightings bounded by posterior undetected persistence (Sp. C; red interval and shaded 90% credible interval on the upper bound; *n* = 834; full sub-regime classification in Extended Data Table 1). **b**, Directed acyclic graph of the data-generating and observation model. Ecological predictors, discovery bias, and assessment bias govern the inferred true extinction hazard, which passes through observation filters (left-truncation and right-/interval-censoring informed by detection bias) to produce the observed Red List record (**a**; full parameter-annotated graph in Extended Data Fig. 1). **c**, Cumulative species under follow-up across all assessed taxa since 1750 (14.4 million species-years). **d**, Cumulative documented extinctions (black stepped line and grey 90% interval reflecting sighting-bound uncertainty; 2,344 species) and model-estimated historical extinctions (red stepped line and 90% credible interval; 2,577 [2,494, 2,661] species) in 5-year bins (1750–2025). Apparent plateaus in species assessments (**c**) and documented extinctions (**d**) in recent decades reflect lags between scientific description, Red List evaluation, and formal extinction verification.

To overcome these limitations, we developed a hierarchical Bayesian survival model that jointly accounts for left-truncation, right- and interval-censoring, and discovery, assessment, and detection biases (Figure 1 b; Extended Data Fig. 1; *Methods*). We applied this model to 148,763 species across 13 major taxonomic groups on the IUCN Red List (version 2026-1)^29^, spanning 14.4 million species-years of follow-up and 2,344 documented extinctions (Figure 1 c,d; Extended Data Table 1). Alongside formally Extinct (EX) and Extinct in the Wild (EW) species, we included Critically Endangered species flagged as Possibly Extinct or Possibly Extinct in the Wild (CR(PE) and CR(PEW); *Methods*), because conservative standards of proof often delay formal extinction declarations^4,30,31^. For each species, we compiled whether it is confined to islands (island endemic), the ecosystems (terrestrial, freshwater, or marine) and biogeographic realms it inhabits, and its exposure to six major anthropogenic threats (habitat loss, direct exploitation, invasive species, pollution, climate change, and disturbance). The model directly estimates how concurrent threats shape extinction risk: whether they add up, amplify one another, or are masked by a species’ dominant threat (*Methods*).

Using the onset of systematic taxonomy in 1750 as our baseline, we estimated how extinction rates changed across three historical periods (1750–1900, 1900–1975, and 1975–2025) for island-endemic and continental species, ecosystems, biogeographic realms, and taxonomic groups. We then projected extinction trajectories to 2100 and ran counterfactual (‘what-if’) simulations across all 64 possible combinations of the six threats, allowing us to attribute past extinctions to each threat and identify the most effective conservation strategies for the twenty-first century.

### Global acceleration of extinction rates

After accounting for observational uncertainties and biases (Extended Data Figs. 1–3), we found that global extinction rates have accelerated 2.8-fold since 1750 (posterior probability of acceleration, *P* > 0.99; Figure 2 a; Extended Data Table 2). Rates rose from 53 extinctions per million species-years (E/MSY) in 1750–1900 to 149 E/MSY in 1975–2025, with no evidence of a recent plateau or slowdown. Comparing species confined to islands with continental species reveals a geographic shift behind this acceleration (Figure 2 b). Island endemics experienced persistently high extinction rates across the entire 275-year record, from 177 E/MSY before 1900 to 224 E/MSY in recent decades (1.2-fold, *P* = 0.89), reflecting the acute vulnerability of isolated, small-ranged island species to hunting, invasive predators, and habitat loss^4,30,32^. In contrast, extinction rates among continental species climbed from a low pre-1900 baseline of 15 E/MSY to 125 E/MSY in recent decades, an 8.4-fold increase (*P* > 0.99; Figure 2 b). The epicentre of global extinctions has thus expanded from historically vulnerable islands to continents, driving the overall acceleration.

**Figure 2.**
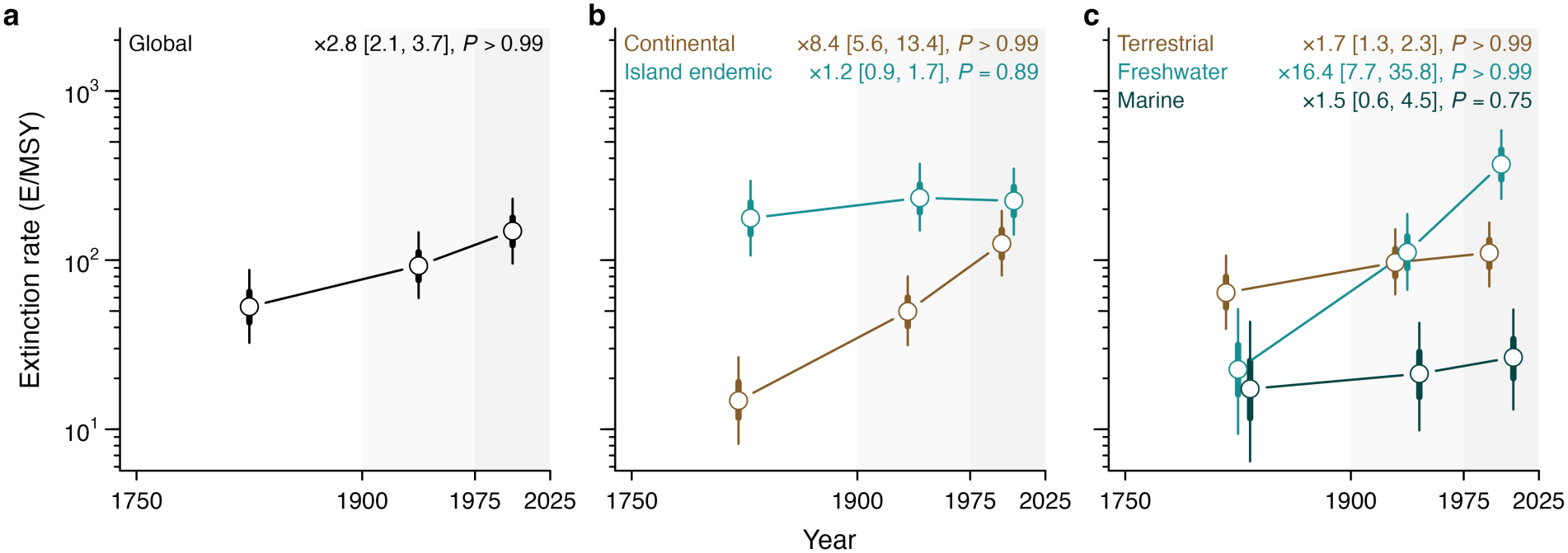
Acceleration of global extinction rates. **a**, Global extinction rates (E/MSY) across three historical periods (1750–1900, 1900–1975, and 1975–2025). **b**, Extinction trajectories stratified by island endemism (Continental versus Island endemic). **c**, Extinction trajectories stratified by ecosystem (Terrestrial, Freshwater, and Marine). Points denote posterior medians; thick and thin vertical bars denote 50% and 90% credible intervals, respectively. Annotations report fold-acceleration (median [90% credible interval]) comparing recent (1975–2025) with pre-1900 (1750–1900) rates; *P*, posterior probability of acceleration. See Extended Data Table 2 for numerical summaries and credible intervals.

We next compared extinction rates across the world’s eight biogeographic realms and found strong acceleration in six of them (*P* ≥ 0.95; Extended Data Fig. 4; Extended Data Table 2). Across all realms, relative increases ranged from 15.2-fold in the continental temperate Nearctic (156 E/MSY) to 1.6-fold in Australasia (70 E/MSY; *P* = 0.88). Notably, Oceania reached the highest recent extinction rate of any realm (376 E/MSY), rising 4.9-fold from 76 E/MSY before 1900 (Extended Data Fig. 4g).

When we examined differences across ecosystems, extinction trajectories diverged strongly among freshwater, terrestrial, and marine species (Figure 2 c; Extended Data Table 2). Extinction rates in freshwater ecosystems increased 16.4-fold, from 23 E/MSY before 1900 to 369 E/MSY in recent decades (*P* > 0.99), whereas rates in terrestrial ecosystems rose more moderately (1.7-fold, from 64 to 110 E/MSY; *P* > 0.99). In contrast, estimated rates in marine ecosystems remained substantially lower (17 to 27 E/MSY) with uncertain acceleration (1.5-fold, *P* = 0.75). Elevated terrestrial and especially freshwater rates reflect global land-use change alongside the alteration, fragmentation, and degradation of rivers, lakes, and wetlands^33,34^. Lower marine rates likely stem both from broader, more connected populations that buffer marine species against extinction^35,36^ and from severe challenges in discovering marine species^37^ and verifying extinctions^38,39^.

Finally, to determine whether rising extinction risk was a general phenomenon or confined to a few vulnerable taxa, we stratified trajectories by taxonomic group and found that extinction rates accelerated strongly in nine of the 13 groups since 1750 (*P* ≥ 0.95; Extended Data Fig. 5; Extended Data Table 2). Across all groups, long-term changes ranged from a 21.6-fold increase in fishes (267 E/MSY) to little net change in reptiles (1.0-fold; 70 E/MSY) and birds (1.0-fold; 171 E/MSY), while amphibians reached the highest recent rate (515 E/MSY; 8.8-fold). However, extinction rates declined or plateaued after 1900– 1975 in mammals (363 to 241 E/MSY), birds (244 to 171 E/MSY), insects (114 to 74 E/MSY), and flowering plants (52 to 56 E/MSY; Extended Data Fig. 5c,h,j,k). These patterns likely reflect the early loss of the most vulnerable species^4,32^ and targeted conservation efforts, especially for mammals and birds, that have prevented recent extinctions^40–42^. In species-rich plants and invertebrates, sparse resurveys leave some recently lost species unflagged and still listed as extant, which may further dampen estimated 1975–2025 rates^12^.

Quantifying the three observational biases explains why previous studies reached no consensus about global extinction trajectories^13–18^, as each bias strongly distorts raw historical records (Extended Data Figs. 1–3). First, earlier-described species occupy broader geographic ranges (Supplementary Fig. 1) and face lower threat levels today (Supplementary Fig. 2); correspondingly, species described in 1975–2025 carry a 3.5-fold [3.0, 4.1; 90% credible interval] higher intrinsic extinction risk than those described before 1900 (discovery bias; Extended Data Fig. 1; Supplementary Fig. 3). Second, preferential evaluation of at-risk species in partially assessed groups inflates their apparent extinction rates 2.2-fold [1.5, 3.1] relative to fully assessed groups (assessment bias; Extended Data Fig. 1). Third, we estimated that extinct species remained unverified for an average of 22.2 [16.7, 28.2] years after their last sighting, ranging from 14.0 [5.2, 25.4] years in gymnosperms to 32.3 [27.6, 37.1] years in amphibians (detection bias; Extended Data Fig. 2). Equating last sightings with extinction dates therefore systematically back-dates extinctions and masks recent acceleration^15,16,21^. Simulations from the fitted model (posterior predictive checks) confirmed that jointly accounting for all three biases reproduced cumulative documented extinctions across 1750–2025 globally and in 12 of 13 taxonomic groups (95.2% of 5-year intervals within 90% predictive intervals; Extended Data Fig. 3), with only recent mollusc extinctions exceeding model predictions.

Sensitivity analyses confirmed that our acceleration estimates were robust across model formulations and data assumptions (*Methods*; Supplementary Fig. 4). Specifically, global, continental, and freshwater acceleration remained unaffected by how concurrent threats were combined, how threat severity was coded, whether all threats acted from 1750 onwards, or whether we controlled for per-species assessment frequency and unscored threats. By contrast, omitting individual bias corrections shifted estimated trajectories in the predicted directions (Supplementary Fig. 4). Ignoring discovery bias exaggerated global acceleration, ignoring assessment bias inflated rates across all periods, and ignoring detection bias (equating last sightings with extinction dates) inflated pre-1900 rates and dampened global acceleration. Excluding possibly extinct (CR(PE) and CR(PEW)) species likewise lowered recent global rate estimates because recent disappearances rarely receive immediate EX listings. Even in both latter checks, however, strong acceleration persisted on continents and in freshwater ecosystems (Supplementary Fig. 4).

### Decomposing the drivers of extinction

To understand which factors shape differences in extinction risk across species, we partitioned the variation explained by the ecological predictors in our model (*R*^2^ = 0.51–0.61; *Methods*; Supplementary Table 1). This reveals a regime shift underlying the global acceleration of extinction rates (Figure 3 a). Before 1900, island endemism was the largest source of explained variation (31%), but its share fell to 3% in recent decades as continental extinction rates rose towards island levels. Meanwhile, ecosystem (rising from 8% to 22%) and taxonomic group (from 24% to 36%) explained growing shares as extinction risk diverged between freshwater and terrestrial or marine ecosystems and between heavily affected groups (such as amphibians, fishes, molluscs, and crustaceans) and less affected taxa. Biogeographic realm contributed steadily across all periods (20–25%), whereas the share explained by anthropogenic threats rose from 12% before 1900 to 19% thereafter (Figure 3 a; Supplementary Fig. 5; Supplementary Table 1).

**Figure 3.**
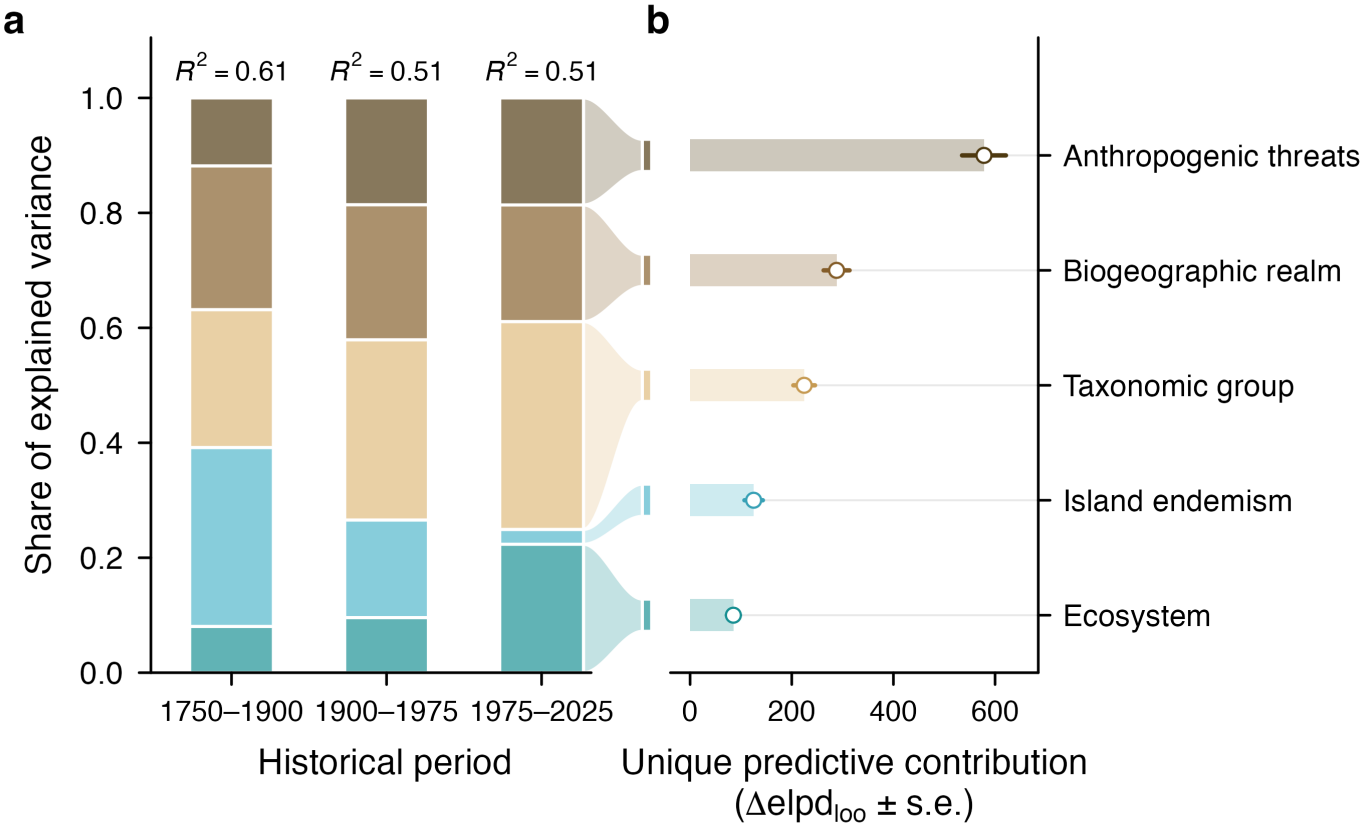
Variance partitioning and out-of-sample predictive importance of extinction drivers. **a**, Shares of hazard variance explained by the five ecological predictor blocks across three historical periods (1750–1900, 1900–1975, and 1975–2025) after conditioning out discovery and assessment biases, summing strictly to 1.0 within each period (full seven-block direct, marginal, and unique variance partitioning and between-block correlations in Supplementary Fig. 5 and Supplementary Table 1). Ecological explanatory power (Kent & O’Quigley *R*^2^)^43^ is annotated above each bar. **b**, Unique out-of-sample predictive contribution of each ecological block, measured as the drop in expected log pointwise predictive density (*Δ*elpd_loo_ ± s.e.) when each block is omitted from the full model (evaluated via species-level leave-one-out cross-validation; *N* = 148,763 species; Supplementary Tables 1 and 2). Connecting ribbons link the 1975–2025 variance shares in **a** to the corresponding predictor blocks in **b**.

Yet explaining broad variation in risk is distinct from predicting which individual species go extinct. We therefore removed predictor blocks one at a time, which reveals that anthropogenic threats provide by far the largest unique gain in out-of-sample predictive accuracy (*Methods*; Figure 3 b; Supplementary Tables 1 and 2). Omitting anthropogenic threats reduced expected log pointwise predictive density (*Δ*elpd_loo_) by 578 ± 43 (estimate ± s.e.), roughly twice the drop from omitting biogeographic realm (288 ± 26) and far larger than omitting taxonomic group (224 ± 21), island endemism (125 ± 18), or ecosystem (85 ± 13). Thus, while geography, ecosystem, and taxonomic group govern broad differences in baseline vulnerability across species, exposure to anthropogenic threats primarily determines which species go extinct.

### Dominant threats drive extinctions

To quantify the impact of human pressures, we conducted counterfactual simulations across all 64 threat combinations (*Methods*). These simulations indicate that 55% [52%, 57%] of model-estimated historical extinctions up to 2025 (1,414 of 2,577 species) are attributable to the six documented anthropogenic threats, while the remaining 45% reflect baseline extinction risk, including unrecorded human pressures alongside intrinsic geographic, ecological, and taxonomic vulnerability (Figure 4 a). Partitioning these impacts across individual threats (Shapley attribution; *Methods*) reveals that two pressures accounted for nearly four-fifths of attributable extinctions (Figure 4 b): invasive species (40%; 562 species) and habitat loss (39%; 552 species), followed by direct exploitation (14%; 200 species), pollution (4.4%; 63 species), climate change (1.6%; 23 species), and disturbance (1.1%; 16 species). The small share of historical extinctions attributed to climate change partly reflects that sustained modern global warming accelerated from the 1970s onwards^44^ and emerged above pre-industrial climate variability across most continents only in the late twentieth century^45^ (*Methods*).

**Figure 4.**
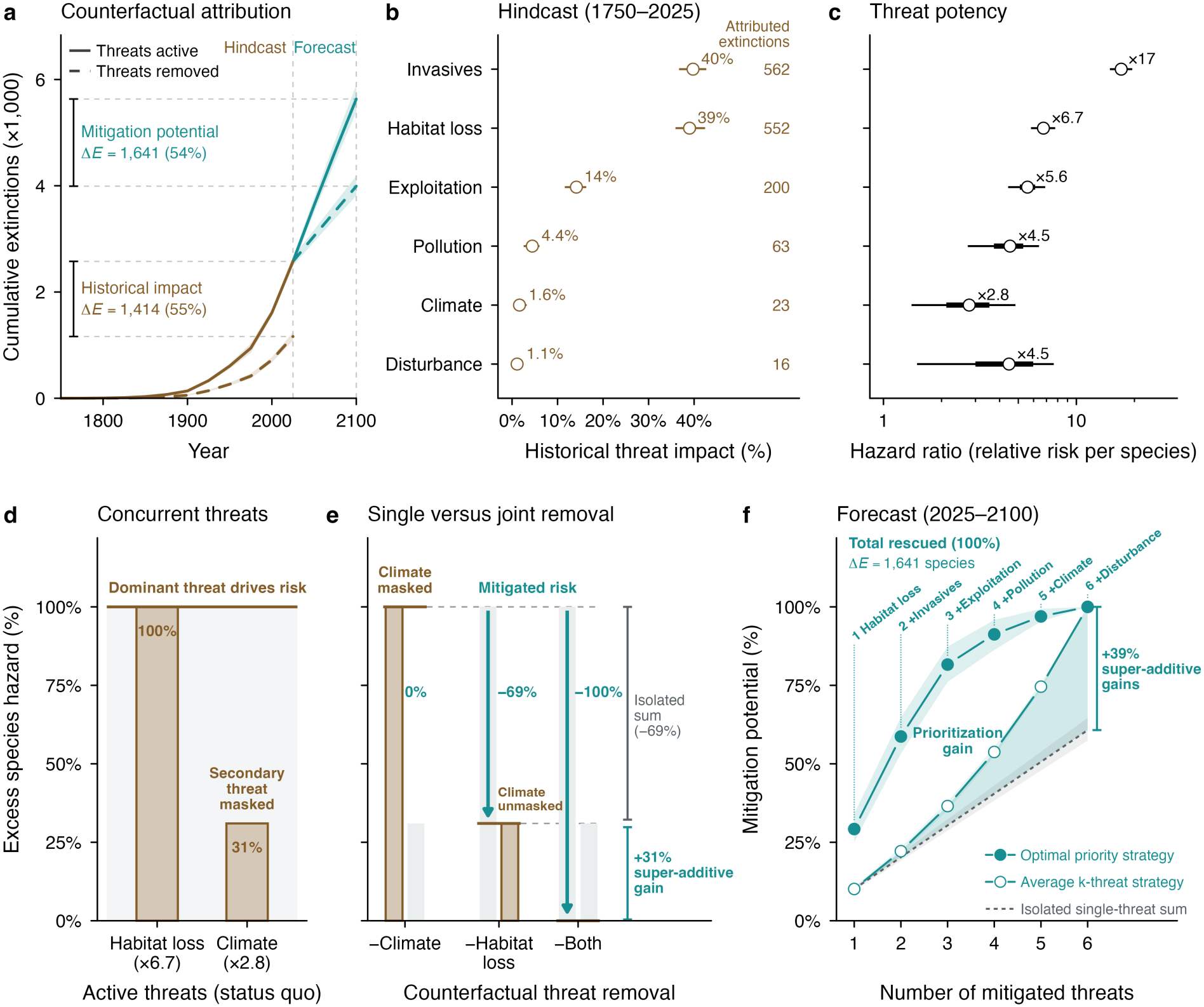
Counterfactual threat attribution, dominant-threat masking, and multi-threat mitigation strategies. **a**, Cumulative global species extinctions from 1750 to 2100 under active threats (solid line) versus counterfactual removal of all six anthropogenic threats (dashed line; shaded ribbons denote 90% credible intervals). Vertical dashed lines mark 2025 and 2100, separating historical impact (1750–2025; *ΔE* = 1,414 species, 55% of estimated losses) from future mitigation potential (2025– 2100; *ΔE* = 1,641 species, 54% of projected losses). **b**, Shapley attribution of historical threat-driven extinctions (1750–2025) across the six threats (percentage shares of attributable losses; points, posterior medians; thick and thin bars, 50% and 90% credible intervals; attributed species counts at right). **c**, Per-species threat potency, expressed as marginal hazard ratios at full threat severity (medians with 50% and 90% credible intervals). **d**, Dominant-threat masking under empirical competing-risks crowding (ω_cr_ = 0.016) for a species facing concurrent habitat loss and climate change: the dominant threat governs active excess hazard while the secondary threat is masked. **e**, Counterfactual single versus joint threat removal: abating only the masked secondary threat (−Climate) yields negligible relief, abating only the dominant threat (−Habitat loss) unmasks residual climate risk, and joint abatement (−Both) unlocks super-additive conservation gains above the isolated single-threat sum. **f**, Forecast of mitigation potential (2025–2100; *ΔE* = 1,641 species = 100%) across strategy sizes (*k* = 1−6 mitigated threats), comparing the optimal priority strategy (filled circles and 90% credible ribbon), the average *k*-threat strategy (open circles), and the isolated single-threat sum (dashed line), illustrating the prioritization gain and super-additive conservation gains.

The ranking of threats reflects both their per-species potency and their prevalence. In our model, invasive species are by far the most potent threat, multiplying a species’ extinction risk 17-fold (Figure 4 c). This is consistent with the rapid collapse of isolated island and freshwater species once natural geographic barriers are breached^46^. By comparison, habitat loss (6.7-fold), direct exploitation (5.6-fold), pollution (4.5-fold), disturbance (4.5-fold), and climate change (2.8-fold) carry lower per-species potency. Yet despite its lower per-species potency^47^, habitat loss matches invasions in attributed extinctions because land-use change and freshwater degradation affect a far larger pool of species^33,34^. Thus, whereas local population- and community-scale syntheses rank habitat loss well ahead of invasions^47–49^, our results show that the extreme per-species potency of biological invasions makes them equally prominent in global species extinctions.

To test whether concurrent anthropogenic threats add up independently, amplify one another, or are masked by a species’ dominant threat^23,24^, we estimated a continuous interaction parameter across these regimes (*ω*_cr_, spanning 0 for pure dominant-threat masking, 0.5 for additive risk, and 1 for multiplicative risk; *Methods*). Our estimates show that global extinction risk concentrates in the dominant-threat regime (*ω*_cr_ = 0.016 [0.002, 0.049]; Supplementary Fig. 6; Supplementary Tables 2 and 3). For any species facing multiple threats, extinction risk is dictated almost entirely by its single strongest active threat, masking the effects of weaker concurrent threats (Figure 4 d). This dominant-threat masking limits the effectiveness of isolated conservation interventions (Figure 4 e). Removing a weaker secondary threat alone yields virtually no reduction in risk, whereas removing only the dominant threat provides partial relief before secondary threats are unmasked to sustain elevated risk. Fully eliminating threat-driven risk therefore requires tackling concurrent threats together, which yields larger gains than the sum of isolated interventions (super-additive conservation gains; Figure 4 e).

### Integrated conservation interventions can halve future extinctions

If recent extinction rates persist, we project that 3,057 [2,880, 3,263] assessed species will go extinct between 2025 and 2100 (more than across the entire preceding 275 years), bringing cumulative losses since 1750 to 5,633 [5,391, 5,895] species (Figure 4 a). These projections hold current threat levels constant and represent a conservative baseline of future extinctions. In particular, they omit potential climate tipping points^23,50^ and likely underestimate future impacts of accelerating twenty-first-century climate change on species extinctions^51,52^. Eliminating the six modelled anthropogenic threats could prevent 54% [51%, 56%] of projected extinctions (1,641 [1,531, 1,768] species; Figure 4 a). However, because 52,406 species (over a third of those evaluated) face two or more concurrent threats (Supplementary Table 4), isolated single-threat interventions add up to only 61% of these preventable losses (998 species). Integrated interventions across all six threats yield the remaining 39% [35%, 43%] (643 species) as super-additive conservation gains (Figure 4 f; Extended Data Fig. 6; Supplementary Table 4).

Strategically prioritizing threat mitigation delivers substantially larger gains than untargeted conservation interventions (Figure 4 f). Globally, halting habitat loss alone captures 29% of preventable extinctions; pairing it with invasive species control raises this share to 59%, and sequentially curbing direct exploitation, pollution, and climate change reaches 82%, 91%, and 97%, respectively (Figure 4 f). Optimal priority sequences differ predictably across biogeographic realms, ecosystems, and taxonomic groups (Extended Data Figs. 7 and 8). Across continental realms (especially the Afrotropics, Neotropics, Palearctic, and Indomalaya) and terrestrial and freshwater ecosystems, halting habitat loss is the top priority, complemented by curbing direct exploitation on land and both pollution and direct exploitation in freshwater ecosystems (Extended Data Fig. 7). Conversely, for island endemics and across Oceania and Australasia, controlling invasive species ranks first, followed by habitat protection and curbing direct exploitation (Extended Data Fig. 7). These prioritized strategies align closely with empirical evidence that optimal conservation interventions are context-dependent, with habitat conservation, invasive species control, and sustainable harvesting delivering the greatest real-world conservation gains^41,42,53^.

Sensitivity analyses also confirmed that dominant-threat masking persisted across all models (*Methods*; Supplementary Fig. 6). The hierarchy of per-species threat potencies likewise remained largely unchanged: invasive species ranked far ahead of habitat loss and direct exploitation, followed by pollution, disturbance, and climate change (Supplementary Fig. 6). Moreover, the shares of historical and projected extinctions attributed to human threats remained virtually unchanged when using an alternative formula for combining concurrent threats, ignoring discovery, assessment, or detection bias, controlling for per-species assessment frequency or unscored threats, or allowing all threats to act from 1750 onwards (Supplementary Fig. 6). Conversely, treating unscored threats as absent or coding threat severity as binary presence–absence substantially worsened predictive accuracy and lowered attributed extinction shares, as did excluding possibly extinct (CR(PE) and CR(PEW)) species (Supplementary Fig. 6; Supplementary Table 2). Forcing concurrent threats to act additively similarly worsened predictive fit and compressed the estimated potencies of secondary threats (Supplementary Fig. 6; Supplementary Table 2).

## Conclusion

Debate over the magnitude and trajectory of the modern ‘extinction crisis’ has long been clouded by uncertain extinction timing and biases in species discovery, assessment, and detection. By jointly accounting for these uncertainties and biases across 148,763 species, we demonstrate a 2.8-fold global acceleration in extinction rates since 1750, mirroring accelerating Earth System pressures^54^. This acceleration reflects an expansion of biodiversity loss from islands to continents and especially freshwater ecosystems, whereas estimated trajectories of extinction rates in marine ecosystems are less certain^39^. We further show that concurrent anthropogenic threats govern extinction risk through dominant-threat masking rather than additive or multiplicative compounding of threats. This finding implies that isolated single-threat interventions systematically underperform. Prioritized conservation interventions that simultaneously target concurrent threats can yield super-additive gains and substantially slow global extinctions. Achieving these gains requires tailoring joint interventions on habitat loss, invasive species, and direct exploitation to regional, ecosystem, and taxonomic priorities, complemented by new efforts to fill data gaps in marine and invertebrate species.

Our findings provide a quantitative benchmark for informing current and future progress towards global conservation targets, with direct implications for international biodiversity policy, such as the Kunming–Montreal Global Biodiversity Framework, the IPBES Second Global Assessment of Biodiversity and Ecosystem Services, and the UN Sustainable Development Goals. Because dominant-threat masking limits the effectiveness of isolated interventions where multiple pressures concur, meeting these commitments requires coordinated action across targets and sectors, including through National Biodiversity Strategies and Action Plans.

## Methods

### IUCN data compilation and taxonomic filtering

We obtained species assessment records, extinction statuses, taxonomy, habitat classifications, and threat data from the International Union for Conservation of Nature (IUCN) Red List of Threatened Species (version 2026-1)^29^. To ensure sufficient sample sizes for reliable rate estimation, we restricted the dataset to described species in major taxonomic groups with at least 600 evaluated species globally. We excluded species described before 1750 (the onset of modern taxonomy), Data Deficient (DD) species, fungi, and species lacking verifiable description years or geographic occurrence data.

The resulting curated dataset comprised *N* = 148,763 species across 13 taxonomic groups: Amphibians (*n* = 7,204), Arachnids (*n* = 943), Birds (*n* = 11,112), Corals (*n* = 804), Crustaceans (*n* = 2,148), Ferns and allies (*n* = 685), Fishes (*n* = 23,800), Flowering plants (*n* = 68,294), Gymnosperms (*n* = 1,025), Insects (*n* = 10,996), Mammals (*n* = 5,270), Molluscs (*n* = 7,621), and Reptiles (*n* = 8,861).

### Taxonomic standardization and year of description

Determining when each species entered the historical record requires its calendar year of formal scientific description. For animals, we extracted description years from IUCN taxonomic authority strings using regular expressions and screened them for formatting anomalies.

Because Red List authority strings for vascular plants (phylum Tracheophyta; 78,002 evaluated species, *n* = 70,004 curated) lack publication years, we matched all plant scientific names and authorities against Kew’s World Checklist of Vascular Plants (WCVP)^55^ using the *rWCVP* and *rWCVPdata* R packages^56^, linking accepted names and homotypic synonyms to retrieve original publication years. Across all evaluated vascular plants, 75,408 matched WCVP names exactly, and we resolved 570 spelling variants via automated fuzzy matching (Jaro–Winkler similarity ≥ 0.90 with identical authorities, or a single-character name difference) and manual review of ambiguous cases (*n* = 188 checked). We excluded the remaining 2,024 species (unmatched names, rejected fuzzy candidates, heterotypic synonyms, and unplaced names) alongside 24 matched species lacking a post-1750 publication year. Whenever a publication year postdated documented collection records or initial Red List evaluations, the earliest historical record defined the species’ entry year (*y*_entry,*i*_ = min(*y*_description,*i*_, *y*_sighting,*i*_, *y*_assessment,*i*_); Extended Data Table 1).

### Extinction definitions and observation regimes

Across the 275-year observation period (1750–2025; 14.4 million species-years), we identified 2,344 documented extinctions, comprising Extinct (EX; *n* = 843), Extinct in the Wild (EW; *n* = 79), Critically Endangered Possibly Extinct (CR(PE); *n* = 1,360), and Critically Endangered Possibly Extinct in the Wild (CR(PEW); *n* = 62) species^30,31,57,58^. To test whether conservative standards of proof for formal extinction listing affect our conclusions, we also fitted a sensitivity model restricting extinction events strictly to confirmed EX and EW species (*Confirmed EX/EW only*; Supplementary Figs. 4 and 6).

To bound each species’ extinction window without imposing arbitrary extinction dates, we compiled global assessment histories via the IUCN Red List API v4 (*iucnredlist* R package^59^) and version 2026-1 bulk tables. For extinct and possibly extinct species, we extracted ‘year-last-seen’ dates from assessment narratives using regular expressions and manually verified historical records to establish lower (*y*_min_last_seen,*i*_) and upper (*y*_max_last_seen,*i*_) bounds of the last confirmed sighting, alongside the earliest EX, EW, CR(PE), or CR(PEW) listing year (*y*_assess_ex,*i*_).

Because Red List dates are recorded as integer calendar years, we mapped them onto continuous time (years since 1750) by placing cohort entry at the start of the entry year (*t*_entry,*i*_ = *y*_entry,*i*_ − 1750) and exit or upper extinction bounds at the end of the exit year ((*y*_exit,*i*_ − 1750) + 1)^60,61^. Under this convention, species described and assessed or declared extinct in the same calendar year (*n* = 2,381) naturally span a 1-year exposure window [*t*_entry,*i*_, *t*_entry,*i*_ + 1). We assigned each species to one of three mutually exclusive observation regimes (Figure 1 a; Extended Data Table 1):

1. **Regime A (extant, right-censored; *n* = 146**,**419):** Species confirmed alive at their latest Red List assessment (*y*_last_assess,*i*_), observed from *t*_entry,*i*_ to *t*_lower,*i*_ = (*y*_last_assess,*i*_ − 1750) + 1 (for example, the African lion, *Panthera leo*, described in 1758 and confirmed alive in 2025, is right-censored across 1758–2026).
2. **Regime B (extinct without post-discovery sightings, interval-censored; *n* = 1**,**510):** Extinct or possibly extinct species lacking dated post-discovery sightings, whose extinction occurred within [*t*_lower,*i*_, (*y*_assess_ex,*i*_ − 1750) + 1], where *t*_lower,*i*_ = max(*y*_min_last_seen,*i*_ − 1750, *t*_entry,*i*_) when a lower sighting bound exists and *t*_entry,*i*_ otherwise (for example, the Stephens Island wren, *Traversia lyalli*, described in 1894, never re-observed, and listed as Extinct in 1988, is interval-censored across 1894–1989).
3. **Regime C (extinct with post-discovery sightings, interval-censored; *n* = 834):** Extinct or possibly extinct species re-observed after description, whose extinction occurred between *t*_lower,*i*_ and *t*_upper,*i*_ = min((*y*_max_last_seen,*i*_ − 1750) + 1 + *Δ*_*k*(*i*)_, (*y*_assess_ex,*i*_ − 1750) + 1). Here *Δ*_*k*(*i*)_ denotes geometric-mean post-sighting undetected persistence (in years) for taxonomic group *k*(*i*), which we propagated across posterior draws to account for estimation uncertainty. For example, the Hawaiian rail (*Zapornia sandwichensis*), a secretive flightless crake described in 1789, last confirmed in 1860, and listed as Extinct in 1988, has an upper censoring bound of 1882 [1876, 1890; 90% credible interval], adding geometric-mean undetected persistence for birds (*Δ*_Birds_ = 21.1 [14.7, 28.5] years) to the end of 1860.

To estimate *Δ*_*k*(*i*)_ empirically, we compiled observed sighting-to-listing lags *d*_*r*_ = *y*_assess_ex,*r*_ − *y*_max_last_seen,*r*_ (bounded to 0.5–50 years before the 2025 cutoff) across all *n* = 437 Regime C species last seen in or after 1975 (see *Detection-bias submodel* below; Extended Data Table 1). We restricted calibration to post-1975 sightings because formal global IUCN extinction listings began only in 1978; for earlier disappearances, long intervals between last sighting and initial listing (median 70 years, up to 213 years, versus a post-1975 median of 17 years) reflect the historical absence of global Red List assessments rather than undetected persistence.

Observed sighting-to-listing lags combine true undetected persistence with the survey and administrative time required to verify extinction. We therefore treated *t*_upper,*i*_ as an empirically calibrated upper bound on each extinction window rather than shifting estimated extinction dates forward by *Δ*_*k*(*i*)_ years. Across [*t*_lower,*i*_, *t*_upper,*i*_], our survival likelihood integrates over all plausible extinction dates starting at the last confirmed sighting (*t*_lower,*i*_, where the exponential survival density concentrates highest probability mass). This formulation relaxes the assumption of immediate death at last sighting without excluding it. We applied *Δ*_*k*(*i*)_ uniformly across Regime C to avoid subjective species-by-species adjustments where historical search effort is unknown. Importantly, this choice remains benign even for directly witnessed losses, such as hunted island colonies or captive individuals that died at *y*_max_last_seen,*i*_. Whenever [*t*_lower,*i*_, *t*_upper,*i*_] lies within a single constant-hazard period (as for most nineteenth- and early-twentieth-century extinctions), interval width leaves the log-hazard gradient virtually unchanged (*λ*_*i,p*_*Δ*_*k*(*i*)_ ≪ 1) and alters total exposure negligibly. Conversely, for disappearances near the 1900 and 1975 period boundaries or the 2025 cutoff, omitting *Δ*_*k*(*i*)_ back-dates cryptic species that persisted undetected into later periods, inflating earlier rates and masking recent acceleration^20,21^. To quantify how ignoring post-sighting persistence distorts historical rate trajectories, we fitted a sensitivity model setting undetected persistence strictly to zero (*Δ*_*k*_ = 0, equating last sightings with extinction dates; *−Detection bias*; Supplementary Figs. 4 and 6).

### Species attributes

#### Species occurrence and island endemism

We mapped IUCN Red List occurrence records onto the 609 Level-4 geographic units of the World Geographical Scheme for Recording Plant Distributions (WGSRPD; formerly TDWG)^55,62^ and ISO-3166-1 country codes, dropping redundant national records whenever finer subnational units were available. For Russia, Red List assessments frequently record three non-WGSRPD subnational macro-regions (European Russia, Central Asian Russia, and Eastern Asian Russia), either alone (notably in birds) or as parent entries alongside fine-scale Level-4 records. Where fine-scale Russian Level-4 records were present, we dropped these redundant macro-region parents so Sakhalin and Kuril island endemics did not inherit spurious continental presence. Where only coarse macro-regions were recorded, we mapped them onto intact continental WGSRPD Level-2 regions within Russia^56,62,63^. European Russia mapped to Eastern Europe plus the North Caucasus north of the Greater Caucasus watershed (14 Level-4 units), Central Asian Russia mapped to Siberia (8 units), and Eastern Asian Russia mapped to the continental Russian Far East (5 units). We excluded insular Sakhalin and the Kuril Islands from coarse Eastern Asian Russia records so continental species lacking Level-4 records did not inherit spurious island presence. Across all 609 WGSRPD units, we classified 188 as islands (covering the Pacific, Caribbean, and Subantarctic regions, major island archipelagos and nations such as Madagascar, New Zealand, Japan, and the Galápagos, and offshore islands) and the remainder as continental landmasses. We coded species confined solely to island units as island endemics. Marine ecosystem membership came directly from the independent IUCN habitat classification rather than terrestrial polygons. Because IUCN records coastal, reef, and shelf distributions by coastal jurisdictions and Exclusive Economic Zones (EEZs), 15,250 marine species (13,131 exclusively marine; 99.6% of eligible marine species) mapped cleanly onto adjacent continental or island units and biogeographic realms. For exclusively marine species, island endemism (*n* = 2,001) thus denotes restriction to oceanic-island coastal waters; only 60 high-seas species restricted solely to international waters (0.4%, mainly pelagic, abyssal, or hydrothermal-vent species) lacked spatial codes and were excluded.

#### Biogeographic realms and ecosystems

We intersected Level-4 units with the eight biogeographic realms (Nearctic, Palearctic, Neotropical, Afrotropical, Indomalayan, Australasian, Oceanian, and Antarctic)^64^ and extracted terrestrial, freshwater, and marine occupancy from IUCN habitat records. For each species, we represented realm and ecosystem distributions both as proportional occupancies summing to one 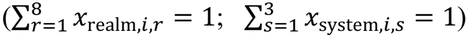 and as centred log-breadth covariates (log*n*_realm,*i*_, log*n*_system,*i*_) to capture demographic buffering in widespread species.

#### Anthropogenic threats

We grouped IUCN Level-1 threats^65^ into six anthropogenic threat classes: (i) habitat loss (codes 1–4 and 7: residential/commercial development, agriculture and aquaculture, energy and mining, transport corridors, and natural system modifications); (ii) direct exploitation (code 5: hunting, logging, fishing, and harvesting); (iii) disturbance (code 6: human intrusions and disturbance); (iv) invasive species (code 8: invasive and problematic species, genes, and pathogens); (v) pollution (code 9: urban, agricultural, and industrial effluents and emissions); and (vi) climate change (code 11: severe weather, temperature extremes, droughts, and habitat shifts). We excluded geological events (code 10) and miscellaneous threats (code 12). In raw Red List tables, overall impact scores are omitted for ‘Past Impact’ threats (typical of extinct species) or incomplete scope/severity entries, and some threats lack both fields. To score threat intensity consistently across extant and extinct species, we applied the additive IUCN Threat Impact rubric (Timing + Scope + Severity, 0–9 points), mapped totals onto four equally spaced severity levels *s*_*i,k*_ ∈ {0, 1/3, 2/3, 1} (no/negligible, low, medium, high), and retained the maximum severity per threat class. We computed missing overall scores from documented scope and severity, evaluating ‘Past Impact’ entries at active timing so historical threats to extinct species did not collapse to zero. We assigned listed threats lacking both scope and severity a baseline low severity (1/3). To test whether our results depend on this imputation or on ordinal severity grading, we fitted sensitivity models setting unscored threats to zero (*Strict threat scoring*) or coding threats as binary presence–absence indicators (*Binary threat presence*; Supplementary Figs. 4 and 6; Supplementary Table 2).

#### Assessment completeness and bias controls

To account for uneven evaluation coverage across taxonomic groups, we assigned each species a group-level completeness indicator (*x*_comp,*i*_ = 1 for comprehensively assessed groups; 0 for partially assessed groups) and centred it at full coverage (*x*_bias,*i*_ = *x*_comp,*i*_ − 1) so baseline extinction rates represent comprehensively assessed groups. We excluded per-species assessment frequency (log*n*_assessments,*i*_) from the primary model because repeat assessments are often triggered by observed declines or suspected extinctions, whereas stable or historically extinct species accumulate fewer evaluations; conditioning on this post-treatment variable would introduce collider and reverse-causation bias^66,67^. Instead, the primary model adjusts for taxonomic selection bias via exogenous group-level completeness (*x*_bias,*i*_), while sensitivity analyses adding assessment frequency (+*Effort bias*) or the fraction of unscored threats (+*Unknown-threat bias*) confirm that primary rate and threat estimates remain robust (Supplementary Figs. 4 and 6; Supplementary Table 2).

#### Bayesian survival modelling framework

Following a *Bayesian Workflow*^68^, we modelled species extinction risk using a hierarchical piecewise-exponential survival model across three historical periods (*p* = 1: 1750–1900; *p* = 2: 1900–1975; *p* = 3: 1975–2025). For model fitting, we scaled all times *t* and undetected-persistence durations *Δ*_*k*_ from years to centuries (*t*/100), placing period cutpoints at *c*^*^ = (0.00, 1.50, 2.25, 2.75) centuries since 1750 (extended to *t*_horizon_ = 3.50, year 2100, for projections). For species *i* ∈ {1, …, *N*} at time *t* in period *p*(*t*) ∈ {1, 2, 3}, we modelled instantaneous extinction hazard *λ*_*i*_(*t*) (per species-century) as:

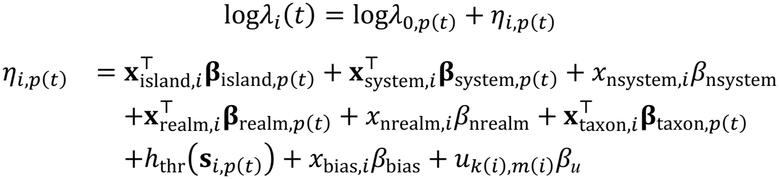

Here log*λ*_0,*p*_ is the period baseline log-hazard; **β**_island,*p*_, **β**_system,*p*_, **β**_realm,*p*_, and **β**_taxon,*p*_ capture time-varying effects of island endemism, ecosystem, realm, and taxonomic group; *β*_nsystem_ and *β*_nrealm_ are static breadth slopes; *h*_thr_(**s**_*i,p*_) is a centred multi-threat operator (defined below); *β*_bias_ adjusts for incomplete assessment coverage; and *β*_*u*_ scales the latent discovery-bias score *u*_*k*(*i*),*m*(*i*)_ for group *k*(*i*) described in period *m*(*i*). We grand-mean centred all covariates except *x*_bias,*i*_.

#### Survival likelihood

Because each species enters observation only after scientific description (left-truncation), survival to time *t* depends on cumulative hazard accumulated since entry, *S*_*i*_(*t* | *T* > *t*_entry,*i*_) = exp(−[*H*_*i*_(*t*) − *H*_*i*_(*t*_entry,*i*_)]), where 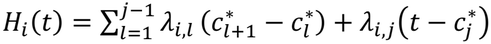 for *t* in period *j*. For right-censored extant species (*δ*_right,*i*_ = 1, Regime A) and interval-censored extinct or possibly extinct species (*δ*_int,*i*_ = 1, Regimes B and C, where *t*_upper,*i*_ includes *Δ*_*k*(*i*)_ in Regime C), each species contributes:

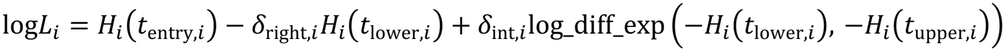

evaluated via the numerically stable kernel log_diff_exp(*a, b*) = *a* + log(1 − exp(*b* − *a*)) (*a* > *b*).

#### Discovery-bias submodel

Because earlier-described species tend to be widespread and less extinction-prone than recent discoveries^22^, we coupled the survival model to a latent-variable submodel^69^ across 39 description cohorts (*k, m*) (13 taxonomic groups × 3 description periods, *m* ∈ {1,2,3}). Each cohort received a latent vulnerability score *u*_*k,m*_ = *ū* + *u*_zero,*k,m*_ with sum-to-zero deviations (Σ_*k,m*_ *u*_zero,*k,m*_ = 0, QR-constrained) that jointly predicted multinomial counts across six ordered Red List categories (**V**_*k,m*_: 1 = LC, 2 = NT, 3 = VU, 4 = EN, 5 = CR, 6 = EX/EW) and geographic breadth across 1–8 realms (**W**_*k,m*_) via ordered-probit links (Figure 1 b; Extended Data Fig. 1):

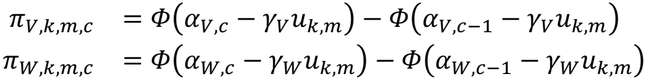

Baseline thresholds received standard normal priors *α*_*V*,1_, *α*_*W*,1_ ∼ *N*(0,1), whereas subsequent thresholds (*c* ≥ 2) used positive Half-Normal(0,1) increments (shifted by *ū* during sampling to improve MCMC mixing). We fixed *γ*_*V*_ = 1 for identifiability and estimated *γ*_*W*_ ∼ *N*(0,1) freely 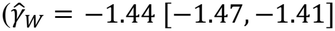, confirming that higher *u* tracks both higher threat status and narrower range; Supplementary Figs. 1–3; Supplementary Table 3).

#### Detection-bias submodel

Equating last sightings with true extinction times artificially back-dates recent losses because rare species persist undetected before formal listing^21^. Using sighting-to-listing lags *d*_*r*_ ∈ [0.5,50] years across *n* = 437 post-1975 Regime C species, we modelled logit-transformed lags *y*_persist,*r*_ = logit(*d*_*r*_/*Δ*_max_) (*Δ*_max_ = 52 years), right-truncated at the maximum observable lag before 2025, *u*_trunc,*r*_ = logit(*d*_max,*r*_/*Δ*_max_) (Figure 1 b; Extended Data Fig. 1):

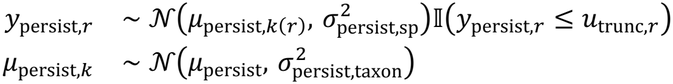

with priors *μ*_persist_ ∼ *N*(0, 1.5^2^) and *σ*_persist,sp_, *σ*_persist,taxon_ ∼ Exponential(1). To prevent unusually long listing delays from inflating group estimates, we computed group-specific geometric-mean undetected persistence *Δ*_*k*_ = exp(E[log(*Δ*_max_logit^−1^(*Y*)) | *k*]) via 15-node Gauss–Hermite quadrature (Extended Data Fig. 2; Supplementary Table 3). We passed *Δ*_*k*_ into Regime C upper bounds via a modular Bayesian cut^70^ (Extended Data Fig. 1) so posterior uncertainty propagated without distorting the empirical lag estimates.

#### Dynamic random walks, sum-to-zero constraints, and priors

To let extinction risk and group differences evolve smoothly across periods without overfitting sparse historical records, we modelled baseline log-hazard and categorical effects as Gaussian random walks. Baseline log-hazard started at log*λ*_0,1_ ∼ *N*(log*E*_*T*_, 1) (centred at *E*_*T*_ = 10^−3^ per century, or 10 E/MSY, and shifted by *β*_*u*_*ū* during sampling to improve mixing) and evolved as 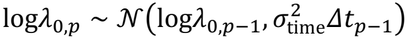 for *p* ∈ {2,3} (*Δt*_1_ = 1.50, *Δt*_2_ = 0.75 centuries). Within each period, we constrained categorical blocks *B* ∈ {island,system,realm,taxon} to sum to zero 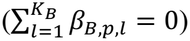 via unit-marginal-variance zero-sum Helmert/QR bases 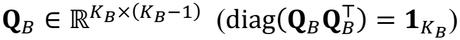, with 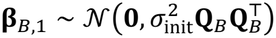 and 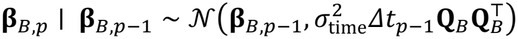, and parameterized them via reverse-Cholesky smoothing (*p* = 3 → 1) to stabilize MCMC sampling. To borrow strength across predictors with few levels (*K*_island_ = 2, *K*_system_ = 3) rather than fitting weakly identified pre-1900 block scales, we pooled initial dispersion into a single scale *σ*_init_ across all 22 orthogonal contrasts. We assigned penalized-complexity priors^71^ *σ*_init_, *σ*_time_ ∼ Exponential(3) to both scales and standard normal priors *β*_nsystem_, *β*_nrealm_, *β*_bias_, *β*_*u*_ ∼ *N*(0,1) to the static slopes.

#### Modelling anthropogenic threat impacts

To prevent immortal-time bias from applying modern threats before their historical onset^72^, we masked threat severities *s*_*i,k*_ ∈ {0, 1/3, 2/3, 1} (*k* ∈ {1, …, 6}) by an onset matrix **M** ∈ {0,1}^6×3^ (*s*_*i,k,p*_ = *s*_*i,k*_*M*_*k,p*_), activating habitat loss, direct exploitation, disturbance, and invasive species from 1750 (*p* ≥ 1), pollution from 1900 (*p* ≥ 2), and climate change from 1975 (*p* = 3)^44,45^. To verify that our findings do not depend on these historical onset dates, we also fitted an unmasked model allowing all six threat classes to act from 1750 onwards (**M** = **1**; *Unmasked threat onset*; Supplementary Figs. 4 and 6; Supplementary Table 2). Each threat class received a non-negative potency *γ*_*k*_ ∼ Half-Normal(0,1.5), where HR_*k*_ = exp(*γ*_*k*_) gives the standalone full-severity hazard ratio relative to unthreatened species (**s** = **0**; Figure 4 c).

To test how concurrent threats combine without prescribing an interaction form *a priori*, our primary model (*M*_CR(*ϕ*)_) aggregated active threats via a generalized competing-risks crowding operator^24,73^:

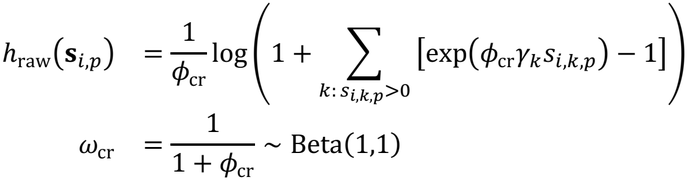

with *h*_raw_(**0**) = 0. The crowding index *ω*_cr_ ∈ (0,1) (*ϕ*_cr_ = (1 − *ω*_cr_)/*ω*_cr_ ∈ (0, ∞)) continuously spans three interaction regimes:

1. **Multiplicative hazards** (*ω*_cr_ → 1, *ϕ*_cr_ → 0): *h*_raw_(**s**) → Σ_*k*_ *γ*_*k*_*s*_*k*_; hazard ratios multiply across threats, reflecting synergistic amplification where one threat heightens vulnerability to others.
2. **Additive competing risks** (*ω*_cr_ = 0.5, *ϕ*_cr_ = 1; fitted separately as *M*_CR(1)_): excess hazards exp(*γ*_*k*_*s*_*k*_) − 1 add directly, reflecting independent mortality sources acting concurrently without amplifying or masking one another.
3. **Dominant-threat masking (competing-risks crowding)** (*ω*_cr_ → 0, *ϕ*_cr_ → ∞): *h*_raw_(**s**) → max_*k* : *sk* > 0_(*γ*_*k*_*s*_*k*_); multi-threat risk converges to the strongest active threat (Figure 4 d,e; Extended Data Fig. 6), reflecting an ecological bottleneck where weaker concurrent threats remain overshadowed until the dominant threat is alleviated.

To keep baseline log-hazards identifiable at mean modern threat exposure, within each posterior draw we centred 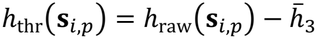 at the Period-3 species mean 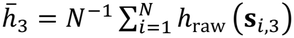 . To verify that evidence for dominant-threat masking does not depend on the specific mathematical form of *h*_raw_, we also fitted an *L*_*p*_-norm operator (*M*_*Lp*(*ρ*)_), 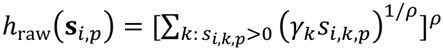 with *ρ* − 0.01 ∼ Half-Normal(0, 0.5), spanning multiplicative hazards (*ρ* = 1, additive on the log-hazard scale) to dominant-threat masking (*ρ* → 0; Supplementary Figs. 4 and 6; Supplementary Table 2).

### Group-averaged extinction rates

To compute bias-standardized extinction rates in extinctions per million species-years (E/MSY; Figure 2; Extended Data Figs. 4 and 5; Extended Data Table 2), we set assessment coverage to complete (*x*_bias_ = 0) and discovery vulnerability to baseline (*u* = 0), and averaged species hazards within each group *g* using normalized membership weights 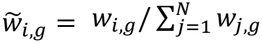 .

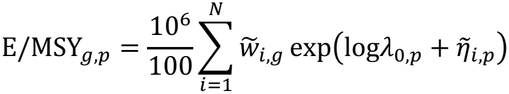

where 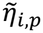 is the bias-standardized linear predictor and 10^6^/100 converts hazards per species-century into E/MSY.

### Variance decomposition and out-of-sample predictive validation

To quantify how the relative importance of extinction drivers shifted across periods, we partitioned the finite-population variance of the linear predictor Var(*η*_*p*_) within each posterior draw across seven predictor blocks: island endemism, ecosystem (composition and breadth), biogeographic realm (composition and breadth), taxonomic group, anthropogenic threats (*h*_thr_(**s**_*i,p*_)), assessment bias, and discovery bias (*u*_*k*(*i*),*m*(*i*)_*β*_*u*_)^74–76^. Writing 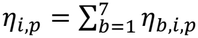 total variance decomposes into direct block variances and pairwise covariances:

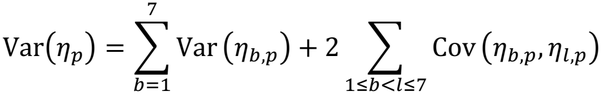

Because predictors correlate across species (for example, island endemics clustered within particular realms), we computed four complementary summaries (Supplementary Table 1): (i) direct variance shares 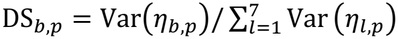, normalizing block variances to non-negative shares summing to one^74,76^; (ii) covariance-allocated marginal contributions MC_*b,p*_ = Cov(*η*_*b,p*_, *η*_*p*_) / Var(*η*_*p*_)^77,78^; (iii) unique variance ratios UC_*b,p*_ = Var(*η*_*b,p*_) / Var(*η*_*p*_) and net shared covariance 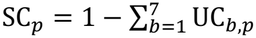 ; and (iv) pairwise block correlations *r*_*b,l,p*_ = Cov(*η*_*b,p*_, *η*_*l,p*_) / (*σ*_*b,p*_*σ*_*l,p*_) (Supplementary Fig. 5). We measured overall explanatory power on the log-hazard scale using the Kent & O’Quigley *R*^2^, which compares linear-predictor variance against the extreme-value residual variance (*π*^2^/6 ≈ 1.6449)^43,75^:

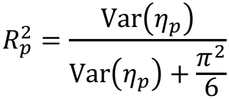

To isolate ecological variation from observational biases, we set the two bias blocks to zero 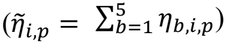, yielding ecological explanatory power 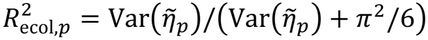 and direct ecological variance shares 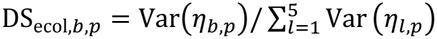 across the five ecological blocks (Figure 3 a; Supplementary Table 1).

### Out-of-sample predictive validation and model comparison

To evaluate out-of-sample predictive accuracy across all *N* = 148,763 species, we used Pareto-smoothed importance sampling leave-one-out cross-validation (PSIS-LOO; *loo* R package, accounting for MCMC autocorrelation via relative effective sample sizes)^79^. We organized model comparisons and robustness checks into a three-branch, 17-model validation tree (Supplementary Figs. 4 and 6; Supplementary Tables 1 and 2):

1. **Branch 1 (multi-threat parameterization):** To test how concurrent threats combine to shape extinction risk, we compared our primary crowding model (*M*_CR(*ϕ*)_, which estimates additivity, amplification, and dominant-threat masking continuously from the data) against two alternatives: a restricted model forcing threats to act additively (*M*_CR(1)_, testing whether non-additive interactions improve prediction) and an alternative continuous *L*_*p*_-norm formulation (*M*_*Lp*(*ρ*)_, testing robustness to the mathematical form of the interaction).
2. **Branch 2 (ecological block ablations):** To quantify how much each ecological factor uniquely improves predictions of individual species extinctions, we omitted each of the five ecological blocks in turn (*−Island endemism, −Ecosystem, −Realm, −Taxon*, and *−Threats*) and measured the resulting drop in out-of-sample predictive accuracy (*Δ*elpd_loo_) relative to *M*_CR(*ϕ*)_ (Figure 3 b; Supplementary Tables 1 and 2).
3. **Branch 3 (observational-bias, threat-coding, and outcome sensitivities):** To evaluate how each bias correction shapes estimated trajectories and whether our conclusions are robust to alternative data and coding choices, we fitted nine sensitivity models. Regarding observational biases, we omitted corrections for assessment bias (*−Assessment bias*), discovery bias (*−Discovery bias*), or post-sighting undetected persistence (*Δ*_*k*_ = 0; *−Detection bias*), or added controls for per-species assessment frequency (+*Effort bias*) or unscored threats (+*Unknown-threat bias*). Regarding threat and outcome definitions, we set unscored threats to zero (*Strict threat scoring*), coded threats as binary presence–absence (*Binary threat presence*), allowed all six threats to act from 1750 onwards (*Unmasked threat onset*), or restricted events strictly to confirmed EX and EW species (*Confirmed EX/EW only*). Because *−Detection bias* and *Confirmed EX/EW only* alter survival censoring intervals or event definitions, their log-likelihoods are not comparable on the same observation scale and are excluded from PSIS-LOO comparisons (Supplementary Figs. 4 and 6).

Across all 15 models sharing the primary outcome definition, zero species showed problematic Pareto-*k* diagnostics (*k* > 0.7; maximum *k* ≤ 0.63; Supplementary Table 2).

### Counterfactual simulations, Shapley attribution, and multi-threat strategies

To quantify historical anthropogenic impacts and evaluate future conservation strategies, we compared observed species survival trajectories against counterfactual threat-removal scenarios using parametric survival g-computation^80,81^ across all 2^6^ = 64 threat subsets *S* ⊆ *K* = {1, …, 6} (Figure 4; Extended Data Figs. 6–8; Supplementary Fig. 6; Supplementary Table 4).

### Parametric survival g-computation

For each posterior draw *m* and removed threat subset *S* (*S* = ∅ for observed exposures; *S* = *K* removing all threat classes), we set active severities to zero for 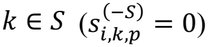 while holding all other species attributes and baseline hazards fixed, re-evaluating 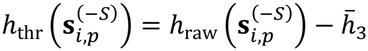 with the empirical centring constant 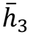 preserved. We integrated exact extinction probabilities by time *t* > *t*_entry,*i*_ and expected cumulative extinctions analytically across the piecewise-constant hazard surface:

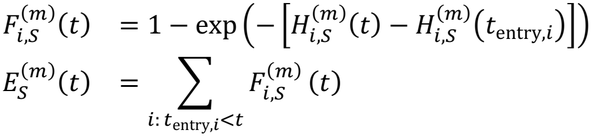

Integrating conditional expectations analytically eliminates Monte Carlo noise in scenario contrasts (*ΔE*_*S*_).

### Hindcast and forecast scenarios

Historical hindcasts (1750–2025) applied threat removal *S* continuously from 1750 to 2025, whereas future forecasts (2025–2100) held empirical hazards fixed up to 2025 and applied mitigation *S* thereafter, keeping baseline parameters and remaining active threats at 1975–2025 levels:

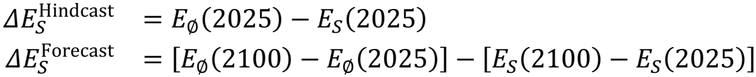

We expressed percentage reductions relative to *E*_∅_(2025) and *E*_∅_(2100) − *E*_∅_(2025), respectively (Figure 4 a,f).

### Shapley attribution and estimation of super-additive conservation gains

Because dominant-threat masking (*ω*_cr_ ≪ 1) makes concurrent threats strongly non-additive, isolated single-threat removals (*ΔE*_{*j*}_) underestimate a threat class’s contribution whenever other threats sustain risk, whereas last-remaining removals (*ΔE*_*K*_ − *ΔE*_*K*∖{*j*}_) measure its impact only after all competing threats are lifted (Extended Data Fig. 6). To partition total threat-driven extinctions (*ΔE*_*K*_) additively and fairly across all six threat classes, we computed exact Shapley values^82,83^ by averaging each threat’s marginal effect over all possible removal orderings across the 64 subsets (Figure 4 b; Extended Data Fig. 6):

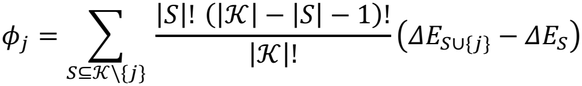

which uniquely satisfy efficiency 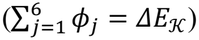, symmetry, and marginality.

For any multi-threat combination *S* (|*S*| ≥ 2), preventable extinctions decompose exactly across species exposure regimes into three components (Figure 4 e,f; Extended Data Fig. 6; Supplementary Table 4):

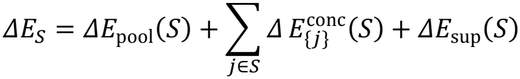

Here *ΔE*_pool_(*S*) captures extinctions prevented among species facing only a single threat in *S* (where interaction gains are structurally zero); 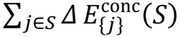 sums isolated single-threat reductions among species facing two or more concurrent threats in *S* (together equalling the isolated single-threat sum ∑_*j*∈*S*_ *ΔE*_{*j*}_); and *ΔE*_sup_(*S*) = *ΔE*_*S*_ − ∑_*j*∈*S*_ *ΔE*_{*j*}_ isolates the super-additive conservation gains unlocked by lifting concurrent threat bottlenecks simultaneously. We computed group-specific strategies across island endemism, ecosystems, realms, and taxonomic groups (Extended Data Figs. 7 and 8) by weighting species-level risk reductions by proportional group memberships **G**, identifying at each strategy size *k* = 1, …, 6 the optimal *k*-threat combination maximizing posterior median 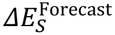 .

### Model implementation, MCMC sampling, and model checking

We implemented all models and post-processing pipelines in the unit-tested R research compendium extinctions (v.0.4.0; R v.4.6.0) using NIMBLE (v.1.4.2)^84^ and *nimbleHMC* (v.0.2.5)^85^ with CppAD automatic differentiation and Laplace maximum *a posteriori* initialization. To make full-data inference tractable across 148,763 species without approximation, we aggregated identical covariate profiles and exposure intervals into lossless sufficient-statistics blocks, accelerating exact log-likelihood and gradient evaluations.

We initialized each model using C++ Laplace maximum *a posteriori* optimization with shrunk inverse-Hessian preconditioning and sampled it with 8 parallel chains (1,000 warmup and 1,250 post-warmup iterations per chain, thinned by 5; target acceptance *δ* = 0.95), yielding 2,000 posterior draws for each of the 17 models. Sampling combined the No-U-Turn Sampler (NUTS)^86^ for survival and discovery-bias parameters with conjugate Gibbs updates for *ū*, an interweaving slice cut sampler^87^ for detection-bias parameters, and 1D slice sweeps for threat potencies **γ**. We verified convergence and mixing in *posterior* (v.1.7.0)^88^: across all 318 monitored parameters (163 primary parameters; Supplementary Table 3) in *M*_CR(*ϕ*)_, split-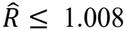 (median 1.001), minimum ESS_bulk_ = 1,317 (median 2,033), and minimum ESS_tail_ = 1,384 (median 1,912). Across all 17 fitted models, maximum split-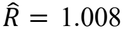, ESS > 1,260, zero iterations reached maximum treedepth, and ten divergent transitions occurred (0.006% of 170,000 post-warmup transitions: one in *M*_CR(1)_ and nine in *−Detection bias* (*Δ*_*k*_ = 0), with zero in *M*_CR(*ϕ*)_ and the remaining 15 models). Posterior geometry and between-chain concordance checks confirmed healthy mixing without funnel collapse or parameter bias across every model (minimum E-BFMI = 0.741).

For prior and posterior predictive checks (Extended Data Fig. 3), we simulated 2,000 replicate datasets by exact piecewise inverse-transform sampling (drawing *u*_sim,*i*_ ∼ Uniform(0,1) and solving *H*_*i*_(*t*) = *H*_*i*_(*t*_entry,*i*_) − log*u*_sim,*i*_), recovering cumulative documented extinctions by 2025 globally (2,344 observed versus 2,295 [2,186, 2,403] simulated) and across 12 of 13 taxonomic groups (746 of 784 five-year intervals within 90% predictive intervals), with recent documented losses exceeding predictions only in molluscs (432 versus 383 [344, 422]). Unless stated otherwise, we report estimates as posterior medians with 50% and 90% equal-tailed credible intervals, and *P* denotes the posterior probability of a positive (or accelerating) effect.

### Software ecosystem

Data retrieval, processing, taxonomic harmonization, and spatial operations used *iucnredlist*^59^, *httr2, xml2, rWCVP* and *rWCVPdata*^55,56^, *sf*^89^, and the *tidyverse* (*dplyr, tidyr, tibble, readr, rlang, vctrs*)^90^, with interactive curation apps built in *shiny* and *bslib*. Cross-validation used *loo* (v.2.10.1)^79^; figures and tables used *ggplot2*^91^, *patchwork, scales, MetBrewer*, and *gt*; automated testing used *testthat* and *withr*; and dynamic manuscript rendering used *knitr, rmarkdown*, and *Quarto*.

### Use of artificial intelligence

We conceived the study, compiled and curated the empirical datasets, formulated and implemented the statistical models, executed all analyses, and wrote the manuscript. During software engineering and manuscript revision, we used Antigravity, an agentic AI coding assistant powered by Gemini 4 Carbon (Google DeepMind), to help refactor and document the *extinctions* R package and optimize *NIMBLE*/C++ likelihood and post-processing code. We also used the assistant to expand automated *testthat* unit tests and Quarto reporting scripts, check mathematical and code consistency, and edit author-drafted text for conciseness and clarity. We did not use generative AI tools to create or modify images; instead, we generated all figures deterministically via R scripts from the empirical data and MCMC posterior draws. We verified all code, numerical outputs, and citations against primary sources and take full responsibility for the work.

## Data availability

We obtained species assessment records, extinction classifications, geographic occurrences, habitat classifications, and threat records from the IUCN Red List of Threatened Species (version 2026-1)^29^, which are publicly available via the IUCN Red List portal (https://www.iucnredlist.org) and API v4. We retrieved vascular plant taxonomy and protologue publication years from the World Checklist of Vascular Plants (WCVP)^55,56^ via the *rWCVP* and *rWCVPdata* R packages (https://doi.org/10.34885/nswv-8994). Summary data supporting all main, Extended Data, and Supplementary displays appear in the Extended Data and Supplementary Information. The IUCN Red List Terms of Use prohibit bulk redistribution of raw assessment tables. We therefore archived all curated lookup dictionaries (verified ‘year-last-seen’ intervals and WCVP taxonomic cross-validation tables), compilation scripts, species-anonymous fitted MCMC posterior draws across the 17-model validation tree, PSIS-LOO diagnostics, counterfactual g-computation and Shapley attribution outputs, and figure and table summary data on Zenodo (https://doi.org/10.5281/zenodo.24761577; files restricted during peer review and to be made publicly accessible under this DOI upon publication).

### Code availability

We implemented all statistical models, MCMC samplers, diagnostics, counterfactual simulations, and figure and table pipelines in our unit-tested R research compendium *extinctions* (v.0.4.0; R v.4.6.0, *NIMBLE* v.1.4.2, *nimbleHMC* v.0.2.5). Complete source code, automated tests, and numbered pipeline scripts reproducing every analysis, figure, and table are archived on Zenodo (https://doi.org/10.5281/zenodo.24761577; files restricted during peer review and to be made publicly accessible under this DOI upon publication).

## Acknowledgements

We thank Frank Schurr and Alexander Zizka for insightful discussions.

## Author contributions

J.A. conceived the study with contributions from E.L.N., T.M., and M.S. J.A. compiled the data, developed the statistical model, and built the accompanying R research compendium. J.A. wrote the first draft of the manuscript with input from E.L.N., A.N., T.M., and M.S., and all authors contributed to subsequent revisions.

## Extended Data

**Extended Data Figure 1.**
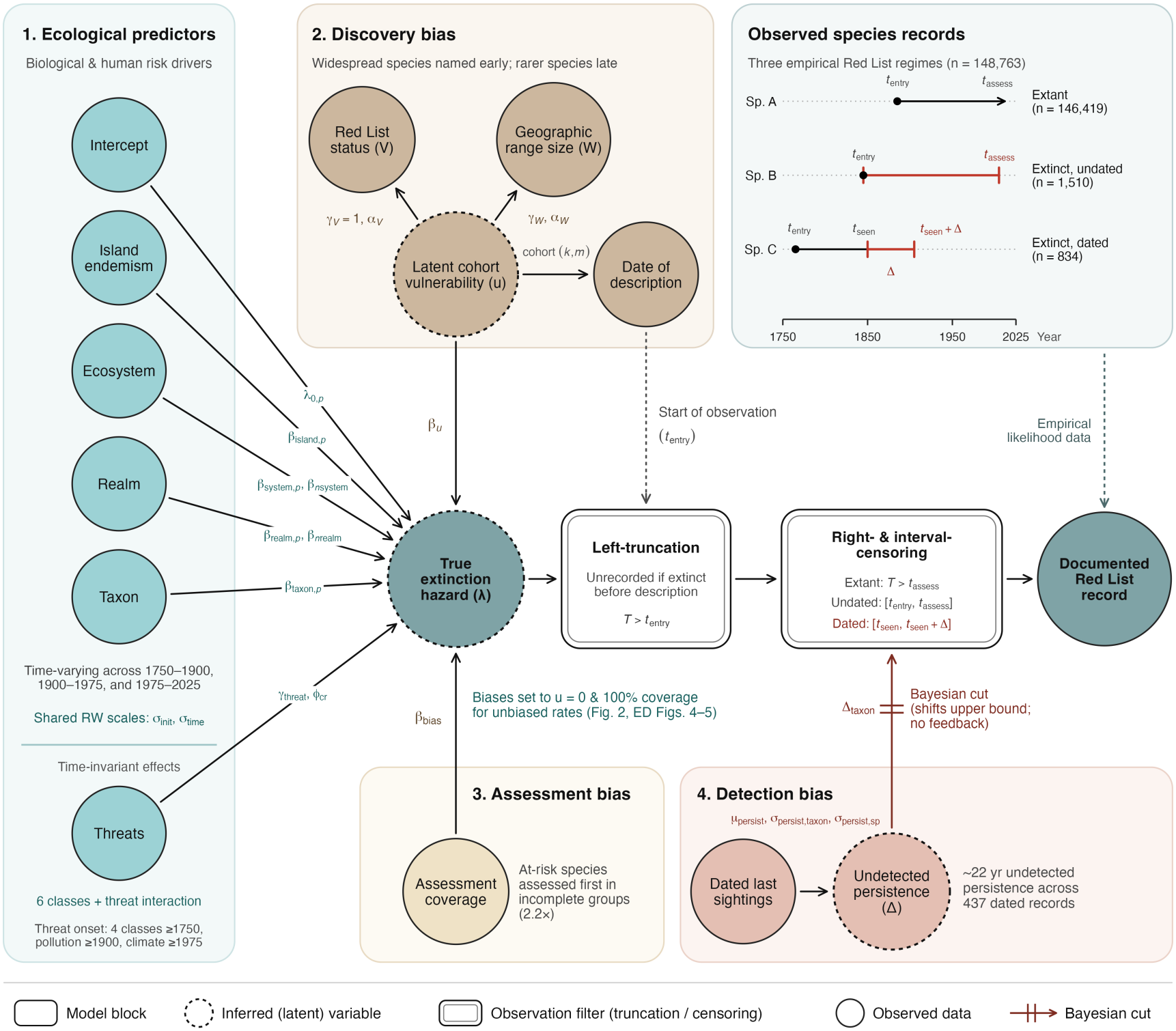
Parameter-annotated graphical model of the data-generating and observation processes. Directed acyclic graph linking four numbered model blocks (**1**–**4**) and two observation filters to the documented IUCN Red List survival record (*N* = 148,763 species; 1750–2025; representative timelines Sp. A–C at upper right). Shaded boxes denote model blocks; dashed circles denote inferred latent variables; solid circles denote observed data; double-bordered boxes denote observation filters (left-truncation at scientific description *T* > *t*_entry_ and right- and interval-censoring across Regimes A–C). Model block **1** (*Ecological predictors*) combines time-varying effects of island endemism, ecosystem composition and breadth, biogeographic realm composition and breadth, and taxonomic group with time-invariant anthropogenic threat effects aggregated through the competing-risks crowding operator (*γ*_threat_, *ϕ*_cr_, where *ω*_cr_ = (1 + *ϕ*_cr_)^−1^) to govern the true extinction hazard (*λ*). Model block **2** (*Discovery bias*) models cohort-level latent vulnerability (*u*, for cohort (*k, m*)) jointly from contemporary Red List status (*V*) and geographic range size (*W*), whereas Model block **3** (*Assessment bias*) controls for taxonomic assessment coverage (*β*_bias_). Model block **4** (*Detection bias*) estimates taxon-specific post-sighting undetected persistence (*Δ*_taxon_, denoted *Δ* in intervals) from right-truncated contemporary sighting-to-listing lags (*n* = 437) and shifts Regime C upper censoring bounds via a modular Bayesian cut (| |). Standardized marginal extinction rates (Figure 2; Extended Data Figs. 4 and 5; Extended Data Table 2) condition on baseline discovery vulnerability (*u* = 0) and full assessment coverage (*x*_bias_ = 0).

**Extended Data Figure 2.**
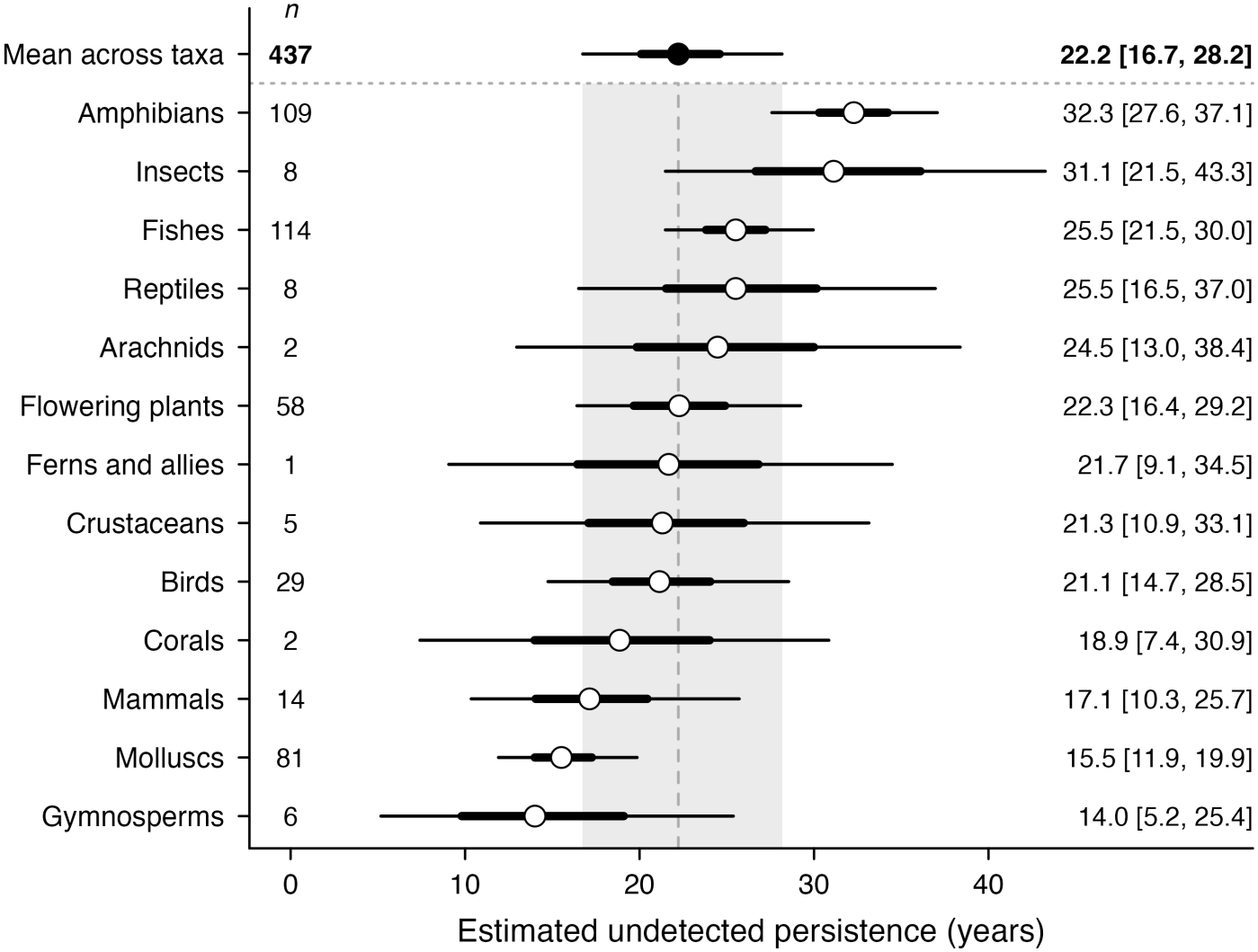
Estimated post-sighting undetected persistence across taxonomic groups. Posterior medians (circles), 50% (thick bars) and 90% (thin bars) credible intervals, and right-margin numerical summaries (median [90% credible interval], in years) for group-specific geometric-mean undetected persistence (*Δ*_*k*_) across all 13 taxonomic groups alongside the hierarchical cross-group mean (Mean across taxa, 22.2 [16.7, 28.2] years; vertical dashed line and grey 90% band), estimated from right-truncated sighting-to-listing lags across *n* = 437 post-1975 Regime C species (*Methods*; sample sizes *n* per group shown at left).

**Extended Data Figure 3.**
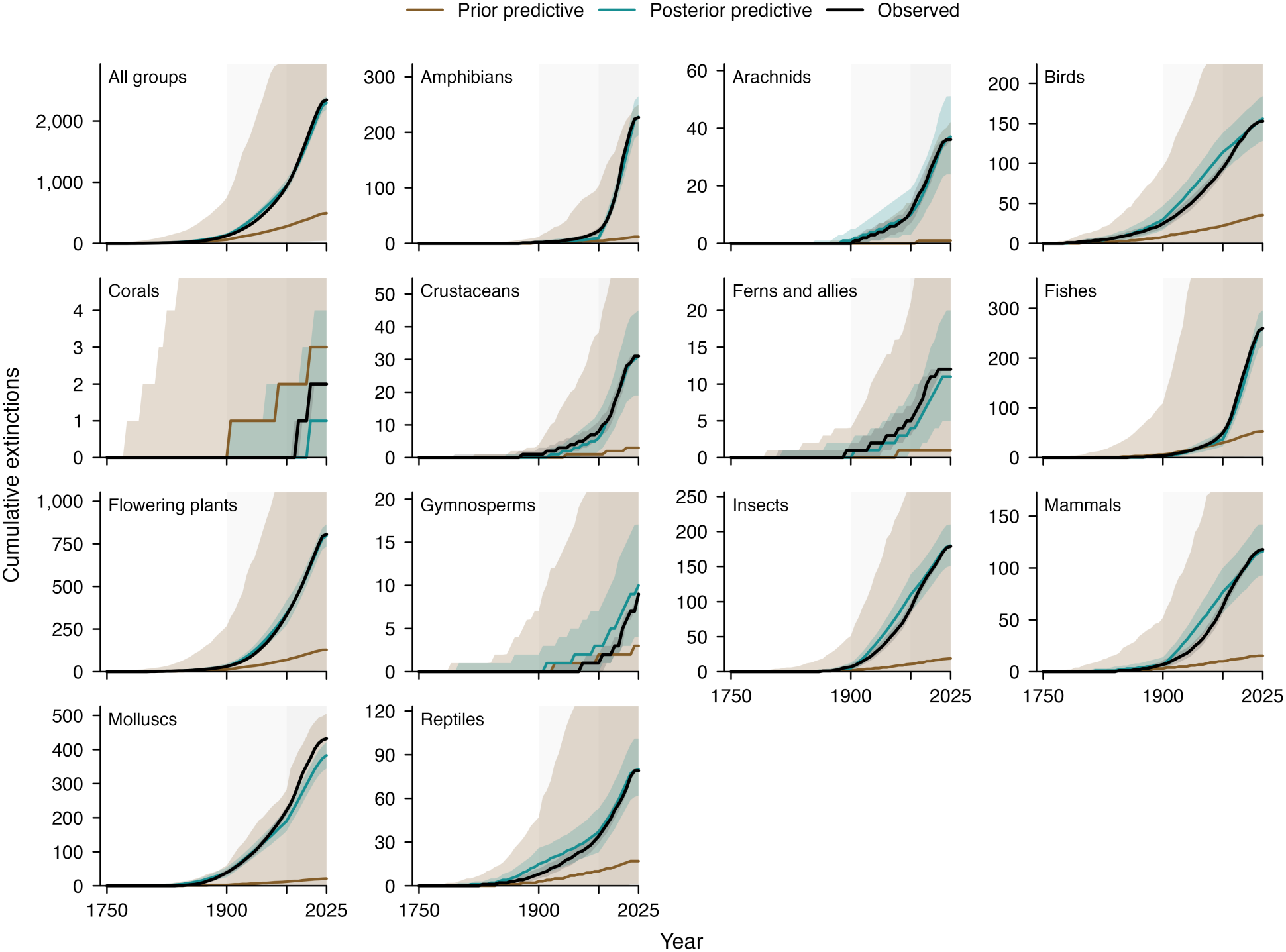
Generative prior and posterior predictive calibration of cumulative extinction trajectories. Comparison of empirical documented extinctions (Observed, black line and grey 90% sighting-bound envelope) against generative prior predictive simulations (Prior predictive, 500 draws) and posterior predictive simulations (Posterior predictive, 2,000 draws from *M*_*CR*(*ϕ*)_) from 1750 to 2025 across all evaluated species combined (All groups, *n* = 2,344 documented versus 2,295 [2,186, 2,403] posterior predictive extinctions) and each of the 13 taxonomic groups. Solid lines denote medians; shaded ribbons denote 90% intervals.

**Extended Data Figure 4.**
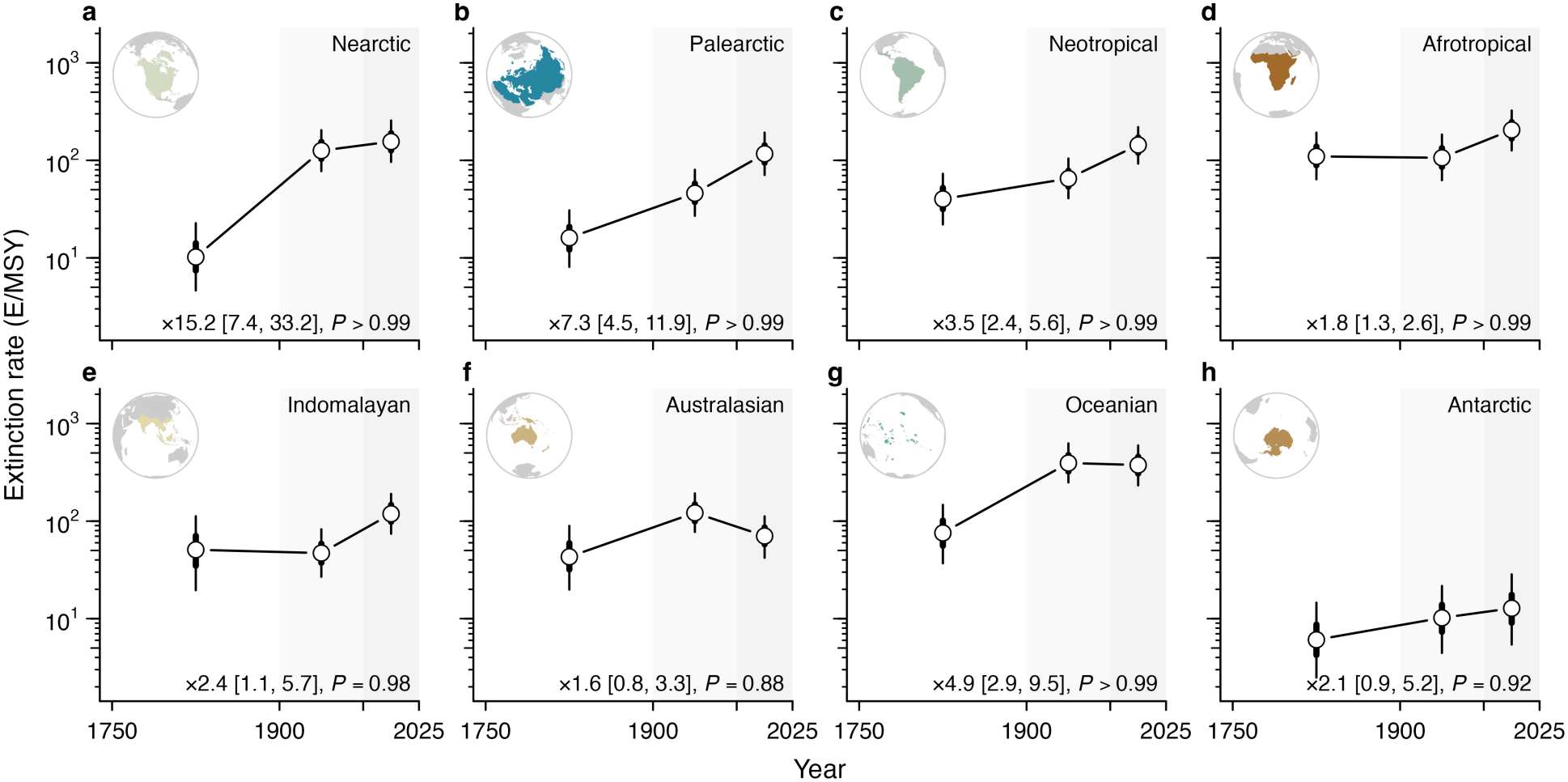
Species extinction rates across biogeographic realms. Group-averaged marginal extinction rates (E/MSY, log_10_ scale) across three historical periods (1750–1900, 1900–1975, and 1975–2025) for the eight terrestrial and coastal biogeographic realms (**a**, Nearctic; **b**, Palearctic; **c**, Neotropical; **d**, Afrotropical; **e**, Indomalayan; **f**, Australasian; **g**, Oceanian; **h**, Antarctic), with orthographic globe insets highlighting each realm. Circles denote posterior medians; thick and thin vertical bars denote 50% and 90% credible intervals, respectively. In-panel annotations report fold-acceleration (×median [90% credible interval]) comparing recent (1975–2025) with pre-1900 (1750–1900) rates and the posterior probability of acceleration (*P*).

**Extended Data Figure 5.**
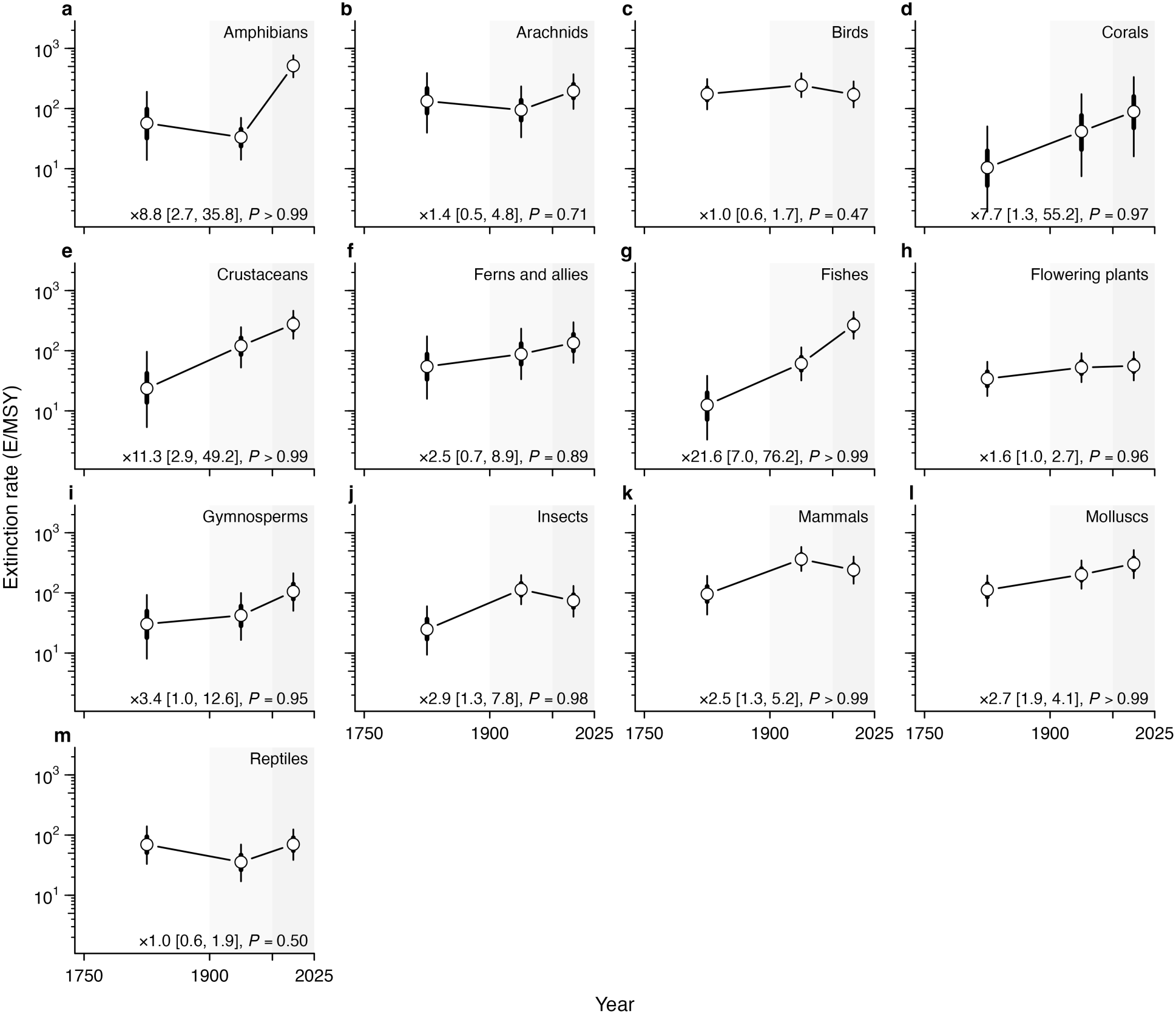
Species extinction rates across taxonomic groups. Group-averaged marginal extinction rates (E/MSY, log_10_ scale) across three historical periods (1750–1900, 1900–1975, and 1975–2025) for the 13 evaluated taxonomic groups (**a**, Amphibians; **b**, Arachnids; **c**, Birds; **d**, Corals; **e**, Crustaceans; **f**, Ferns and allies; **g**, Fishes; **h**, Flowering plants; **i**, Gymnosperms; **j**, Insects; **k**, Mammals; **l**, Molluscs; **m**, Reptiles). Circles denote posterior medians; thick and thin vertical bars denote 50% and 90% credible intervals, respectively. In-panel annotations report fold-acceleration (×median [90% credible interval]) comparing recent (1975–2025) with pre-1900 (1750–1900) rates and the posterior probability of acceleration (*P*).

**Extended Data Figure 6.**
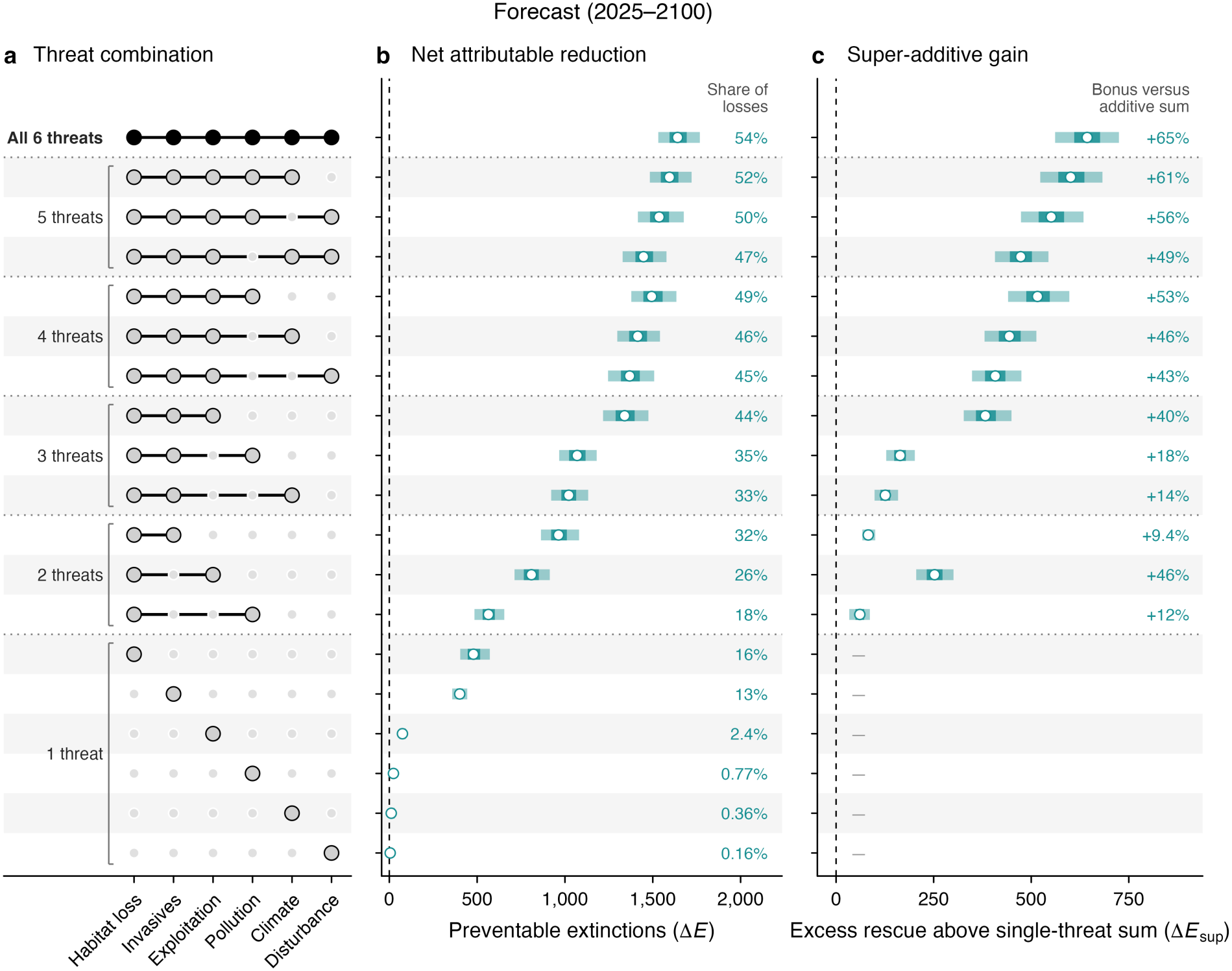
Multi-threat forecast mitigation strategies and estimates of super-additive conservation gains (2025–2100). **a**, UpSet threat-combination matrix displaying all six isolated single-threat interventions (1 threat), the three highest-impact multi-threat combinations within each intermediate tier (2–5 threats), and simultaneous abatement of all six anthropogenic threats (All 6 threats). **b**, Net attributable reduction in projected extinctions (*ΔE*, posterior medians with 50% and 90% credible intervals; right-hand percentages report share of all 3,057 projected status-quo extinctions). **c**, Super-additive conservation gains (*ΔE*_sup_ = *ΔE*_*S*_ − ∑_*j*∈*S*_ *ΔE*_{*j*}_; right-hand percentages report the percentage bonus above the respective additive sum of isolated single-threat interventions; full 57-combination Hindcast and Forecast decomposition in Supplementary Table 4).

**Extended Data Figure 7.**
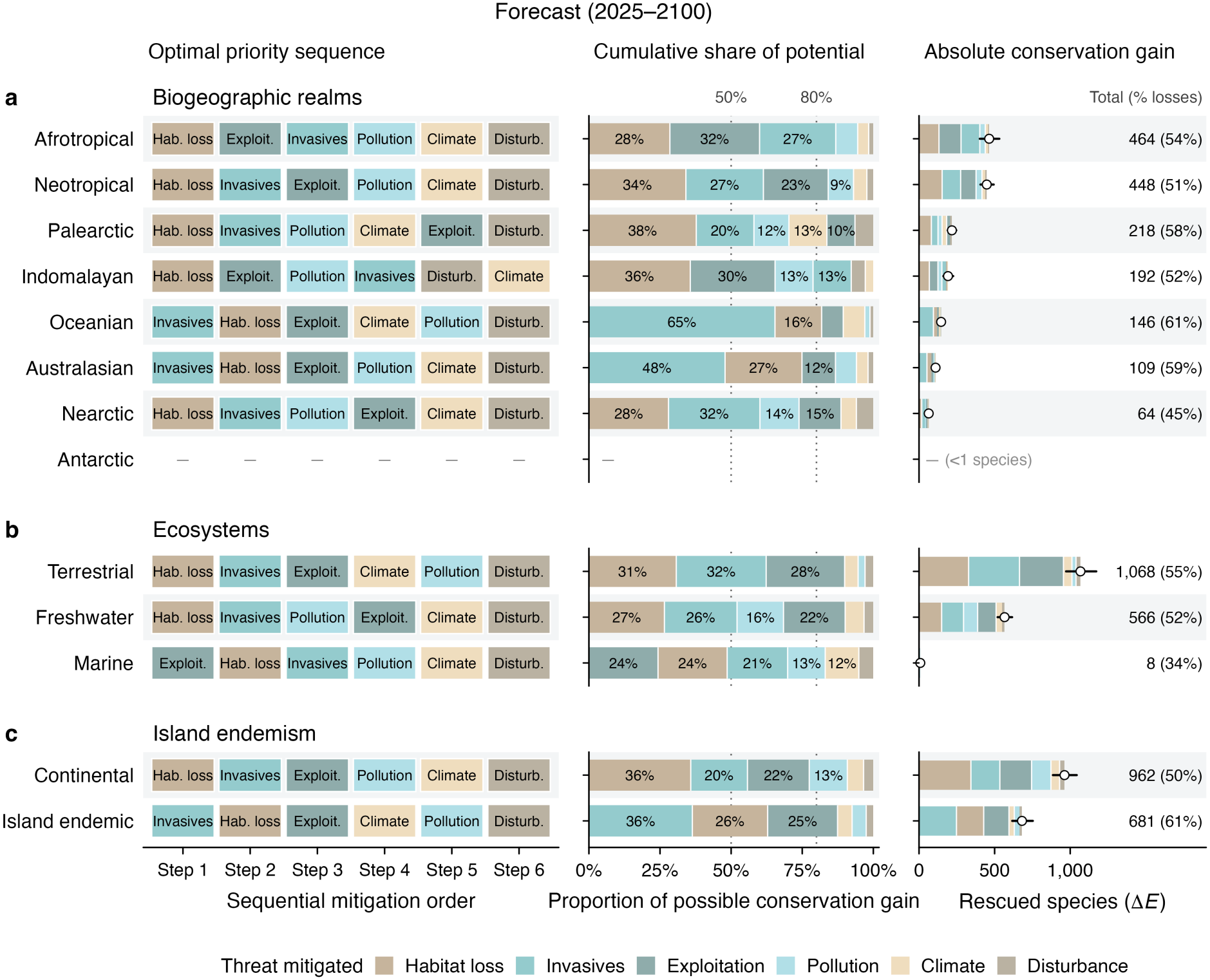
Optimal sequential multi-threat mitigation strategies across biogeographic realms, ecosystems, and island endemism (2025–2100). Stratified priority strategies across (**a**) eight biogeographic realms, (**b**) three ecosystem types, and (**c**) continental versus island-endemic species, ordered within each block by total preventable extinctions. Left column (Optimal priority sequence): threat added at each sequential optimization step (Step 1 to Step 6) maximizing cumulative rescued species. Middle column (Cumulative share of potential): incremental and cumulative percentage of each stratum’s total six-threat mitigation potential captured at Steps 1–6 (dotted vertical lines mark 50% and 80%). Right column (Absolute conservation gain): stacked rescued species (*ΔE*) per step, total six-threat posterior median and 90% credible interval, and right-margin summary Total (% of projected stratum losses) (— denotes strata with < 1 projected rescuable species).

**Extended Data Figure 8.**
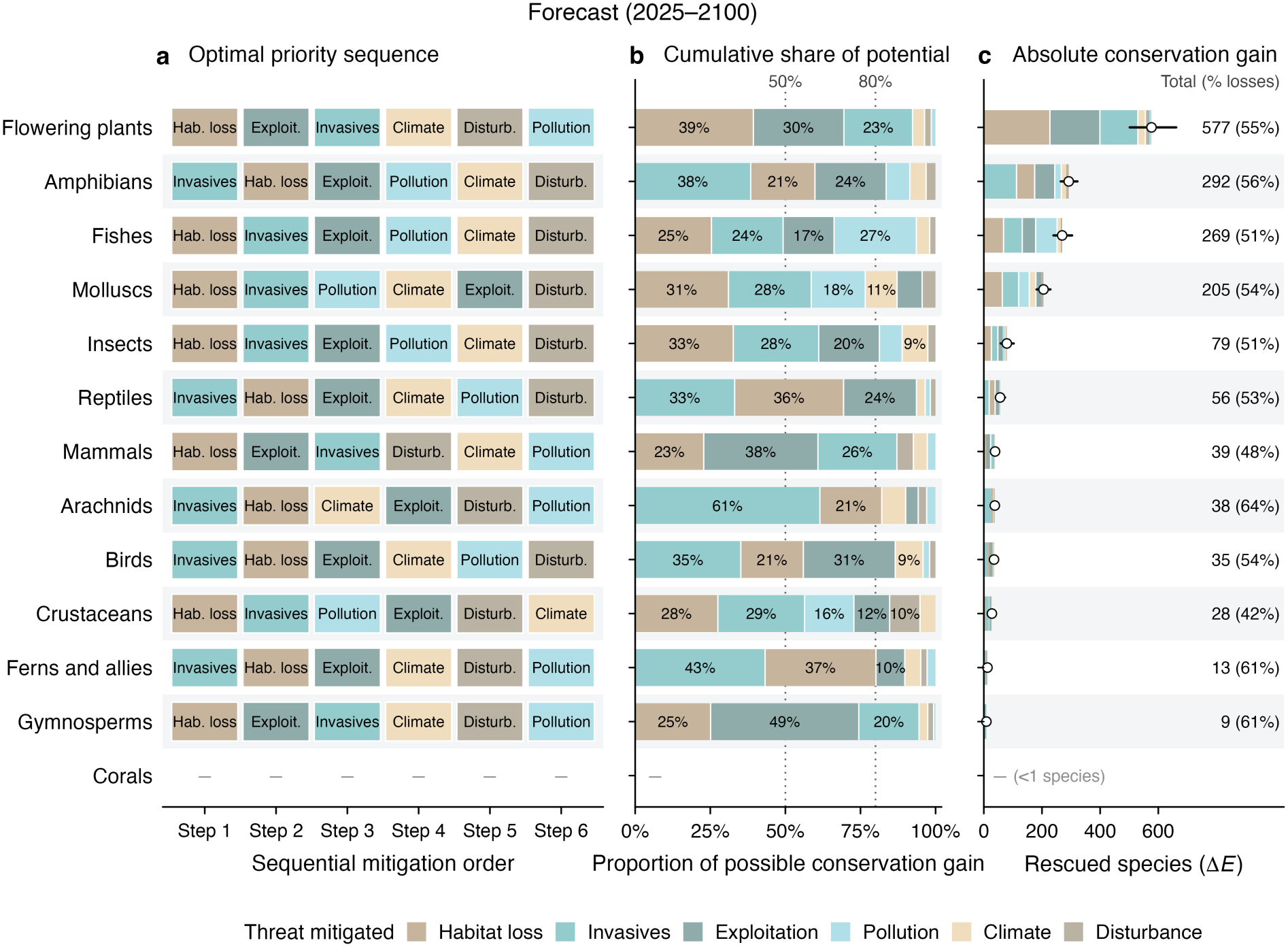
Optimal sequential multi-threat mitigation strategies across taxonomic groups (2025–2100). Priority mitigation strategies across the 13 evaluated taxonomic groups, ordered from top to bottom by total preventable extinctions (*ΔE*). **a**, Threat added at each sequential optimization step (Step 1 to Step 6). **b**, Incremental and cumulative percentage of each group’s six-threat mitigation potential unlocked at Steps 1–6 (dotted vertical lines mark 50% and 80%). **c**, Stacked rescued species (*ΔE*) per step, total six-threat posterior median and 90% credible interval, and right-margin summary Total (% of projected group losses) (— denotes strata with < 1 projected rescuable species).

**Extended Data Table 1.** Empirical observation histories, sighting chronology, and survival censoring bounds. Mutually exclusive partition of all *N* = 148,763 curated species across 13 taxonomic groups into right-censored extant histories (Regime A, codes A1–A4, *n* = 146,419), interval-censored extinct/possibly extinct histories without post-discovery sightings (Regime B, codes B1–B7, *n* = 1,510), and interval-censored extinct/possibly extinct histories with dated post-discovery sightings (Regime C, codes C1–C3, *n* = 834, including the *n* = 437 contemporary post-1975 disappearances calibrating the undetected-persistence submodel).

| **Code** | **Empirical observation pattern** | ***t*<sub>entry</sub>** | **Survival censoring window** | **Extant** | **EX / EW** | **CR(PE)** | **Total** | **Share** | **Persistence fit (*n*)** |
|---|---|---|---|---|---|---|---|---|---|
| **Regime A: Extant — right-censored at last assessment (Sp. A)** |  |  |  |  |  |  |  |  |  |
| A1 | Standard post-description follow-up (y_desc < y_last_assess) | y_desc | [y_desc, y_last_assess + 1) | 143,169 | — | — | 143,169 | 97.8% | — |
| A2 | Assessed in description year (y_desc = y_last_assess; 1-yr window) | y_desc | [y_desc, y_desc + 1) | 950 | — | — | 950 | 0.6% | — |
| A3 | Pre-combination assessment with repeat evaluation (y_first_assess < y_desc, y_last_assess > y_first_assess) | y_first_assess | [y_first_assess, y_last_assess + 1) | 873 | — | — | 873 | 0.6% | — |
| A4 | Single pre-combination assessment (y_first_assess = y_last_assess < y_desc; 1-yr window) | y_first_assess | [y_first_assess, y_first_assess + 1) | 1,427 | — | — | 1,427 | 1.0% | — |
| A_SUB | Subtotal — Regime A (Extant) | — | Right-censored | 146,419 | — | — | 146,419 | 100.0% | — |
| **Regime B: Extinct / possibly extinct — no post-discovery sighting (Sp. B)** |  |  |  |  |  |  |  |  |  |
| B1 | Pre-publication holotype singleton (y_seen < y_desc; field collection prior to formal description) | y_seen | [y_seen, y_assess_ex + 1] | — | 197 | 752 | 949 | 40.5% | — |
| B2 | No sighting year recorded (year_last_seen missing / unrecorded) | y_0 | [y_0, y_assess_ex + 1] | — | 209 | 46 | 255 | 10.9% | — |
| B3 | Same-year holotype singleton (y_seen = y_0; never re-observed after description year) | y_0 | [y_0, y_assess_ex + 1] | — | 56 | 83 | 139 | 5.9% | — |
| B4 | Sighting range starting in or straddling description year (y_min <= y_0 <= y_max) | y_0 | [y_0, y_assess_ex + 1] | — | 34 | 39 | 73 | 3.1% | — |
| B5 | Pre-publication sighting range (y_min < y_max < y_0) | y_min | [y_min, y_assess_ex + 1] | — | 34 | 30 | 64 | 2.7% | — |
| B6 | Pre- or at-description upper bound only ('before YYYY', y_max <= y_0) | y_0 | [y_0, y_assess_ex + 1] | — | 9 | 17 | 26 | 1.1% | — |
| B7 | Open-ended lower bound only ('since/after YYYY', y_max missing) | y_0 | [max(y_min, y_0), y_assess_ex + 1] | — | 4 | 0 | 4 | 0.2% | — |
| B_SUB | Subtotal — Regime B (No post-discovery sighting) | — | Interval-censored | — | 543 | 967 | 1,510 | 64.4% | — |
| **Regime C: Extinct / possibly extinct — post-discovery sighting (Sp. C)** |  |  |  |  |  |  |  |  |  |
| C1 | Single sighting year after discovery (t_entry < y_seen) | y_0 | [y_seen, min(y_seen + 1 + Δ_g, y_assess_ex + 1)] | — | 294 | 407 | 701 | 29.9% | 374 |
| C2 | Bounded sighting range after discovery (t_entry < y_min < y_max) | y_0 | [y_min, min(y_max + 1 + Δ_g, y_assess_ex + 1)] | — | 82 | 39 | 121 | 5.2% | 58 |
| C3 | Post-discovery upper bound only ('before YYYY', y_max > t_entry) | y_0 | [y_0, min(y_max + 1 + Δ_g, y_assess_ex + 1)] | — | 3 | 9 | 12 | 0.5% | 5 |
| C_SUB | Subtotal — Regime C (Post-discovery sighting) | — | Interval-censored | — | 379 | 455 | 834 | 35.6% | 437 |
| **All evaluated species (IUCN Red List curated dataset)** |  |  |  |  |  |  |  |  |  |
| TOTAL | Grand total across 13 taxonomic groups | — | All regimes combined | 146,419 | 922 | 1,422 | 148,763 | 100.0% | 437 |

*Notes:* Let *y*<sub>0</sub> = min(*y*<sub>desc</sub>, *y*<sub>first\_assess</sub>, *y*<sub>last\_assess</sub>) and *y*<sub>assess\_ex</sub> denote the earliest Red List assessment in which a taxon was categorized as EX, EW, CR(PE), or CR(PEW) on or after its lower sighting bound. Calendar years map to continuous centuries since 1750 with start-of-year entry (*y* − 1750) and end-of-year exit ((*y* − 1750) + 1). *Share* reports percentage within extant species (*n* = 146,419) for Regime A and percentage of all documented extinct/possibly extinct species (*n* = 2,344) for Regimes B and C. *Persistence fit (n)* counts contemporary Regime C species (*y*<sub>max</sub> ≥ 1975) used to calibrate the right-truncated taxonomic-group undetected-persistence detection-bias submodel (Δ<sub>*g*</sub>).

**Extended Data Table 2.** Posterior extinction rates and acceleration across island endemism, ecosystems, biogeographic realms, and taxonomic groups (1750–2025). Group-averaged marginal extinction rates in extinctions per million species-years (E/MSY; standardized to full assessment completeness *x*_bias_ = 0 and baseline discovery vulnerability *u* = 0) across three historical periods. Values report posterior medians with 90% credible intervals [5%, 95%] in brackets. Fold change (×) gives the posterior ratio of recent (1975–2025) to pre-1900 (1750–1900) rates, ordered from highest to lowest acceleration within each category; *P*(accel) denotes the posterior probability that the 1975–2025 rate exceeds the 1750–1900 rate.

|  | **Historical extinction rate (E/MSY)**<sup>*1*</sup> |  |  | **Acceleration** |  |
| **Model component** | **1750–1900** | **1900–1975** | **1975–2025** | **Fold change (×)**<sup>*2*</sup> | ***P*(accel)**<sup>*3*</sup> |
|---|---|---|---|---|---|
| **Global baseline** |  |  |  |  |  |
| Global total | 53 [32, 87] | 93 [60, 146] | 149 [95, 230] | ×2.8 [2.1, 3.7] | >0.99 |
| **Island endemism** |  |  |  |  |  |
| Continental | 15 [8, 27] | 50 [31, 80] | 125 [81, 195] | ×8.4 [5.6, 13.4] | >0.99 |
| Island endemic | 177 [106, 294] | 234 [150, 371] | 224 [141, 347] | ×1.2 [0.9, 1.7] | 0.89 |
| **Ecosystems** |  |  |  |  |  |
| Freshwater | 23 [9, 51] | 111 [67, 187] | 369 [230, 586] | ×16.4 [7.7, 35.8] | >0.99 |
| Terrestrial | 64 [39, 106] | 97 [63, 152] | 110 [70, 167] | ×1.7 [1.3, 2.3] | >0.99 |
| Marine | 17 [6, 43] | 21 [10, 43] | 27 [13, 51] | ×1.5 [0.6, 4.5] | 0.75 |
| **Biogeographic realms** |  |  |  |  |  |
| Nearctic | 10 [5, 23] | 126 [78, 204] | 156 [96, 256] | ×15.2 [7.4, 33.2] | >0.99 |
| Palearctic | 16 [8, 31] | 46 [27, 80] | 117 [71, 193] | ×7.3 [4.5, 11.9] | >0.99 |
| Oceanian | 76 [37, 147] | 394 [249, 627] | 376 [232, 597] | ×4.9 [2.9, 9.5] | >0.99 |
| Neotropical | 40 [22, 73] | 65 [41, 104] | 144 [93, 219] | ×3.5 [2.4, 5.6] | >0.99 |
| Indomalayan | 51 [20, 112] | 47 [27, 83] | 119 [74, 190] | ×2.4 [1.1, 5.7] | 0.98 |
| Antarctic | 6.1 [2.5, 14.6] | 10 [4, 22] | 13 [5, 28] | ×2.1 [0.9, 5.2] | 0.92 |
| Afrotropical | 110 [64, 192] | 106 [63, 184] | 205 [126, 324] | ×1.8 [1.3, 2.6] | >0.99 |
| Australasian | 43 [20, 89] | 122 [77, 192] | 70 [42, 112] | ×1.6 [0.8, 3.3] | 0.88 |
| **Taxonomic groups** |  |  |  |  |  |
| Fishes | 13 [3, 38] | 61 [32, 114] | 267 [158, 443] | ×21.6 [7.0, 76.2] | >0.99 |
| Crustaceans | 24 [5, 96] | 120 [52, 246] | 276 [158, 462] | ×11.3 [2.9, 49.2] | >0.99 |
| Amphibians | 57 [14, 190] | 33 [14, 70] | 515 [330, 768] | ×8.8 [2.7, 35.8] | >0.99 |
| Corals | 10 [2, 51] | 42 [7, 174] | 89 [16, 334] | ×7.7 [1.3, 55.2] | 0.97 |
| Gymnosperms | 30 [8, 93] | 42 [16, 100] | 105 [50, 212] | ×3.4 [1.0, 12.6] | 0.95 |
| Insects | 25 [9, 60] | 114 [65, 198] | 74 [40, 131] | ×2.9 [1.3, 7.8] | 0.98 |
| Molluscs | 112 [60, 195] | 201 [117, 346] | 305 [175, 516] | ×2.7 [1.9, 4.1] | >0.99 |
| Mammals | 96 [44, 192] | 363 [231, 581] | 241 [142, 402] | ×2.5 [1.3, 5.2] | >0.99 |
| Ferns and allies | 55 [16, 174] | 88 [34, 233] | 135 [63, 297] | ×2.5 [0.7, 8.9] | 0.89 |
| Flowering plants | 34 [18, 66] | 52 [30, 91] | 56 [32, 96] | ×1.6 [1.0, 2.7] | 0.96 |
| Arachnids | 133 [40, 389] | 95 [33, 234] | 195 [98, 371] | ×1.4 [0.5, 4.8] | 0.71 |
| Reptiles | 70 [33, 140] | 36 [17, 70] | 70 [39, 124] | ×1.0 [0.6, 1.9] | 0.50 |
| Birds | 175 [97, 309] | 244 [154, 386] | 171 [104, 283] | ×1.0 [0.6, 1.7] | 0.47 |

<sup>*1*</sup> Posterior medians accompanied by 90% credible intervals [5%, 95%] in brackets.
<sup>*2*</sup> Posterior ratio of recent (1975–2025) relative to pre-1900 (1750–1900) extinction rates.
<sup>*3*</sup> Posterior probability of acceleration: P(Rate 1975–2025 / Rate 1750–1900 > 1).

## References

1. Smith, F. D. M., May, R. M., Pellew, R., Johnson, T. H. & Walter, K. S. Estimating extinction rates. Nature 364, 494–496 (1993).

2. Pimm, S. L., Russell, G. J., Gittleman, J. L. & Brooks, T. M. The Future of Biodiversity. Science 269, 347–350 (1995).

3. Lawton, J. H. & May, R. M., eds. Extinction Rates. (Oxford University Press, Oxford, 1996). doi:10.1093/oso/9780198548294.001.0001.

4. Pimm, S., Raven, P., Peterson, A., Şekercioğlu, Ç. H. & Ehrlich, P. R. Human impacts on the rates of recent, present, and future bird extinctions. Proc. Natl. Acad. Sci. 103, 10941–10946 (2006).

5. Stork, N. E. Re-assessing current extinction rates. Biodivers. Conserv. 19, 357–371 (2010).

6. Barnosky, A. D. et al. Has the Earth’s sixth mass extinction already arrived? Nature 471, 51–57 (2011).

7. Proença, V. & Pereira, H. M. Comparing Extinction Rates: Past, Present, and Future. in Encyclopedia of Biodiversity 167–176 (Elsevier, 2013). doi:10.1016/B978-0-12-384719-5.00411-1.

8. Pimm, S. L. et al. The biodiversity of species and their rates of extinction, distribution, and protection. Science 344, 1246752 (2014).

9. Alroy, J. Current extinction rates of reptiles and amphibians. Proc. Natl. Acad. Sci. 112, 13003–13008 (2015).

10. Lamkin, M. & Miller, A. I. On the Challenge of Comparing Contemporary and Deep-Time Biological-Extinction Rates. BioScience 66, 785–789 (2016).

11. Rounsevell, M. D. A. et al. A biodiversity target based on species extinctions. Science 368, 1193–1195 (2020).

12. Humphreys, A. M., Fisher, D. O., Witts, N. A., Silvestro, D. & Antonelli, A. Harnessing the benefits of herbarium specimen digitisation for inferring recent and ongoing plant extinctions. New Phytol. 251, 677–688 (2026).

13. Ceballos, G. et al. Accelerated modern human-induced species losses: Entering the sixth mass extinction. Sci. Adv. 1, e1400253–e1400253 (2015).

14. Ceballos, G. & Ehrlich, P. R. Mutilation of the tree of life via mass extinction of animal genera. Proc. Natl. Acad. Sci. 120, e2306987120 (2023).

15. Cowie, R. H., Bouchet, P. & Fontaine, B. The Sixth Mass Extinction: fact, fiction or speculation? Biol. Rev. 97, 640–663 (2022).

16. Wiens, J. J. & Saban, K. E. Questioning the sixth mass extinction. Trends Ecol. Evol. 40, 375–384 (2025).

17. Cowie, R. H., Bouchet, P. & Fontaine, B. Denying that we may be experiencing the start of the Sixth Mass Extinction paves the way for it to happen. Trends Ecol. Evol. 40, 722–723 (2025).

18. Wiens, J. J. & Saban, K. E. Recent extinctions of plant and animal genera are rare, localized, and decelerated. PLOS Biol. 23, e3003356 (2025).

19. Saban, K. E. & Wiens, J. J. Unpacking the extinction crisis: rates, patterns and causes of recent extinctions in plants and animals. Proc. R. Soc. B Biol. Sci. 292, 20251717 (2025).

20. Alroy, J. A simple Bayesian method of inferring extinction. Paleobiology 40, 584–607 (2014).

21. Boakes, E. H., Rout, T. M. & Collen, B. Inferring species extinction: the use of sighting records. Methods Ecol. Evol. 6, 678–687 (2015).

22. Moura, M. R. & Jetz, W. Shortfalls and opportunities in terrestrial vertebrate species discovery. Nat. Ecol. Evol. 5, 631–639 (2021).

23. Brook, B. W., Sodhi, N. S. & Bradshaw, C. J. A. Synergies among extinction drivers under global change. Trends Ecol. Evol. 23, 453–460 (2008).

24. Côté, I. M., Darling, E. S. & Brown, C. J. Interactions among ecosystem stressors and their importance in conservation. Proc. R. Soc. B Biol. Sci. 283, 20152592 (2016).

25. Díaz, S. et al. Pervasive human-driven decline of life on Earth points to the need for transformative change. Science 366, eaax3100 (2019).

26. Leclère, D. et al. Bending the curve of terrestrial biodiversity needs an integrated strategy. Nature 585, 551–556 (2020).

27. Brauman, K. A. et al. Global trends in nature’s contributions to people. Proc. Natl. Acad. Sci. 117, 32799–32805 (2020).

28. Moffett, E. R. et al. Biodiversity safeguards ecosystem services and functions worldwide. Nat. Ecol. Evol. 10, 2037–2048 (2026).

29. IUCN. The IUCN Red List of Threatened Species. Version 2026-1. https://www.iucnredlist.org. Accessed on 2 October 2026. (2026).

30. Butchart, S., Stattersfield, A. & Brooks, T. Going or gone: Defining ‘Possibly Extinct’ species to give a truer picture of recent extinctions. Bull. Br. Ornithol. Club 126A, 7–24 (2005).

31. Smith, D. et al. Extinct in the wild: The precarious state of Earth’s most threatened group of species. Science 379, eadd2889 (2023).

32. Russell, J. C. & Kueffer, C. Island Biodiversity in the Anthropocene. Annu. Rev. Environ. Resour. 44, 31–60 (2019).

33. IPBES. Global Assessment Report on Biodiversity and Ecosystem Services of the Intergovernmental Science-Policy Platform on Biodiversity and Ecosystem Services. https://zenodo.org/doi/10.5281/zenodo.3831673 (2019) doi:10.5281/ZENODO.3831673.

34. Ramm, K., Brown, C., Arneth, A. & Rounsevell, M. Expansion and increase of human pressures on global land ecosystems between 1990 and 2020. Preprint at 10.64898/2026.04.16.718867 (2026).

35. McCauley, D. J. et al. Marine defaunation: Animal loss in the global ocean. Science 347, 1255641 (2015).

36. Clarke, S. H. et al. Global assessment of effective population sizes: Consistent taxonomic differences in meeting the 50/500 rule. Mol. Ecol. 33, e17353 (2024).

37. Mora, C., Tittensor, D. P., Adl, S., Simpson, A. G. B. & Worm, B. How Many Species Are There on Earth and in the Ocean? PLOS Biol. 9, e1001127 (2011).

38. del Monte-Luna, P. et al. A review of recent and future marine extinctions. Camb. Prisms Extinction 1, e13 (2023).

39. Riehl, T. et al. Marine conservation: linking taxonomy, Red Listing, and public engagement. Trends Ecol. Evol. 41, 541–555 (2026).

40. Butchart, S. H. M., Stattersfield, A. J. & Collar, N. J. How many bird extinctions have we prevented? Oryx 40, 266–278 (2006).

41. Bolam, F. C. et al. How many bird and mammal extinctions has recent conservation action prevented? Conserv. Lett. 14, e12762 (2021).

42. Langhammer, P. F. et al. The positive impact of conservation action. Science 384, 453–458 (2024).

43. Kent, J. T. & O’Quigley, J. Measures of dependence for censored survival data. Biometrika 75, 525–534 (1988).

44. Cahill, N., Rahmstorf, S. & Parnell, A. C. Change points of global temperature. Environ. Res. Lett. 10, 084002 (2015).

45. Abram, N. J. et al. Early onset of industrial-era warming across the oceans and continents. Nature 536, 411–418 (2016).

46. Capinha, C., Essl, F., Seebens, H., Moser, D. & Pereira, H. M. The dispersal of alien species redefines biogeography in the Anthropocene. Science 348, 1248–1251 (2015).

47. Capdevila, P. et al. Halting predicted vertebrate declines requires tackling multiple drivers of biodiversity loss. Sci. Adv. 12, eadx7973 (2026).

48. Jaureguiberry, P. et al. The direct drivers of recent global anthropogenic biodiversity loss. Sci. Adv. 8, eabm9982 (2022).

49. Keck, F. et al. The global human impact on biodiversity. Nature 641, 395–400 (2025).

50. Wunderling, N. et al. Climate tipping point interactions and cascades: a review. Earth Syst. Dyn. 15, 41–74 (2024).

51. Trisos, C. H., Merow, C. & Pigot, A. L. The projected timing of abrupt ecological disruption from climate change. Nature 580, 496–501 (2020).

52. Urban, M. C. Climate change extinctions. Science 386, 1123–1128 (2024).

53. Jones, H. P. et al. Invasive mammal eradication on islands results in substantial conservation gains. Proc. Natl. Acad. Sci. 113, 4033–4038 (2016).

54. Steffen, W., Broadgate, W., Deutsch, L., Gaffney, O. & Ludwig, C. The trajectory of the Anthropocene: The Great Acceleration. Anthr. Rev. 2, 81–98 (2015).

55. Govaerts, R., Nic Lughadha, E., Black, N., Turner, R. & Paton, A. The World Checklist of Vascular Plants, a continuously updated resource for exploring global plant diversity. Sci. Data 8, 215 (2021).

56. Brown, M. J. M. et al. rWCVP: a companion R package to the World Checklist of Vascular Plants. New Phytol. 240, 1355–1365 (2023).

57. Thompson, C. J., Koshkina, V., Burgman, M. A., Butchart, S. H. M. & Stone, L. Inferring extinctions II: A practical, iterative model based on records and surveys. Biol. Conserv. 214, 328–335 (2017).

58. Akçakaya, H. R. et al. Inferring extinctions III: A cost-benefit framework for listing extinct species. Biol. Conserv. 214, 336–342 (2017).

59. Tarr, S. & Townsend, I. iucnredlist: An R package for the IUCN Red List API. (2024).

60. Klein, J. P. & Moeschberger, M. L. Survival Analysis: Techniques for Censored and Truncated Data. (Springer, New York, 2003). doi:10.1007/b97377.

61. Sun, J. The Statistical Analysis of Interval-Censored Failure Time Data. (Springer, New York, 2006). doi:10.1007/0-387-37119-2.

62. Brummitt, R. K. World Geographical Scheme for Recording Plant Distributions. (Hunt Institute for Botanical Documentation, Pittsburgh, 2001).

63. Gallagher, R. V. et al. Global shortfalls in threat assessments for endemic flora by country. Plants People Planet 5, 885–898 (2023).

64. Olson, D. M. et al. Terrestrial Ecoregions of the World: A New Map of Life on Earth. BioScience 51, 933 (2001).

65. Salafsky, N. et al. A Standard Lexicon for Biodiversity Conservation: Unified Classifications of Threats and Actions. Conserv. Biol. 22, 897–911 (2008).

66. Pearl, J. Causality: Models, Reasoning, and Inference. (Cambridge University Press, Cambridge, 2009). doi:10.1017/CBO9780511803161.

67. Arif, S. & MacNeil, M. A. Applying the structural causal model framework for observational causal inference in ecology. Ecol. Monogr. 93, e1554 (2023).

68. Gelman, A. et al. Bayesian Workflow. (Chapman & Hall/CRC, 2026). doi:10.1201/9781003044024.

69. Skrondal, A. & Rabe-Hesketh, S. Generalized Latent Variable Modeling: Multilevel, Longitudinal, and Structural Equation Models. (Chapman & Hall/CRC, Boca Raton, 2004). doi:10.1201/9780203489437.

70. Plummer, M. Cuts in Bayesian graphical models. Stat. Comput. 25, 37–43 (2015).

71. Simpson, D., Rue, H., Riebler, A., Martins, T. G. & Sørbye, S. H. Penalising Model Component Complexity: A Principled, Practical Approach to Constructing Priors. Statist. Sci. 32, 1–28 (2017).

72. Suissa, S. Immortal time bias in pharmacoepidemiology. Am. J. Epidemiol. 167, 492–499 (2008).

73. Breslow, N. E. & Storer, B. E. General relative risk functions for case-control studies. Am. J. Epidemiol. 122, 149–162 (1985).

74. Gelman, A. & Pardoe, I. Bayesian measures of explained variance and pooling in multilevel (hierarchical) models. Technometrics 48, 241–251 (2006).

75. Nakagawa, S. & Schielzeth, H. A general and simple method for obtaining R2 from generalized linear mixed-effects models. Methods Ecol. Evol. 4, 133–142 (2013).

76. Ovaskainen, O. et al. How to make more out of community data? A conceptual framework and its implementation as models and software. Ecol. Lett. 20, 561–576 (2017).

77. Pratt, J. W. Dividing the indivisible: Using simple symmetry to partition variance explained. in Proceedings of the Second International Tampere Conference in Statistics (eds. Pukkila, T. & Puntanen, S.) 245–260 (Department of Mathematical Sciences, University of Tampere, Tampere, Finland, 1987).

78. Ray-Mukherjee, J. et al. Using commonality analysis in multiple regressions: a tool to decompose regression effects in the face of multicollinearity. Methods Ecol. Evol. 5, 320–328 (2014).

79. Vehtari, A., Gelman, A. & Gabry, J. Practical Bayesian model evaluation using leave-one-out cross-validation and WAIC. Stat. Comput. 27, 1413–1432 (2017).

80. Robins, J. A new approach to causal inference in mortality studies with a sustained exposure period— application to control of the healthy worker survivor effect. Math. Model. 7, 1393–1512 (1986).

81. Hernán, M. A. & Robins, J. M. Causal Inference: What If. (Chapman & Hall/CRC, Boca Raton, 2020).

82. Shapley, L. S. A value for n-person games. in Contributions to the Theory of Games, Volume II (eds. Kuhn, H. W. & Tucker, A. W.) 307–317 (Princeton University Press, Princeton, NJ, 1953). doi:10.1515/9781400881970-018.

83. Owen, A. B. Sobol’ indices and Shapley value. SIAM/ASA J. Uncertain. Quantif. 2, 245–251 (2014).

84. de Valpine, P. et al. Programming with models: Writing statistical algorithms for general model structures with NIMBLE. J. Comput. Graph. Stat. 26, 403–413 (2017).

85. Turek, D., de Valpine, P. & Paciorek, C. J. nimbleHMC: Hamiltonian Monte Carlo and Other Gradient-Based MCMC Sampling Algorithms for ‘nimble’. 10.32614/CRAN.package.nimbleHMC (2026).

86. Hoffman, M. D. & Gelman, A. The No-U-Turn Sampler: Adaptively setting path lengths in Hamiltonian Monte Carlo. J. Mach. Learn. Res. 15, 1593–1623 (2014).

87. Yu, Y. & Meng, X.-L. To Center or Not to Center: That Is Not the Question—An Ancillarity–Sufficiency Interweaving Strategy (ASIS) for Boosting MCMC Efficiency. J. Comput. Graph. Stat. 20, 531–570 (2011).

88. Vehtari, A., Gelman, A., Simpson, D., Carpenter, B. & Bürkner, P.-C. Rank-normalization, folding, and localization: An improved R-hat for assessing convergence of MCMC. Bayesian Anal. 16, 667–718 (2021).

89. Pebesma, E. Simple features for R: Standardized support for spatial vector data. R J. 10, 439–446 (2018).

90. Wickham, H. et al. Welcome to the tidyverse. J. Open Source Softw. 4, 1686 (2019).

91. Wickham, H. Ggplot2: Elegant Graphics for Data Analysis. (Springer, New York, 2016). doi:10.1007/978-3-319-24277-4.

