## Supplementary Information for "Anthropogenic threats accelerate species extinction rates"

[*]e-mail: joerg.albrecht@senckenberg.de

#### Contents

##### Supplementary Figures

- **Supplementary Figure 1 |** Historical contraction in geographic range breadth across species description cohorts
- **Supplementary Figure 2 |** Increase in contemporary IUCN Red List threat rank across species description cohorts
- **Supplementary Figure 3 |** Latent cohort vulnerability scores across species description cohorts
- **Supplementary Figure 4 |** Sensitivity of historical extinction rates and fold-acceleration across model specifications
- **Supplementary Figure 5 |** Pairwise correlation structure among linear-predictor hazard blocks across historical periods
- **Supplementary Figure 6 |** Sensitivity of multi-threat crowding, counterfactual threat attribution, and per-species threat potency across model specifications

##### Supplementary Tables

- **Supplementary Table 1 |** Seven-block variance decomposition and out-of-sample predictive importance across historical periods
- **Supplementary Table 2 |** Out-of-sample species-level PSIS-LOO cross-validation across the model tree
- **Supplementary Table 3 |** Posterior parameter summaries and MCMC convergence diagnostics for the primary model ($M_{CR(\phi)}$)
- **Supplementary Table 4 |** Species-pool complementarity versus dominant-threat masking gains across multi-threat combinations

### Supplementary Figures

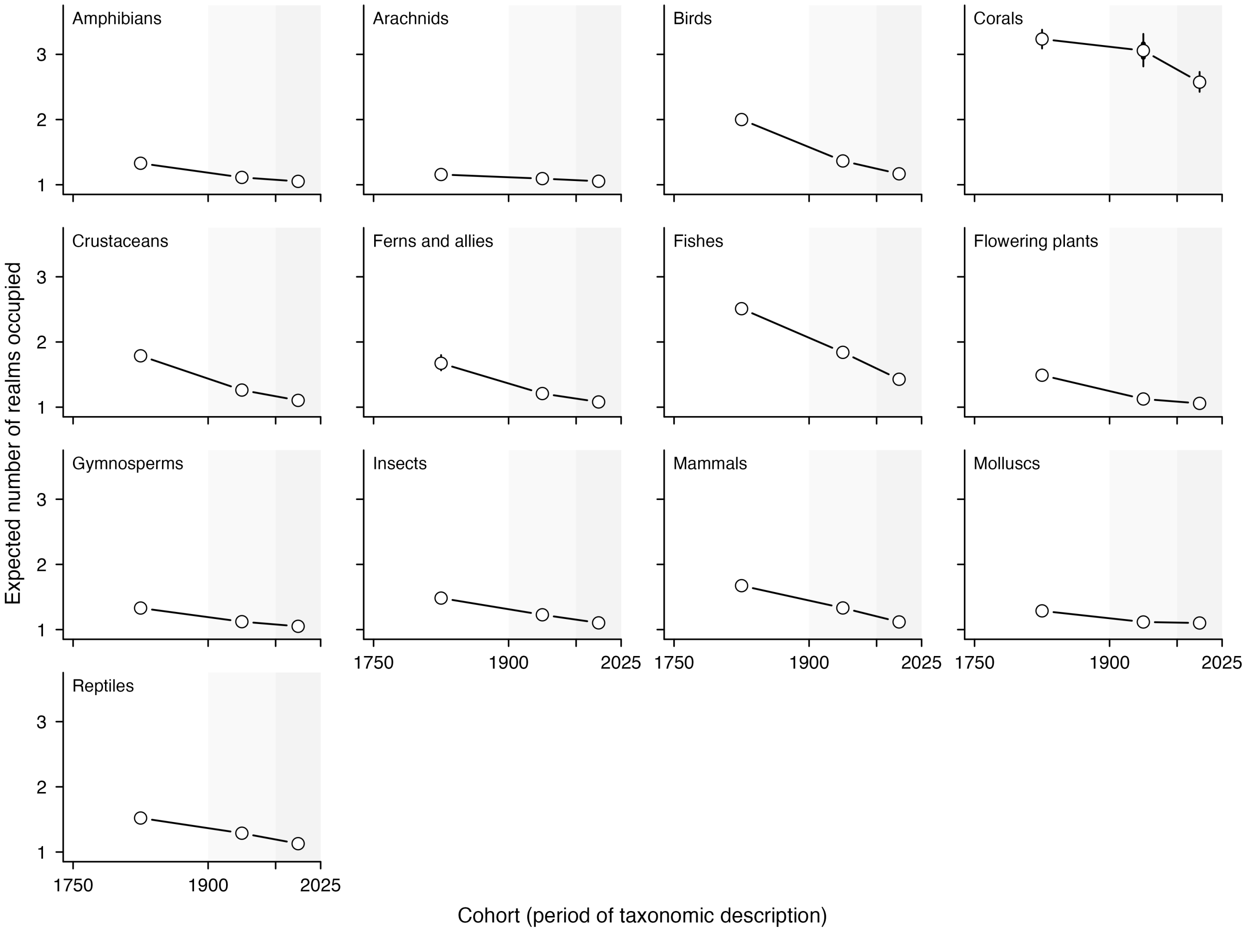

**Supplementary Figure 1 | Historical contraction in geographic range breadth across species description cohorts.** Trajectories of expected biogeographic realm occupancy ($W$, ordered-probit discovery-bias submodel) across taxonomic description cohorts (1750–1900, 1900–1975, and 1975–2025) for the 13 evaluated taxonomic groups. Open circles denote posterior medians; thick and thin vertical bars denote 50% and 90% credible intervals, respectively. Earlier-described cohorts systematically occupy broader geographic ranges across taxonomic groups ($\hat{\gamma}_W = $ -1.44 [-1.47, -1.41]), reflecting progressive taxonomic discovery of narrow-range endemics.

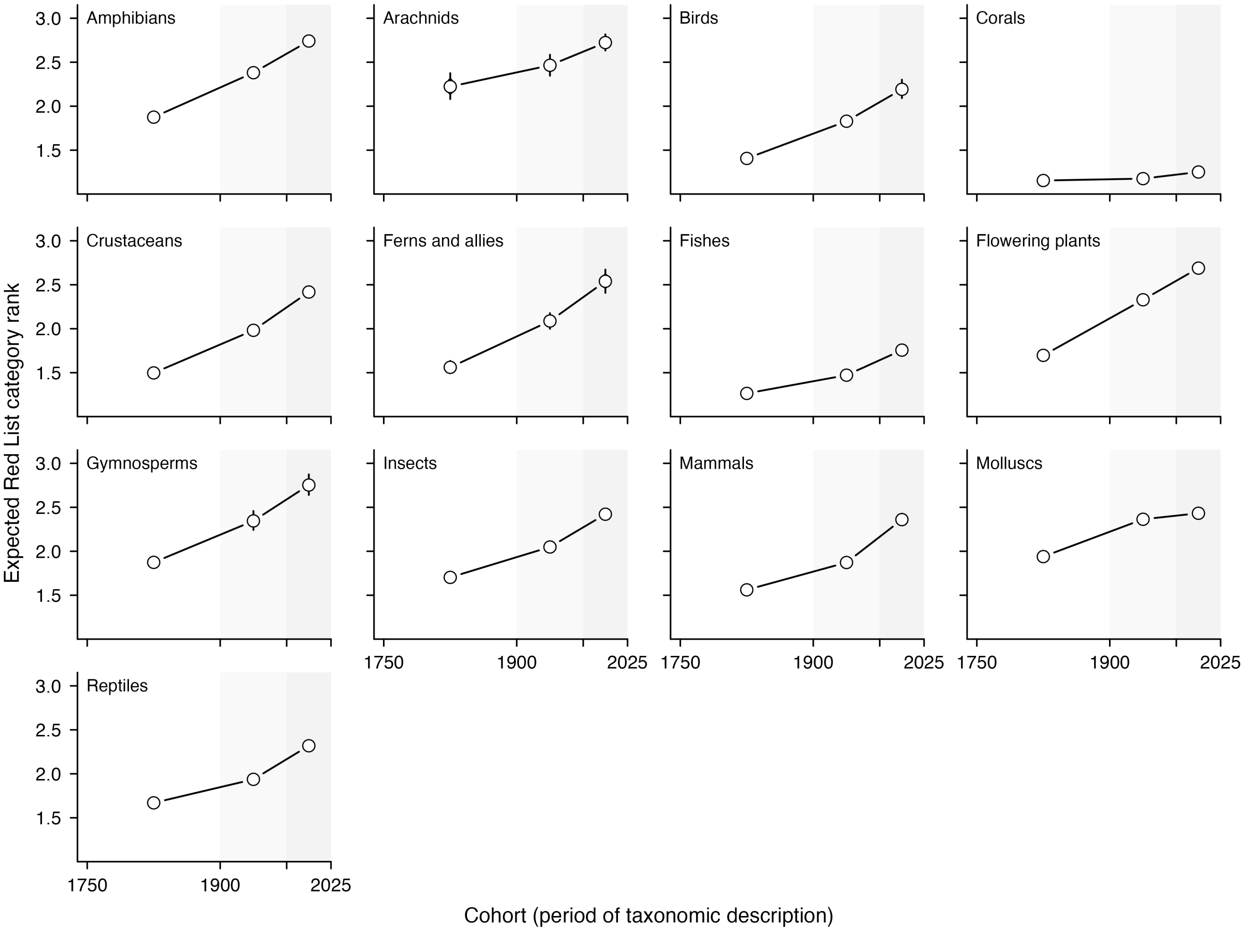

**Supplementary Figure 2 | Increase in contemporary IUCN Red List threat rank across species description cohorts.** Trajectories of expected IUCN Red List category rank ($V$: 1 = Least Concern, 2 = Near Threatened, 3 = Vulnerable, 4 = Endangered, 5 = Critically Endangered, 6 = Extinct/Extinct in the Wild) across taxonomic description cohorts (1750–1900, 1900–1975, and 1975–2025) for the 13 evaluated taxonomic groups, derived from the ordered-probit discovery-bias submodel. Open circles denote posterior medians; thick and thin vertical bars denote 50% and 90% credible intervals, respectively.

---

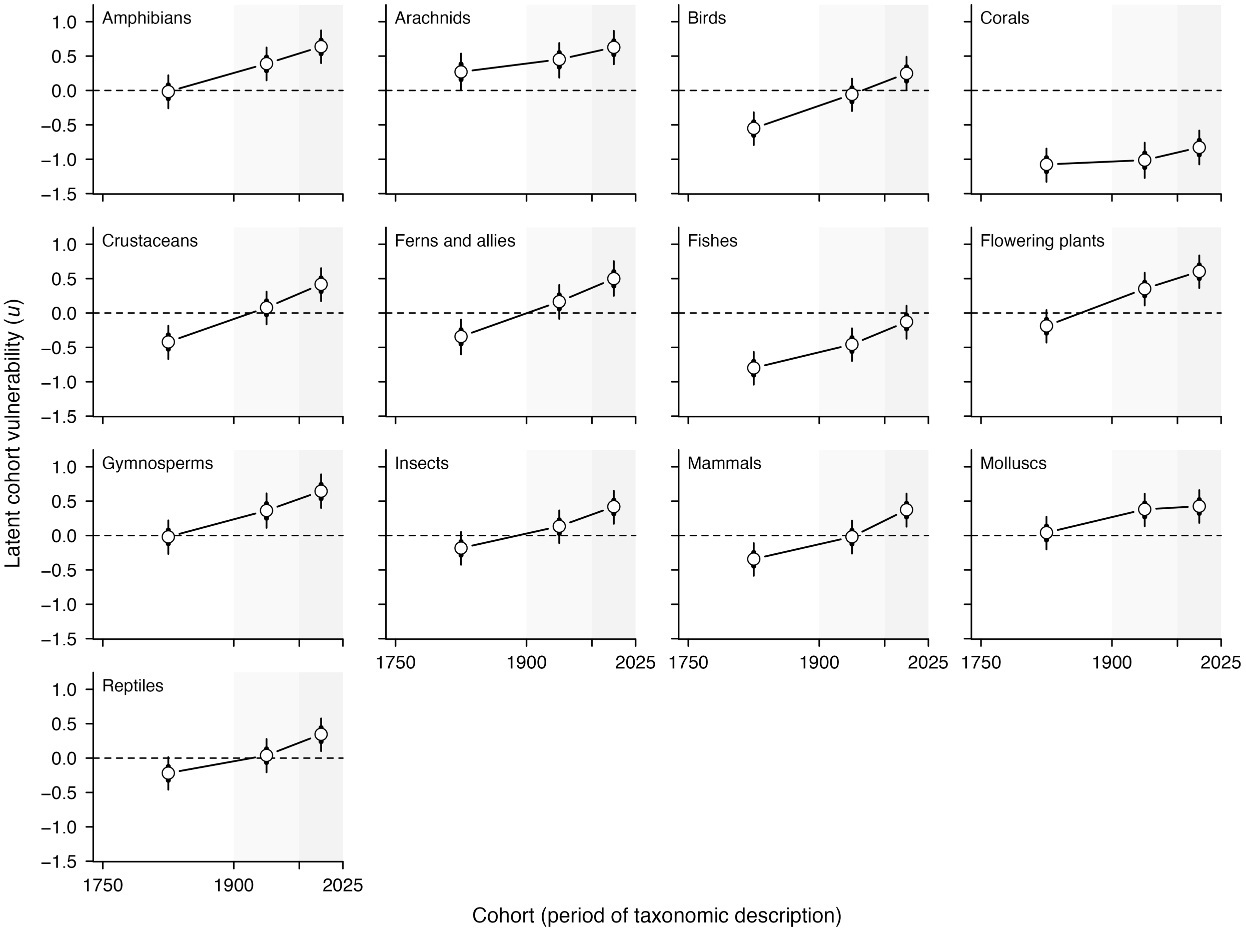

**Supplementary Figure 3 | Latent cohort vulnerability scores across species description cohorts.** Trajectories of inferred latent cohort discovery vulnerability ($u_{k,m}$) across taxonomic description cohorts (1750–1900, 1900–1975, and 1975–2025; horizontal dashed line marks the grand-mean reference $u = 0$) for the 13 evaluated taxonomic groups. Open circles denote posterior medians; thick and thin vertical bars denote 50% and 90% credible intervals, respectively.

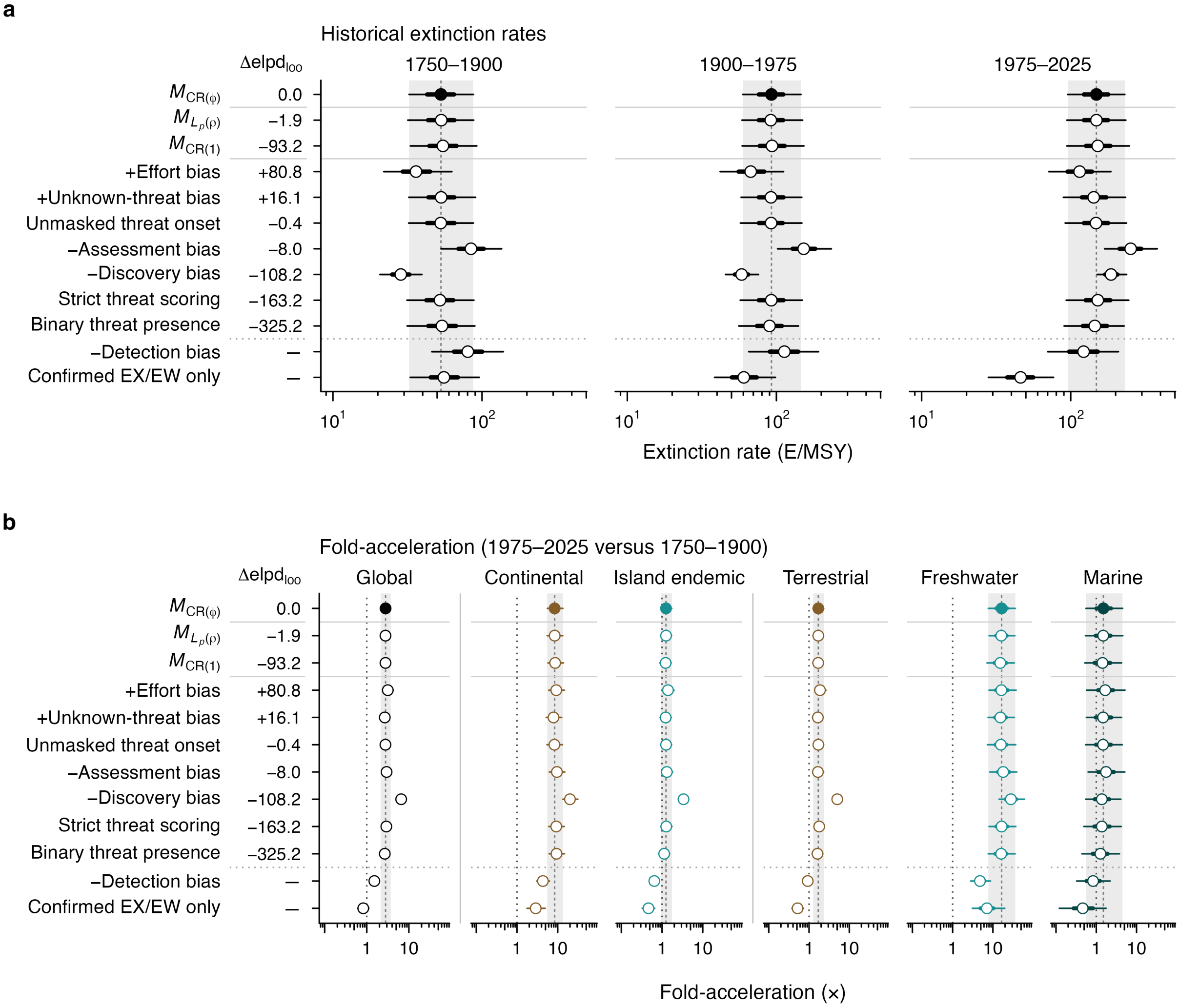

**Supplementary Figure 4 | Sensitivity of historical extinction rates and fold-acceleration across model specifications. a,** Global extinction rates (E/MSY, $\log_{10}$ scale) across 1750–1900, 1900–1975, and 1975–2025. **b,** Fold-acceleration ($\times$, $\log_{10}$ scale; posterior ratio of 1975–2025 to 1750–1900 rates; vertical dotted line marks $1\times$, no net change) globally and stratified by island endemism (Continental, Island endemic) and ecosystem (Terrestrial, Freshwater, Marine). Rows compare the primary competing-risks crowding model ($M_{CR(\phi)}$, filled circles; vertical dashed line and grey band mark its posterior median and 90% credible interval) against alternative multi-threat operators ($M_{Lp(\rho)}$, $M_{CR(1)}$) and nine sensitivity models varying observational bias controls, threat scoring, historical threat onset, or outcome definitions (open circles; thick and thin horizontal bars denote 50% and 90% credible intervals). Models within each branch are ordered by out-of-sample predictive accuracy ($\Delta\mathrm{elpd}_{\mathrm{loo}}$ relative to $M_{CR(\phi)}$, shown at left; Supplementary Table 2). Below the horizontal dotted rule, *−Detection bias* ($\Delta_k = 0$) and *Confirmed EX/EW only* (omitting 1,422 CR(PE)/CR(PEW) species) modify censoring windows or event definitions (— denotes incomparable $\Delta\mathrm{elpd}_{\mathrm{loo}}$).

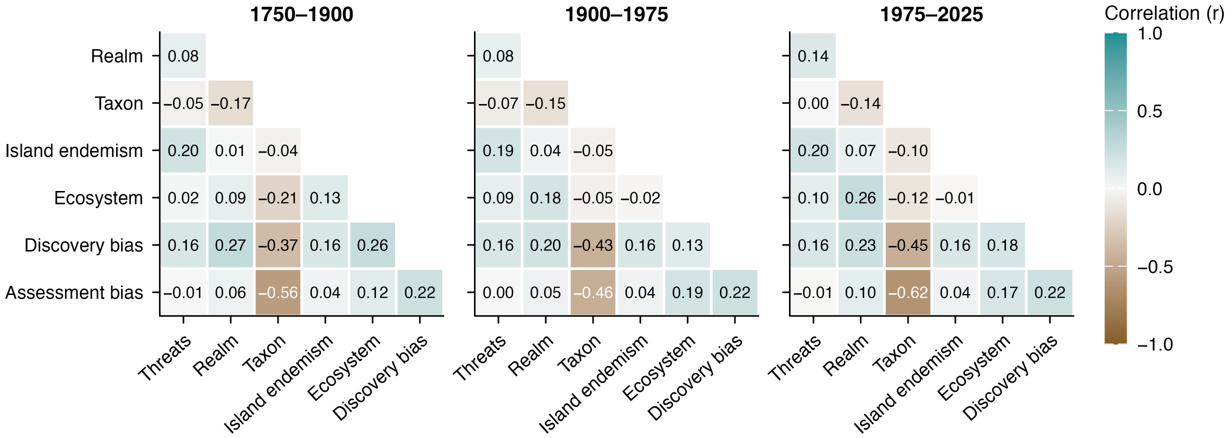

**Supplementary Figure 5 | Pairwise correlation structure among linear-predictor hazard blocks across historical periods.** Lower-triangular correlation heatmaps displaying posterior mean Pearson correlation coefficients ($r$) among species-level block linear predictors ($\eta_{b,i,p}$) across 1750–1900, 1900–1975, and 1975–2025 ($N$ = 148,763 species). Strong negative correlations between taxonomic group and assessment bias ($r$ = -0.46 to -0.62) and between taxonomic group and discovery bias ($r$ = -0.37 to -0.45) reflect suppressor covariance between taxonomic group identity and observational filters (Supplementary Table 1).

---

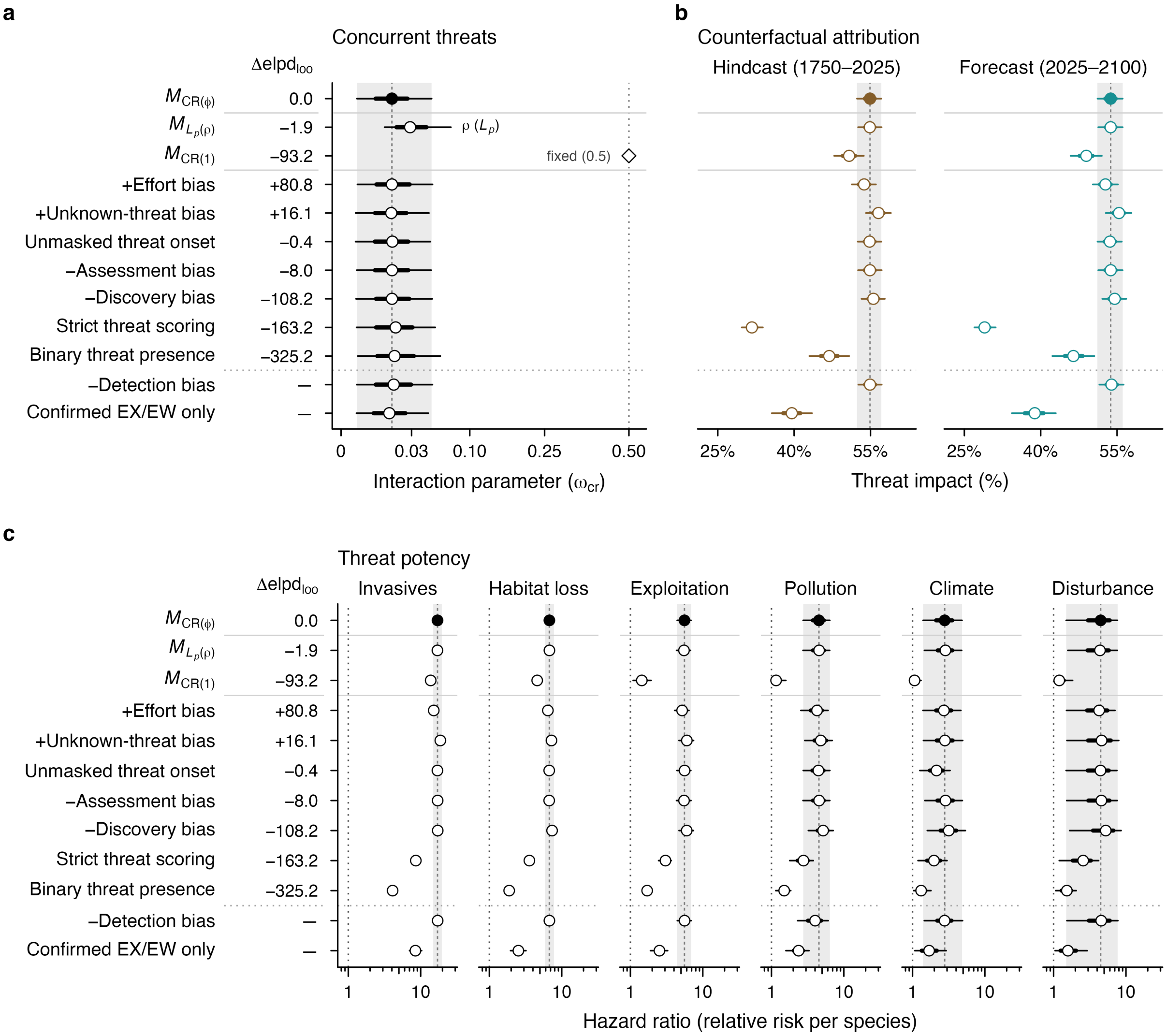

**Supplementary Figure 6 | Sensitivity of multi-threat crowding, counterfactual threat attribution, and per-species threat potency across model specifications.** **a,** Multi-threat interaction parameter ($\omega_{\mathrm{cr}} = (1 + \phi_{\mathrm{cr}})^{-1}$ on square-root scale: 0 = pure dominant-threat masking, vertical dotted line at 0.50 = additive competing risks; open diamond marks fixed $\omega_{\mathrm{cr}} = 0.5$ in $M_{CR(1)}$, and annotated circle reports the $L_p$ curvature exponent $\rho$ in $M_{Lp(\rho)}$). **b,** Counterfactual percentage reduction in cumulative extinctions under simultaneous removal of all six anthropogenic threats across historical hindcasts (1750–2025) and status-quo forecasts (2025–2100). **c,** Per-species threat potency ($\mathrm{HR}_k = \exp(\gamma_k)$, $\log_{10}$ scale; vertical dotted line marks $\mathrm{HR} = 1$) across the six anthropogenic threat classes. Symbols, shaded primary-model reference bands, $\Delta \mathrm{elpd}_{\mathrm{loo}}$ ordering, and bottom outcome-redefinition rows (*−Detection bias*, *Confirmed EX/EW only*) follow Supplementary Fig. 4 (Supplementary Table 2).

### Supplementary Tables

**Supplementary Table 1 | Seven-block variance decomposition and out-of-sample predictive importance across historical periods.** Finite-population partitioning of species-level log-hazard linear-predictor variance ($\mathrm{Var}(\eta_p)$) across all seven structural blocks (five ecological blocks plus assessment and discovery biases; posterior means with 90% credible intervals [5%, 95%]) across 1750–1900, 1900–1975, and 1975–2025, showing normalized direct variance shares ($\mathrm{Var}(\eta_b)/\sum_l \mathrm{Var}(\eta_l)$), symmetric covariance-allocated marginal contributions ($\mathrm{Cov}(\eta_b, \eta)/\mathrm{Var}(\eta)$), unique variance ratios ($\mathrm{Var}(\eta_b)/\mathrm{Var}(\eta)$), total and ecological Kent & O’Quigley $R^2$, and out-of-sample predictive drops when each block is omitted ($\Delta\mathrm{elpd}_{\mathrm{loo}} \pm \mathrm{s.e.}$).

| | Share of direct hazard variance (Fig. 3a) | | | Covariance-adjusted share (50/50 split) | | | Unique variance / var_total | | | Unique predictive contribution (Fig. 3b) |
| --- | --- | --- | --- | --- | --- | --- | --- | --- | --- | --- |
| **Model component / Metric** | **1750–1900** | **1900–1975** | **1975–2025** | **1750–1900** | **1900–1975** | **1975–2025** | **1750–1900** | **1900–1975** | **1975–2025** | **$\Delta\mathrm{elpd}_{\mathrm{loo}}$ (s.e.)** |
| **Predictor components** | | | | | | | | | | |
| Island endemism | 0.25 [0.15, 0.36] | 0.12 [0.08, 0.17] | 0.02 [0.01, 0.03] | 0.30 [0.20, 0.42] | 0.17 [0.12, 0.23] | 0.03 [0.02, 0.05] | 0.24 [0.14, 0.35] | 0.12 [0.08, 0.18] | 0.02 [0.01, 0.03] | 125.1 (18.1) |
| Ecosystem | 0.07 [0.01, 0.16] | 0.07 [0.03, 0.13] | 0.16 [0.10, 0.24] | 0.09 [0.01, 0.20] | 0.11 [0.04, 0.20] | 0.24 [0.17, 0.31] | 0.06 [0.01, 0.15] | 0.07 [0.03, 0.12] | 0.16 [0.11, 0.23] | 85.2 (12.7) |
| Biogeographic realm | 0.20 [0.13, 0.28] | 0.17 [0.13, 0.22] | 0.15 [0.11, 0.19] | 0.23 [0.16, 0.31] | 0.22 [0.17, 0.27] | 0.23 [0.19, 0.28] | 0.19 [0.12, 0.27] | 0.17 [0.12, 0.22] | 0.15 [0.11, 0.18] | 288.2 (25.5) |
| Taxonomic group | 0.19 [0.12, 0.27] | 0.23 [0.18, 0.28] | 0.26 [0.20, 0.32] | 0.01 [-0.07, 0.11] | 0.02 [-0.03, 0.09] | 0.02 [-0.01, 0.06] | 0.19 [0.10, 0.31] | 0.22 [0.16, 0.31] | 0.26 [0.18, 0.36] | 224.5 (21.3) |
| Anthropogenic threats | 0.10 [0.07, 0.12] | 0.13 [0.11, 0.16] | 0.14 [0.11, 0.16] | 0.14 [0.11, 0.18] | 0.19 [0.16, 0.22] | 0.20 [0.18, 0.23] | 0.09 [0.06, 0.12] | 0.13 [0.11, 0.16] | 0.13 [0.11, 0.16] | 578.2 (43.2) |
| Assessment bias | 0.04 [0.01, 0.07] | 0.05 [0.02, 0.09] | 0.05 [0.02, 0.09] | 0.02 [-0.00, 0.04] | 0.04 [0.02, 0.07] | 0.02 [0.01, 0.04] | 0.03 [0.01, 0.07] | 0.05 [0.01, 0.10] | 0.05 [0.01, 0.10] | 8.0 (3.1) |
| Discovery bias | 0.16 [0.11, 0.21] | 0.22 [0.17, 0.28] | 0.22 [0.18, 0.27] | 0.21 [0.17, 0.26] | 0.25 [0.19, 0.30] | 0.25 [0.21, 0.28] | 0.15 [0.10, 0.20] | 0.22 [0.16, 0.28] | 0.22 [0.17, 0.28] | 108.2 (16.3) |
| **Variance accounting** | | | | | | | | | | |
| Sum of unique contributions (Σ Unique) | — | — | — | — | — | — | 0.95 | 0.98 | 1.00 | — |
| Shared contribution (2Σ Cov / var_total) | — | — | — | — | — | — | 0.05 [-0.19, 0.26] | 0.02 [-0.13, 0.15] | 0.00 [-0.14, 0.13] | — |
| Net total explained variance | 1.00 | 1.00 | 1.00 | 1.00 | 1.00 | 1.00 | 1.00 | 1.00 | 1.00 | — |
| **Model fit & dispersion** | | | | | | | | | | |
| Total hazard variance (var_total) | 3.47 [2.62, 4.63] | 2.31 [1.97, 2.71] | 2.24 [1.96, 2.58] | 3.47 [2.62, 4.63] | 2.31 [1.97, 2.71] | 2.24 [1.96, 2.58] | 3.47 [2.62, 4.63] | 2.31 [1.97, 2.71] | 2.24 [1.96, 2.58] | — |
| Explanatory power (Kent & O'Quigley $R^2$) | 0.67 [0.61, 0.74] | 0.58 [0.54, 0.62] | 0.58 [0.54, 0.61] | 0.67 [0.61, 0.74] | 0.58 [0.54, 0.62] | 0.58 [0.54, 0.61] | 0.67 [0.61, 0.74] | 0.58 [0.54, 0.62] | 0.58 [0.54, 0.61] | — |
| Explanatory power, ecological only (bias-standardized $R^2$) | 0.61 [0.55, 0.68] | 0.51 [0.46, 0.55] | 0.51 [0.48, 0.55] | 0.61 [0.55, 0.68] | 0.51 [0.46, 0.55] | 0.51 [0.48, 0.55] | 0.61 [0.55, 0.68] | 0.51 [0.46, 0.55] | 0.51 [0.48, 0.55] | — |

**Supplementary Table 2 | Out-of-sample species-level PSIS-LOO cross-validation across the model tree.** Comparison of all 15 candidate models sharing the primary outcome definition ($N$ = 148,763 species; −*Detection bias* and *Confirmed EX/EW only* modify censoring intervals or event definitions and are reported in Supplementary Figs. 4 and 6), grouped by validation branch and ordered within each branch by expected log pointwise predictive density difference ($\Delta \mathrm{elpd}_{\mathrm{loo}}$) relative to the primary reference model ($M_{CR(\phi)}$) at the top, showing total $\mathrm{elpd}_{\mathrm{loo}}$ (s.e.), $\Delta \mathrm{elpd}_{\mathrm{loo}}$ (s.e.), effective parameter counts ($p_{\mathrm{loo}}$), and maximum Pareto-$k$ diagnostics (with counts of species exceeding the 0.7 reliability threshold).

| Model | $\mathrm{elpd}_{\mathrm{loo}}$ (s.e.) | $\Delta\mathrm{elpd}_{\mathrm{loo}}$ (s.e.) | $p_{\mathrm{loo}}$ | max $\hat{k}$ ($n > 0.7$) |
| --- | --- | --- | --- | --- |
| **Primary** | | | | |
| M_CR(phi) | -11101.0 (193.3) | 0.0 (0.0) | 88.1 | 0.57 (0 > 0.7) |
| **Branch 1** | | | | |
| M_Lp(rho) | -11103.0 (193.3) | -1.9 (0.4) | 88.2 | 0.48 (0 > 0.7) |
| M_CR(1) | -11194.3 (195.1) | -93.2 (11.3) | 86.9 | 0.46 (0 > 0.7) |
| **Branch 2** | | | | |
| -System | -11186.2 (194.6) | -85.2 (12.7) | 78.5 | 0.44 (0 > 0.7) |
| -Island | -11226.1 (195.4) | -125.1 (18.1) | 85.7 | 0.54 (0 > 0.7) |
| -Taxon | -11325.5 (196.4) | -224.5 (21.3) | 54.1 | 0.49 (0 > 0.7) |
| -Realm | -11389.2 (197.8) | -288.2 (25.5) | 60.5 | 0.45 (0 > 0.7) |
| -Threat | -11679.2 (203.5) | -578.2 (43.2) | 83.3 | 0.63 (0 > 0.7) |
| **Branch 3** | | | | |
| +EffortBias | -11020.3 (191.7) | 80.8 (14.1) | 88.1 | 0.46 (0 > 0.7) |
| +UnknownThreatBias | -11085.0 (192.8) | 16.1 (6.3) | 89.9 | 0.49 (0 > 0.7) |
| S_noOnsetMask | -11101.5 (193.2) | -0.4 (1.1) | 87.9 | 0.51 (0 > 0.7) |
| -AssessmentBias | -11109.0 (193.4) | -8.0 (3.1) | 86.1 | 0.42 (0 > 0.7) |
| -DiscoveryBias | -11209.2 (195.3) | -108.2 (16.3) | 89.0 | 0.47 (0 > 0.7) |
| S_strictThreat | -11264.2 (196.4) | -163.2 (14.3) | 86.2 | 0.45 (0 > 0.7) |
| S_binaryThreat | -11426.2 (198.0) | -325.2 (29.9) | 83.8 | 0.41 (0 > 0.7) |

**Supplementary Table 3 | Posterior parameter summaries and MCMC convergence diagnostics for the primary model ($M_{CR(\phi)}$).** Posterior mean, standard deviation (SD), median, central 90% credible interval [5%, 95%], split potential scale reduction factor ($\hat{R}$), and bulk and tail effective sample sizes ($\mathrm{ESS}_{\mathrm{bulk}}$, $\mathrm{ESS}_{\mathrm{tail}}$) across all 163 interpretable parameters of the joint survival, right-truncated undetected-persistence, and ordered-probit discovery-bias submodels (8 chains, 2,000 pooled post-warmup draws).

| | | Posterior distribution | | MCMC convergence diagnostics | | |
|---|---|---|---|---|---|---|
| **Parameter** | **Description / Structural factor** | **Mean (SD)** | **Median [90% credible interval]**[1] | **$\hat{R}$**[2] | **$\mathrm{ESS}_{\mathrm{bulk}}$**[3] | **$\mathrm{ESS}_{\mathrm{tail}}$**[3] |
| **Survival Model \| Baseline hazard** | | | | | | |
| log_lambda[1] | Baseline log-hazard, 1750–1900 | -6.70 (0.36) | -6.70 [-7.32, -6.09] | 1.000 | 2010 | 1907 |
| log_lambda[2] | Baseline log-hazard, 1900–1975 | -5.68 (0.31) | -5.68 [-6.18, -5.17] | 1.001 | 2160 | 2016 |
| log_lambda[3] | Baseline log-hazard, 1975–2025 | -5.15 (0.30) | -5.15 [-5.64, -4.68] | 1.003 | 2064 | 1980 |
| **Survival Model \| Island endemism effects** | | | | | | |
| beta_island[1, 1] | Continental (1750–1900) | -1.05 (0.14) | -1.05 [-1.29, -0.82] | 1.000 | 1903 | 1963 |
| beta_island[2, 1] | Continental (1900–1975) | -0.62 (0.08) | -0.62 [-0.75, -0.50] | 1.002 | 1790 | 1982 |
| beta_island[3, 1] | Continental (1975–2025) | -0.24 (0.05) | -0.24 [-0.31, -0.16] | 1.000 | 2083 | 2073 |
| beta_island[1, 2] | Island endemic (1750–1900) | 1.05 (0.14) | 1.05 [0.82, 1.29] | 1.000 | 1903 | 1963 |
| beta_island[2, 2] | Island endemic (1900–1975) | 0.62 (0.08) | 0.62 [0.50, 0.75] | 1.002 | 1790 | 1982 |
| beta_island[3, 2] | Island endemic (1975–2025) | 0.24 (0.05) | 0.24 [0.16, 0.31] | 1.000 | 2083 | 2073 |
| **Survival Model \| Ecosystem & breadth effects** | | | | | | |
| beta_n_system | Ecosystem breadth slope, log(n_system) | -0.67 (0.14) | -0.67 [-0.90, -0.44] | 1.001 | 2101 | 1949 |
| beta_system[1, 1] | Terrestrial (1750–1900) | 0.46 (0.33) | 0.45 [-0.05, 1.02] | 1.000 | 2040 | 1990 |
| beta_system[2, 1] | Terrestrial (1900–1975) | 0.08 (0.17) | 0.07 [-0.19, 0.39] | 0.999 | 2124 | 1721 |
| beta_system[3, 1] | Terrestrial (1975–2025) | 0.21 (0.14) | 0.21 [-0.01, 0.45] | 1.003 | 1981 | 1805 |
| beta_system[1, 2] | Freshwater (1750–1900) | -0.44 (0.38) | -0.43 [-1.07, 0.15] | 1.000 | 2191 | 2138 |
| beta_system[2, 2] | Freshwater (1900–1975) | 0.74 (0.17) | 0.74 [0.48, 1.02] | 1.001 | 2034 | 1983 |
| beta_system[3, 2] | Freshwater (1975–2025) | 1.16 (0.13) | 1.16 [0.96, 1.39] | 1.001 | 2168 | 1782 |
| beta_system[1, 3] | Marine (1750–1900) | -0.02 (0.37) | 0.00 [-0.64, 0.56] | 1.000 | 2203 | 2013 |
| beta_system[2, 3] | Marine (1900–1975) | -0.83 (0.28) | -0.81 [-1.32, -0.39] | 1.000 | 2136 | 2027 |
| beta_system[3, 3] | Marine (1975–2025) | -1.37 (0.24) | -1.36 [-1.79, -1.00] | 1.003 | 2029 | 2045 |
| **Survival Model \| Biogeographic realm & breadth effects** | | | | | | |
| beta_n_realm | Biogeographic range breadth slope, log(n_realm) | -0.69 (0.11) | -0.69 [-0.88, -0.51] | 1.001 | 2052 | 1834 |
| beta_realm[1, 1] | Nearctic (1750–1900) | 0.18 (0.46) | 0.19 [-0.58, 0.90] | 1.001 | 2061 | 1984 |
| beta_realm[2, 1] | Nearctic (1900–1975) | 1.37 (0.20) | 1.37 [1.05, 1.70] | 1.000 | 1927 | 1795 |
| beta_realm[3, 1] | Nearctic (1975–2025) | 0.58 (0.20) | 0.59 [0.26, 0.91] | 1.001 | 1963 | 1918 |
| beta_realm[1, 2] | Palearctic (1750–1900) | -0.78 (0.32) | -0.77 [-1.32, -0.26] | 1.001 | 1994 | 1987 |
| beta_realm[2, 2] | Palearctic (1900–1975) | -0.49 (0.20) | -0.49 [-0.80, -0.17] | 1.000 | 2023 | 2027 |
| beta_realm[3, 2] | Palearctic (1975–2025) | -0.07 (0.16) | -0.07 [-0.32, 0.22] | 1.000 | 2036 | 1900 |
| beta_realm[1, 3] | Neotropical (1750–1900) | 0.80 (0.30) | 0.81 [0.30, 1.28] | 1.001 | 1960 | 1988 |
| beta_realm[2, 3] | Neotropical (1900–1975) | 0.31 (0.17) | 0.31 [0.03, 0.60] | 0.999 | 2152 | 1863 |
| beta_realm[3, 3] | Neotropical (1975–2025) | 0.31 (0.15) | 0.31 [0.06, 0.57] | 1.000 | 2156 | 1965 |
| beta_realm[1, 4] | Afrotropical (1750–1900) | 1.19 (0.25) | 1.19 [0.78, 1.60] | 1.001 | 1992 | 1623 |

| | | Posterior distribution | | MCMC convergence diagnostics | | |
|---|---|---|---|---|---|---|
| **Parameter** | **Description / Structural factor** | **Mean (SD)** | **Median [90% credible interval]**[1] | $\hat{R}$[2] | $ESS_{bulk}$[3] | $ESS_{tail}$[3] |
| beta_realm[2, 4] | Afrotropical (1900–1975) | 0.36 (0.19) | 0.36 [0.04, 0.67] | 1.000 | 1952 | 1905 |
| beta_realm[3, 4] | Afrotropical (1975–2025) | 0.74 (0.16) | 0.74 [0.49, 1.00] | 1.001 | 2140 | 1805 |
| beta_realm[1, 5] | Indomalayan (1750–1900) | 0.35 (0.50) | 0.39 [-0.49, 1.11] | 1.002 | 1945 | 1990 |
| beta_realm[2, 5] | Indomalayan (1900–1975) | -0.62 (0.23) | -0.62 [-1.01, -0.25] | 1.002 | 2040 | 2027 |
| beta_realm[3, 5] | Indomalayan (1975–2025) | 0.07 (0.17) | 0.07 [-0.21, 0.36] | 0.999 | 1910 | 1384 |
| beta_realm[1, 6] | Australasian (1750–1900) | -0.21 (0.40) | -0.20 [-0.84, 0.43] | 1.001 | 1954 | 1947 |
| beta_realm[2, 6] | Australasian (1900–1975) | 0.20 (0.17) | 0.20 [-0.09, 0.49] | 1.001 | 1847 | 1868 |
| beta_realm[3, 6] | Australasian (1975–2025) | -0.59 (0.19) | -0.60 [-0.89, -0.28] | 1.001 | 2093 | 1905 |
| beta_realm[1, 7] | Oceanian (1750–1900) | -0.45 (0.36) | -0.45 [-1.04, 0.10] | 1.001 | 2023 | 1792 |
| beta_realm[2, 7] | Oceanian (1900–1975) | 1.18 (0.17) | 1.17 [0.91, 1.48] | 1.001 | 2040 | 1942 |
| beta_realm[3, 7] | Oceanian (1975–2025) | 1.52 (0.18) | 1.52 [1.24, 1.82] | 1.000 | 2131 | 1793 |
| beta_realm[1, 8] | Antarctic (1750–1900) | -1.09 (0.75) | -1.05 [-2.38, 0.08] | 1.001 | 2113 | 1850 |
| beta_realm[2, 8] | Antarctic (1900–1975) | -2.31 (0.83) | -2.29 [-3.70, -1.03] | 1.002 | 1935 | 1862 |
| beta_realm[3, 8] | Antarctic (1975–2025) | -2.58 (0.93) | -2.53 [-4.23, -1.15] | 1.000 | 2060 | 1487 |
| **Survival Model \| Taxonomic group effects** | | | | | | |
| beta_taxon[1, 1] | Amphibians (1750–1900) | 0.14 (0.69) | 0.17 [-1.02, 1.29] | 1.001 | 1941 | 1949 |
| beta_taxon[2, 1] | Amphibians (1900–1975) | -0.97 (0.42) | -0.95 [-1.71, -0.33] | 1.000 | 2043 | 1834 |
| beta_taxon[3, 1] | Amphibians (1975–2025) | 1.06 (0.19) | 1.06 [0.76, 1.37] | 1.003 | 1955 | 2119 |
| beta_taxon[1, 2] | Arachnids (1750–1900) | -0.58 (0.56) | -0.55 [-1.51, 0.26] | 1.000 | 2013 | 1933 |
| beta_taxon[2, 2] | Arachnids (1900–1975) | -0.57 (0.47) | -0.55 [-1.38, 0.13] | 1.000 | 1938 | 2073 |
| beta_taxon[3, 2] | Arachnids (1975–2025) | -0.46 (0.25) | -0.45 [-0.89, -0.06] | 1.001 | 1669 | 1763 |
| beta_taxon[1, 3] | Birds (1750–1900) | 1.38 (0.36) | 1.39 [0.79, 1.96] | 1.000 | 1892 | 1801 |
| beta_taxon[2, 3] | Birds (1900–1975) | 1.20 (0.22) | 1.20 [0.84, 1.57] | 1.002 | 1804 | 1948 |
| beta_taxon[3, 3] | Birds (1975–2025) | 0.27 (0.24) | 0.28 [-0.12, 0.66] | 1.001 | 2095 | 2029 |
| beta_taxon[1, 4] | Corals (1750–1900) | 0.43 (0.73) | 0.41 [-0.72, 1.65] | 0.999 | 2126 | 1986 |
| beta_taxon[2, 4] | Corals (1900–1975) | 1.12 (0.82) | 1.17 [-0.32, 2.36] | 1.001 | 1893 | 1911 |
| beta_taxon[3, 4] | Corals (1975–2025) | 1.68 (0.86) | 1.75 [0.14, 2.97] | 1.003 | 1875 | 1937 |
| beta_taxon[1, 5] | Crustaceans (1750–1900) | 0.01 (0.65) | 0.00 [-1.09, 1.05] | 1.002 | 1983 | 1865 |
| beta_taxon[2, 5] | Crustaceans (1900–1975) | -0.12 (0.40) | -0.12 [-0.78, 0.51] | 1.003 | 1843 | 1910 |
| beta_taxon[3, 5] | Crustaceans (1975–2025) | -0.00 (0.23) | -0.00 [-0.39, 0.38] | 1.001 | 1937 | 1946 |
| beta_taxon[1, 6] | Ferns and allies (1750–1900) | -0.38 (0.59) | -0.36 [-1.36, 0.53] | 1.001 | 1822 | 1651 |
| beta_taxon[2, 6] | Ferns and allies (1900–1975) | -0.53 (0.47) | -0.52 [-1.32, 0.21] | 1.001 | 1922 | 1885 |
| beta_taxon[3, 6] | Ferns and allies (1975–2025) | -0.57 (0.35) | -0.56 [-1.16, -0.00] | 1.003 | 1889 | 1975 |
| beta_taxon[1, 7] | Fishes (1750–1900) | -0.11 (0.58) | -0.07 [-1.08, 0.80] | 1.003 | 1978 | 2048 |
| beta_taxon[2, 7] | Fishes (1900–1975) | -0.10 (0.27) | -0.10 [-0.55, 0.34] | 1.001 | 1936 | 1908 |
| beta_taxon[3, 7] | Fishes (1975–2025) | 0.31 (0.17) | 0.31 [0.01, 0.60] | 1.001 | 2207 | 2027 |

| | | Posterior distribution | | MCMC convergence diagnostics | | |
|---|---|---|---|---|---|---|
| **Parameter** | **Description / Structural factor** | **Mean (SD)** | **Median [90% credible interval]**[1] | **$\hat{R}$**[2] | **$ESS_{bulk}$**[3] | **$ESS_{tail}$**[3] |
| beta_taxon[1, 8] | Flowering plants (1750–1900) | -0.81 (0.30) | -0.81 [-1.31, -0.32] | 1.001 | 2130 | 1939 |
| beta_taxon[2, 8] | Flowering plants (1900–1975) | -0.59 (0.19) | -0.59 [-0.89, -0.28] | 1.001 | 2010 | 1841 |
| beta_taxon[3, 8] | Flowering plants (1975–2025) | -1.14 (0.16) | -1.14 [-1.39, -0.88] | 1.000 | 1859 | 1904 |
| beta_taxon[1, 9] | Gymnosperms (1750–1900) | -0.65 (0.59) | -0.60 [-1.68, 0.26] | 1.000 | 2048 | 1915 |
| beta_taxon[2, 9] | Gymnosperms (1900–1975) | -0.91 (0.47) | -0.89 [-1.71, -0.17] | 0.999 | 2069 | 1916 |
| beta_taxon[3, 9] | Gymnosperms (1975–2025) | -0.40 (0.36) | -0.39 [-1.02, 0.14] | 1.002 | 1821 | 1837 |
| beta_taxon[1, 10] | Insects (1750–1900) | -0.79 (0.45) | -0.77 [-1.53, -0.09] | 1.001 | 1888 | 1991 |
| beta_taxon[2, 10] | Insects (1900–1975) | 0.44 (0.20) | 0.44 [0.12, 0.77] | 1.001 | 1995 | 1978 |
| beta_taxon[3, 10] | Insects (1975–2025) | -0.78 (0.21) | -0.77 [-1.12, -0.45] | 1.001 | 1872 | 1910 |
| beta_taxon[1, 11] | Mammals (1750–1900) | 0.61 (0.41) | 0.61 [-0.06, 1.28] | 1.004 | 1871 | 1960 |
| beta_taxon[2, 11] | Mammals (1900–1975) | 1.69 (0.23) | 1.69 [1.30, 2.06] | 1.001 | 2114 | 2076 |
| beta_taxon[3, 11] | Mammals (1975–2025) | 0.67 (0.25) | 0.68 [0.26, 1.07] | 1.001 | 2033 | 2027 |
| beta_taxon[1, 12] | Molluscs (1750–1900) | 0.99 (0.37) | 0.98 [0.40, 1.61] | 1.002 | 1790 | 1907 |
| beta_taxon[2, 12] | Molluscs (1900–1975) | 0.31 (0.20) | 0.31 [0.00, 0.63] | 1.001 | 1805 | 1874 |
| beta_taxon[3, 12] | Molluscs (1975–2025) | 0.10 (0.16) | 0.10 [-0.18, 0.36] | 1.002 | 1964 | 1831 |
| beta_taxon[1, 13] | Reptiles (1750–1900) | -0.23 (0.35) | -0.21 [-0.80, 0.33] | 1.003 | 1993 | 1947 |
| beta_taxon[2, 13] | Reptiles (1900–1975) | -0.97 (0.30) | -0.96 [-1.48, -0.50] | 1.003 | 1806 | 1624 |
| beta_taxon[3, 13] | Reptiles (1975–2025) | -0.75 (0.20) | -0.75 [-1.07, -0.42] | 0.999 | 1842 | 1903 |
| **Survival Model \| Anthropogenic threats & multi-threat dominance** | | | | | | |
| gamma_threat[1] | Habitat loss severity potency (γ_1) | 1.91 (0.09) | 1.91 [1.76, 2.05] | 1.000 | 2089 | 1985 |
| gamma_threat[2] | Direct exploitation severity potency (γ_2) | 1.72 (0.13) | 1.72 [1.49, 1.93] | 0.999 | 2013 | 1837 |
| gamma_threat[3] | Disturbance severity potency (γ_3) | 1.40 (0.50) | 1.50 [0.40, 2.03] | 1.000 | 1914 | 1945 |
| gamma_threat[4] | Climate change severity potency (γ_4) | 1.00 (0.37) | 1.02 [0.34, 1.58] | 1.003 | 1987 | 1979 |
| gamma_threat[5] | Pollution severity potency (γ_5) | 1.48 (0.26) | 1.51 [1.01, 1.86] | 1.004 | 1887 | 1840 |
| gamma_threat[6] | Invasive species severity potency (γ_6) | 2.84 (0.08) | 2.84 [2.70, 2.97] | 1.003 | 2032 | 1745 |
| omega_cr | Competing-risks crowding index, ω_cr = 1/(1 + φ_cr) | 0.02 (0.02) | 0.02 [0.00, 0.05] | 1.004 | 1789 | 1834 |
| phi_cr | Competing-risks crowding concentration (φ_cr) | 237.88 (1412.69) | 63.00 [19.21, 649.16] | 1.000 | 1789 | 1834 |
| **Survival Model \| Assessment & discovery bias controls** | | | | | | |
| beta_bias | Comprehensive group coverage (is_comprehensive) | -0.79 (0.21) | -0.79 [-1.13, -0.43] | 1.001 | 1919 | 2074 |
| beta_u | Historical discovery bias loading (β_u) | 1.64 (0.13) | 1.64 [1.43, 1.85] | 0.999 | 2105 | 1869 |
| **Survival Model \| Hierarchical scale parameters & temporal evolution (SD)** | | | | | | |
| sigma_init | Initial group dispersion scale (SD), σ_init | 0.81 (0.17) | 0.79 [0.57, 1.12] | 1.005 | 1567 | 1753 |
| sigma_time | Random-walk innovation scale (SD), σ_time | 0.82 (0.13) | 0.82 [0.63, 1.04] | 1.003 | 1317 | 1790 |
| **Detection Bias Submodel \| Right-truncated undetected persistence** | | | | | | |
| persist_mean_yr | Hierarchical mean undetected persistence across taxonomic groups (years) | 22.33 (3.51) | 22.22 [16.74, 28.17] | 0.999 | 2035 | 1947 |
| persist_taxon_yr[1] | Amphibians undetected persistence (years) | 32.30 (2.87) | 32.28 [27.58, 37.07] | 1.003 | 1949 | 1865 |
| persist_taxon_yr[2] | Arachnids undetected persistence (years) | 25.01 (7.70) | 24.48 [12.95, 38.38] | 0.999 | 1912 | 1988 |

| | | Posterior distribution | | MCMC convergence diagnostics | | |
|---|---|---|---|---|---|---|
| **Parameter** | **Description / Structural factor** | **Mean (SD)** | **Median [90% credible interval]**[1] | $\hat{R}$[2] | $ESS_{bulk}$[3] | $ESS_{tail}$[3] |
| persist_taxon_yr[3] | Birds undetected persistence (years) | 21.33 (4.14) | 21.14 [14.75, 28.55] | 0.999 | 2028 | 2027 |
| persist_taxon_yr[4] | Corals undetected persistence (years) | 18.95 (7.22) | 18.86 [7.41, 30.85] | 1.001 | 2024 | 1901 |
| persist_taxon_yr[5] | Crustaceans undetected persistence (years) | 21.63 (6.72) | 21.31 [10.88, 33.15] | 1.000 | 2014 | 1900 |
| persist_taxon_yr[6] | Ferns and allies undetected persistence (years) | 21.69 (7.62) | 21.67 [9.06, 34.49] | 1.000 | 2198 | 1985 |
| persist_taxon_yr[7] | Fishes undetected persistence (years) | 25.58 (2.58) | 25.51 [21.48, 29.96] | 1.000 | 1961 | 1852 |
| persist_taxon_yr[8] | Flowering plants undetected persistence (years) | 22.44 (3.89) | 22.27 [16.41, 29.23] | 1.000 | 1995 | 1908 |
| persist_taxon_yr[9] | Gymnosperms undetected persistence (years) | 14.58 (6.27) | 14.01 [5.18, 25.38] | 0.999 | 2203 | 2072 |
| persist_taxon_yr[10] | Insects undetected persistence (years) | 31.57 (6.61) | 31.13 [21.48, 43.26] | 1.004 | 1972 | 1791 |
| persist_taxon_yr[11] | Mammals undetected persistence (years) | 17.41 (4.67) | 17.13 [10.35, 25.71] | 1.000 | 2077 | 1949 |
| persist_taxon_yr[12] | Molluscs undetected persistence (years) | 15.68 (2.46) | 15.52 [11.91, 19.86] | 1.000 | 2076 | 2071 |
| persist_taxon_yr[13] | Reptiles undetected persistence (years) | 25.97 (6.19) | 25.51 [16.50, 36.96] | 1.000 | 2048 | 1988 |
| sigma_persist_taxon | Between-taxon logit undetected-persistence scale (SD), σ_persist,taxon | 0.83 (0.31) | 0.78 [0.43, 1.45] | 1.000 | 1921 | 1675 |
| sigma_persist_sp | Within-taxon species logit undetected-persistence scale (SD), σ_persist,sp | 1.63 (0.11) | 1.62 [1.46, 1.82] | 1.001 | 2059 | 1944 |
| **Discovery Bias Submodel | Factor loadings & ordinal thresholds** | | | | | |
| gamma_w | Factor loading (Realm breadth → Latent u), γ_w (γ_v ≡ 1 fixed) | -1.44 (0.02) | -1.44 [-1.47, -1.41] | 1.000 | 2241 | 2047 |
| alpha_v[1] | Red List ordinal threshold 1 (α_v[1]) | 0.34 (0.15) | 0.35 [0.10, 0.58] | 1.001 | 2141 | 1834 |
| alpha_v[2] | Red List ordinal threshold 2 (α_v[2]) | 0.55 (0.15) | 0.55 [0.31, 0.78] | 1.001 | 2141 | 1800 |
| alpha_v[3] | Red List ordinal threshold 3 (α_v[3]) | 0.94 (0.15) | 0.95 [0.70, 1.18] | 1.001 | 2138 | 1835 |
| alpha_v[4] | Red List ordinal threshold 4 (α_v[4]) | 1.60 (0.15) | 1.61 [1.36, 1.84] | 1.001 | 2139 | 1839 |
| alpha_v[5] | Red List ordinal threshold 5 (α_v[5]) | 2.34 (0.15) | 2.34 [2.10, 2.57] | 1.001 | 2128 | 1839 |
| alpha_w[1] | Realm breadth ordinal threshold 1 (α_w[1]) | 0.82 (0.21) | 0.81 [0.48, 1.16] | 1.001 | 2128 | 1838 |
| alpha_w[2] | Realm breadth ordinal threshold 2 (α_w[2]) | 1.57 (0.21) | 1.56 [1.23, 1.91] | 1.001 | 2128 | 1802 |
| alpha_w[3] | Realm breadth ordinal threshold 3 (α_w[3]) | 1.97 (0.21) | 1.96 [1.63, 2.31] | 1.001 | 2131 | 1793 |
| alpha_w[4] | Realm breadth ordinal threshold 4 (α_w[4]) | 2.22 (0.21) | 2.22 [1.88, 2.57] | 1.001 | 2127 | 1798 |
| alpha_w[5] | Realm breadth ordinal threshold 5 (α_w[5]) | 2.46 (0.21) | 2.45 [2.12, 2.81] | 1.001 | 2125 | 1865 |
| alpha_w[6] | Realm breadth ordinal threshold 6 (α_w[6]) | 2.71 (0.21) | 2.70 [2.36, 3.05] | 1.001 | 2122 | 1789 |
| alpha_w[7] | Realm breadth ordinal threshold 7 (α_w[7]) | 3.04 (0.21) | 3.04 [2.70, 3.39] | 1.001 | 2130 | 1828 |
| **Discovery Bias Submodel | Latent cohort vulnerability scores (u)** | | | | | |
| u[1] | Amphibians (1750–1900) | -0.02 (0.15) | -0.02 [-0.26, 0.22] | 1.001 | 2113 | 1857 |
| u[2] | Amphibians (1900–1975) | 0.39 (0.15) | 0.39 [0.15, 0.62] | 1.001 | 2114 | 1929 |
| u[3] | Amphibians (1975–2025) | 0.64 (0.15) | 0.64 [0.40, 0.87] | 1.001 | 2121 | 1766 |
| u[4] | Arachnids (1750–1900) | 0.27 (0.16) | 0.27 [0.00, 0.54] | 1.002 | 2223 | 1937 |
| u[5] | Arachnids (1900–1975) | 0.45 (0.16) | 0.45 [0.19, 0.69] | 1.000 | 2156 | 1979 |
| u[6] | Arachnids (1975–2025) | 0.62 (0.15) | 0.63 [0.38, 0.87] | 1.001 | 2112 | 1981 |
| u[7] | Birds (1750–1900) | -0.55 (0.15) | -0.55 [-0.79, -0.32] | 1.001 | 2121 | 1861 |
| u[8] | Birds (1900–1975) | -0.06 (0.15) | -0.06 [-0.30, 0.17] | 1.001 | 2133 | 1725 |
| u[9] | Birds (1975–2025) | 0.25 (0.15) | 0.25 [0.01, 0.49] | 1.001 | 2128 | 1904 |

| | | **Posterior distribution** | | **MCMC convergence diagnostics** | | |
|---|---|---|---|---|---|---|
| **Parameter** | **Description / Structural factor** | **Mean (SD)** | **Median [90% credible interval]**[1] | **$\hat{R}$**[2] | **$ESS_{bulk}$**[3] | **$ESS_{tail}$**[3] |
| u[10] | Corals (1750–1900) | -1.08 (0.15) | -1.08 [-1.33, -0.84] | 1.000 | 2137 | 1825 |
| u[11] | Corals (1900–1975) | -1.02 (0.16) | -1.01 [-1.27, -0.76] | 1.001 | 2087 | 1854 |
| u[12] | Corals (1975–2025) | -0.83 (0.15) | -0.83 [-1.08, -0.58] | 1.001 | 2111 | 2053 |
| u[13] | Crustaceans (1750–1900) | -0.42 (0.15) | -0.42 [-0.67, -0.18] | 1.000 | 2151 | 1785 |
| u[14] | Crustaceans (1900–1975) | 0.08 (0.15) | 0.08 [-0.17, 0.31] | 1.001 | 2131 | 1827 |
| u[15] | Crustaceans (1975–2025) | 0.41 (0.15) | 0.42 [0.17, 0.65] | 1.001 | 2146 | 1863 |
| u[16] | Ferns and allies (1750–1900) | -0.35 (0.16) | -0.34 [-0.60, -0.10] | 1.000 | 2120 | 1964 |
| u[17] | Ferns and allies (1900–1975) | 0.16 (0.15) | 0.17 [-0.09, 0.41] | 1.001 | 2120 | 1861 |
| u[18] | Ferns and allies (1975–2025) | 0.50 (0.16) | 0.50 [0.25, 0.75] | 1.001 | 2154 | 1876 |
| u[19] | Fishes (1750–1900) | -0.80 (0.15) | -0.80 [-1.04, -0.57] | 1.001 | 2131 | 1911 |
| u[20] | Fishes (1900–1975) | -0.46 (0.15) | -0.46 [-0.70, -0.22] | 1.001 | 2135 | 1898 |
| u[21] | Fishes (1975–2025) | -0.13 (0.15) | -0.13 [-0.37, 0.11] | 1.001 | 2131 | 1820 |
| u[22] | Flowering plants (1750–1900) | -0.19 (0.15) | -0.19 [-0.43, 0.04] | 1.001 | 2125 | 1834 |
| u[23] | Flowering plants (1900–1975) | 0.35 (0.15) | 0.35 [0.11, 0.59] | 1.001 | 2148 | 1799 |
| u[24] | Flowering plants (1975–2025) | 0.60 (0.15) | 0.60 [0.36, 0.84] | 1.001 | 2140 | 1837 |
| u[25] | Gymnosperms (1750–1900) | -0.02 (0.15) | -0.02 [-0.27, 0.22] | 1.000 | 2112 | 1781 |
| u[26] | Gymnosperms (1900–1975) | 0.36 (0.16) | 0.36 [0.11, 0.61] | 1.001 | 2123 | 1902 |
| u[27] | Gymnosperms (1975–2025) | 0.64 (0.15) | 0.65 [0.40, 0.89] | 1.001 | 2170 | 1938 |
| u[28] | Insects (1750–1900) | -0.19 (0.15) | -0.18 [-0.42, 0.05] | 1.001 | 2123 | 1859 |
| u[29] | Insects (1900–1975) | 0.13 (0.15) | 0.13 [-0.11, 0.37] | 1.001 | 2136 | 1828 |
| u[30] | Insects (1975–2025) | 0.42 (0.15) | 0.42 [0.17, 0.65] | 1.001 | 2133 | 1832 |
| u[31] | Mammals (1750–1900) | -0.34 (0.15) | -0.34 [-0.59, -0.11] | 1.001 | 2141 | 1786 |
| u[32] | Mammals (1900–1975) | -0.02 (0.15) | -0.02 [-0.26, 0.22] | 1.001 | 2141 | 1906 |
| u[33] | Mammals (1975–2025) | 0.37 (0.15) | 0.37 [0.13, 0.61] | 1.000 | 2105 | 1863 |
| u[34] | Molluscs (1750–1900) | 0.04 (0.15) | 0.04 [-0.20, 0.27] | 1.001 | 2145 | 1865 |
| u[35] | Molluscs (1900–1975) | 0.37 (0.15) | 0.38 [0.13, 0.61] | 1.001 | 2149 | 1889 |
| u[36] | Molluscs (1975–2025) | 0.42 (0.15) | 0.43 [0.18, 0.66] | 1.001 | 2122 | 1792 |
| u[37] | Reptiles (1750–1900) | -0.22 (0.15) | -0.22 [-0.46, 0.01] | 1.001 | 2127 | 1896 |
| u[38] | Reptiles (1900–1975) | 0.04 (0.15) | 0.04 [-0.21, 0.28] | 1.001 | 2122 | 1913 |
| u[39] | Reptiles (1975–2025) | 0.34 (0.15) | 0.35 [0.10, 0.58] | 1.000 | 2155 | 1838 |

[1] Quantiles define the central 90% credible interval [q5, q95].

[2] Split potential scale reduction factor ($\hat{R} \leq 1.01$ indicates convergence across chains).

[3] Effective sample sizes for bulk and tail quantiles ($ESS \geq 1,000$ required for both across all active estimated parameters).

**Supplementary Table 4 | Species-pool complementarity versus dominant-threat masking gains across multi-threat combinations.** Exact posterior decomposition (median and 90% credible interval) of preventable extinctions ($\Delta E_S$) across all 57 multi-threat combinations ($k \geq 2$) for both historical hindcasts (1750–2025) and future mitigation forecasts (2025–2100), partitioning joint rescue into disjoint single-threat species pools ($\Delta E_{\text{pool}}$, where super-additive gain is structurally zero), additive single-threat rescues among species facing concurrent threats ($\Delta E_{\text{conc},1}$), and super-additive conservation gains ($\Delta E_{\text{sup}}$, further split between species without versus with active threats outside combination *S*).

| Threat combination (S) | Exposed species (1-threat / ≥2-threat) | Joint rescue ($\Delta E_S$) | Disjoint pools ($\Delta E_{\text{pool}}$) | Concurrent 1-sum ($\Delta E_{\text{conc},1}$) | Super-additive gain ($\Delta E_{\text{sup}}$) | Gain split (no ext. / +ext.) | Shares of $\Delta E_S$ (Pool / 1-sum / Gain) | Bonus versus 1-sum |
| --- | --- | --- | --- | --- | --- | --- | --- | --- |
| **Historical hindcast (1750–2025)** | | | | | | | | |
| All 6 threats | 35,368 / 52,406 | 1,414 [1,341, 1,487] | 391 [368, 412] | 514 [465, 568] | 508 [451, 560] | +508 / — | 28% / 36% / 36% | +56% |
| Invasive species + Habitat loss + Direct exploitation + Pollution + Climate change | 36,579 / 50,874 | 1,376 [1,304, 1,451] | 396 [373, 419] | 505 [457, 559] | 476 [419, 530] | +460 / +14 | 29% / 37% / 35% | +53% |
| Invasive species + Habitat loss + Direct exploitation + Pollution + Disturbance | 37,510 / 48,475 | 1,358 [1,282, 1,442] | 474 [447, 503] | 424 [378, 475] | 460 [406, 514] | +382 / +78 | 35% / 31% / 34% | +51% |
| Invasive species + Habitat loss + Direct exploitation + Climate change + Disturbance | 38,858 / 47,929 | 1,280 [1,208, 1,358] | 407 [380, 435] | 480 [435, 529] | 393 [347, 441] | +367 / +25 | 32% / 37% / 31% | +44% |
| Invasive species + Habitat loss + Pollution + Climate change + Disturbance | 52,728 / 28,350 | 1,040 [973, 1,119] | 427 [392, 470] | 415 [375, 456] | 197 [168, 227] | +177 / +19 | 41% / 40% / 19% | +23% |
| Habitat loss + Direct exploitation + Pollution + Climate change + Disturbance | 37,960 / 47,766 | 733 [672, 796] | 253 [232, 275] | 175 [137, 221] | 304 [257, 347] | +301 / +3 | 35% / 24% / 42% | +71% |
| Invasive species + Direct exploitation + Pollution + Climate change + Disturbance | 44,397 / 19,850 | 605 [558, 650] | 279 [259, 299] | 285 [256, 314] | 40 [31, 52] | +35 / +5 | 46% / 47% / 7% | +7% |
| Invasive species + Habitat loss + Direct exploitation + Pollution | 38,891 / 46,694 | 1,325 [1,248, 1,410] | 481 [453, 512] | 413 [368, 464] | 431 [377, 485] | +352 / +79 | 36% / 31% / 33% | +48% |
| Invasive species + Habitat loss + Direct exploitation + Climate change | 40,212 / 46,169 | 1,252 [1,176, 1,333] | 414 [386, 444] | 469 [426, 519] | 368 [324, 415] | +334 / +33 | 33% / 37% / 29% | +42% |
| Invasive species + Habitat loss + Direct exploitation + Disturbance | 41,915 / 42,966 | 1,240 [1,163, 1,323] | 498 [464, 534] | 383 [342, 428] | 358 [317, 404] | +278 / +80 | 40% / 31% / 29% | +41% |
| Invasive species + Habitat loss + Pollution + Climate change | 54,617 / 25,955 | 1,017 [949, 1,094] | 434 [397, 478] | 405 [366, 445] | 178 [150, 206] | +152 / +25 | 43% / 40% / 17% | +21% |
| Invasive species + Habitat loss + Pollution + Disturbance | 55,838 / 22,929 | 999 [928, 1,082] | 517 [475, 567] | 319 [285, 354] | 164 [137, 192] | +109 / +54 | 52% / 32% / 16% | +20% |
| Invasive species + Habitat loss + Climate change + Disturbance | 57,583 / 21,857 | 951 [883, 1,034] | 451 [409, 505] | 374 [339, 407] | 126 [106, 149] | +99 / +26 | 48% / 39% / 13% | +15% |
| Habitat loss + Direct exploitation + Pollution + Climate change | 39,342 / 46,000 | 709 [650, 773] | 257 [235, 280] | 167 [131, 214] | 284 [238, 325] | +276 / +7 | 36% / 24% / 40% | +67% |
| Habitat loss + Direct exploitation + Pollution + Disturbance | 40,104 / 43,141 | 703 [644, 767] | 277 [253, 302] | 145 [109, 190] | 281 [236, 323] | +252 / +28 | 39% / 21% / 40% | +67% |
| Habitat loss + Direct exploitation + Climate change + Disturbance | 42,142 / 42,405 | 638 [576, 702] | 264 [238, 291] | 147 [116, 187] | 226 [189, 260] | +215 / +10 | 41% / 23% / 36% | +55% |
| Invasive species + Direct exploitation + Pollution + Climate change | 45,056 / 17,750 | 597 [550, 642] | 284 [264, 305] | 276 [248, 305] | 36 [27, 47] | +31 / +5 | 48% / 46% / 6% | +6% |
| Invasive species + Direct exploitation + Pollution + Disturbance | 45,766 / 14,171 | 587 [541, 635] | 382 [354, 411] | 175 [154, 197] | 30 [24, 37] | +23 / +7 | 65% / 30% / 5% | +5% |
| Invasive species + Direct exploitation + Climate change + Disturbance | 45,486 / 14,342 | 572 [525, 617] | 294 [272, 316] | 252 [226, 279] | 25 [17, 34] | +19 / +6 | 51% / 44% / 4% | +5% |
| Habitat loss + Pollution + Climate change + Disturbance | 56,698 / 21,878 | 434 [382, 495] | 277 [244, 320] | 88 [66, 114] | 68 [47, 87] | +65 / +3 | 64% / 20% / 16% | +18% |
| Invasive species + Pollution + Climate change + Disturbance | 24,358 / 10,949 | 518 [473, 561] | 284 [261, 305] | 219 [196, 242] | 15 [8, 24] | +13 / +2 | 55% / 42% / 3% | +3% |
| Direct exploitation + Pollution + Climate change + Disturbance | 44,694 / 14,266 | 97 [77, 118] | 71 [57, 85] | 16 [12, 22] | 10 [7, 13] | +10 / 0 | 73% / 17% / 10% | +12% |
| Invasive species + Habitat loss + Direct exploitation | 43,511 / 40,869 | 1,213 [1,136, 1,297] | 507 [473, 545] | 370 [331, 413] | 335 [296, 381] | +256 / +80 | 42% / 31% / 28% | +38% |

| Threat combination (S) | Exposed species (1-threat / ≥2-threat) | Joint rescue ($\Delta E_S$) | Disjoint pools ($\Delta E_{\text{pool}}$) | Concurrent 1-sum ($\Delta E_{\text{conc},1}$) | Super-additive gain ($\Delta E_{\text{sup}}$) | Gain split (no ext. / +ext.) | Shares of $\Delta E_S$ (Pool / 1-sum / Gain) | Bonus versus 1-sum |
|---|---|---|---|---|---|---|---|---|
| Invasive species + Habitat loss + Pollution | 58,020 / 20,130 | 979 [909, 1,061] | 527 [483, 579] | 305 [272, 340] | 146 [122, 172] | +93 / +53 | 54% / 31% / 15% | +18% |
| Invasive species + Habitat loss + Climate change | 59,722 / 19,095 | 934 [864, 1,014] | 461 [417, 514] | 361 [328, 394] | 111 [94, 132] | +82 / +29 | 49% / 39% / 12% | +14% |
| Invasive species + Habitat loss + Disturbance | 61,974 / 14,977 | 921 [851, 1,005] | 551 [502, 613] | 267 [240, 295] | 102 [86, 120] | +54 / +48 | 60% / 29% / 11% | +12% |
| Habitat loss + Direct exploitation + Pollution | 41,753 / 41,000 | 680 [620, 745] | 282 [257, 310] | 136 [102, 181] | 262 [217, 303] | +233 / +28 | 42% / 20% / 39% | +63% |
| Habitat loss + Direct exploitation + Climate change | 43,768 / 40,296 | 618 [558, 683] | 269 [241, 298] | 138 [109, 179] | 210 [174, 243] | +197 / +13 | 44% / 22% / 34% | +52% |
| Habitat loss + Direct exploitation + Disturbance | 45,584 / 36,314 | 615 [556, 676] | 293 [263, 326] | 111 [83, 148] | 210 [176, 243] | +184 / +25 | 48% / 18% / 34% | +52% |
| Invasive species + Direct exploitation + Pollution | 46,305 / 11,861 | 581 [534, 627] | 394 [365, 423] | 160 [140, 180] | 27 [21, 32] | +20 / +7 | 68% / 28% / 5% | +5% |
| Invasive species + Direct exploitation + Climate change | 45,957 / 12,094 | 565 [520, 611] | 301 [279, 324] | 242 [216, 267] | 22 [15, 31] | +17 / +5 | 53% / 43% / 4% | +4% |
| Invasive species + Direct exploitation + Disturbance | 45,752 / 8,628 | 557 [512, 603] | 406 [376, 438] | 134 [118, 150] | 16 [13, 21] | +10 / +6 | 73% / 24% / 3% | +3% |
| Habitat loss + Pollution + Climate change | 58,886 / 19,095 | 418 [369, 480] | 283 [248, 328] | 79 [59, 104] | 56 [36, 74] | +53 / +3 | 68% / 19% / 13% | +15% |
| Habitat loss + Pollution + Disturbance | 60,281 / 15,178 | 412 [359, 476] | 306 [267, 357] | 53 [35, 75] | 52 [32, 71] | +43 / +9 | 75% / 13% / 13% | +14% |
| Invasive species + Pollution + Climate change | 23,381 / 9,342 | 512 [467, 554] | 291 [267, 313] | 208 [186, 230] | 12 [6, 21] | +11 / +2 | 57% / 41% / 2% | +2% |
| Invasive species + Pollution + Disturbance | 22,677 / 5,993 | 503 [458, 547] | 403 [369, 437] | 93 [81, 105] | 7 [4, 10] | +5 / +2 | 80% / 18% / 1% | +1% |
| Invasive species + Climate change + Disturbance | 21,116 / 6,744 | 494 [450, 537] | 315 [288, 341] | 171 [152, 189] | 8 [3, 17] | +7 / +1 | 64% / 35% / 2% | +2% |
| Habitat loss + Climate change + Disturbance | 62,505 / 14,044 | 367 [314, 431] | 293 [252, 345] | 56 [44, 70] | 18 [8, 28] | +16 / +2 | 80% / 15% / 5% | +5% |
| Direct exploitation + Pollution + Climate change | 45,317 / 11,911 | 92 [72, 112] | 70 [56, 85] | 14 [10, 18] | 8 [5, 10] | +7 / 0 | 77% / 15% / 9% | +9% |
| Direct exploitation + Pollution + Disturbance | 43,850 / 8,916 | 89 [71, 108] | 73 [58, 89] | 8 [5, 11] | 8 [5, 10] | +7 / 0 | 83% / 8% / 9% | +10% |
| Direct exploitation + Climate change + Disturbance | 45,407 / 8,128 | 73 [56, 91] | 61 [47, 75] | 9 [7, 13] | 2 [1, 4] | +2 / 0 | 84% / 13% / 3% | +3% |
| Pollution + Climate change + Disturbance | 21,876 / 5,741 | 28 [17, 41] | 22 [14, 32] | 3 [2, 6] | 2 [1, 3] | +2 / 0 | 81% / 12% / 7% | +7% |
| Invasive species + Habitat loss | 64,630 / 11,561 | 904 [835, 986] | 565 [513, 629] | 251 [224, 278] | 88 [76, 103] | +43 / +45 | 63% / 28% / 10% | +11% |
| Habitat loss + Direct exploitation | 47,713 / 33,574 | 597 [537, 660] | 301 [268, 335] | 100 [73, 137] | 196 [161, 227] | +170 / +25 | 50% / 17% / 33% | +49% |
| Invasive species + Direct exploitation | 46,089 / 6,062 | 551 [506, 597] | 422 [390, 456] | 115 [100, 129] | 14 [11, 17] | +8 / +5 | 77% / 21% / 2% | +3% |
| Habitat loss + Pollution | 62,951 / 11,757 | 397 [347, 459] | 314 [273, 366] | 42 [26, 62] | 41 [23, 57] | +33 / +7 | 79% / 11% / 10% | +11% |
| Invasive species + Pollution | 21,245 / 4,286 | 498 [452, 540] | 419 [382, 455] | 74 [64, 84] | 5 [2, 7] | +3 / +1 | 84% / 15% / 1% | +1% |
| Invasive species + Climate change | 19,615 / 5,108 | 489 [445, 532] | 326 [297, 353] | 157 [140, 174] | 6 [2, 15] | +6 / +1 | 67% / 32% / 1% | +1% |
| Invasive species + Disturbance | 17,390 / 2,161 | 481 [437, 524] | 452 [412, 492] | 27 [23, 31] | 1 [0, 3] | +1 / 0 | 94% / 6% / 0% | 0% |
| Habitat loss + Climate change | 65,151 / 10,664 | 355 [304, 418] | 301 [257, 353] | 45 [36, 58] | 9 [2, 16] | +8 / +1 | 85% / 13% / 3% | +3% |
| Habitat loss + Disturbance | 67,914 / 5,223 | 351 [299, 416] | 330 [281, 391] | 13 [8, 20] | 8 [1, 14] | +6 / +2 | 94% / 4% / 2% | +2% |
| Direct exploitation + Pollution | 44,096 / 6,415 | 83 [66, 103] | 73 [57, 89] | 5 [3, 8] | 6 [4, 8] | +5 / 0 | 87% / 6% / 7% | +8% |
| Direct exploitation + Climate change | 45,704 / 5,618 | 68 [51, 85] | 60 [46, 75] | 7 [5, 9] | 1 [0, 2] | +1 / 0 | 88% / 10% / 1% | +1% |
| Direct exploitation + Disturbance | 42,551 / 3,135 | 65 [50, 82] | 62 [48, 77] | 2 [1, 4] | 1 [0, 2] | +1 / 0 | 95% / 3% / 2% | +2% |

| Threat combination (S) | Exposed species (1-threat / ≥2-threat) | Joint rescue ($\Delta E_S$) | Disjoint pools ($\Delta E_{\text{pool}}$) | Concurrent 1-sum ($\Delta E_{\text{conc},1}$) | Super-additive gain ($\Delta E_{\text{sup}}$) | Gain split (no ext. / +ext.) | Shares of $\Delta E_S$ (Pool / 1-sum / Gain) | Bonus versus 1-sum |
|---|---|---|---|---|---|---|---|---|
| Pollution + Climate change | 20,524 / 4,010 | 23 [13, 36] | 21 [12, 30] | 2 [1, 4] | 1 [0, 2] | +1 / 0 | 88% / 9% / 4% | +4% |
| Pollution + Disturbance | 16,077 / 2,174 | 21 [12, 31] | 19 [11, 29] | 1 [0, 2] | 1 [0, 1] | +1 / 0 | 93% / 4% / 4% | +4% |
| Climate change + Disturbance | 15,941 / 2,249 | 9 [3, 19] | 8 [3, 17] | 1 [0, 2] | 0 [0, 0] | 0 / 0 | 91% / 6% / 2% | +2% |
| **Future mitigation forecast (2025–2100)** | | | | | | | | |
| All 6 threats | 35,368 / 52,406 | 1,641 [1,531, 1,768] | 459 [422, 498] | 539 [475, 616] | 643 [561, 725] | +643 / — | 28% / 33% / 39% | +65% |
| Invasive species + Habitat loss + Direct exploitation + Pollution + Climate change | 36,579 / 50,874 | 1,595 [1,483, 1,721] | 464 [427, 505] | 528 [464, 603] | 601 [523, 683] | +585 / +14 | 29% / 33% / 38% | +61% |
| Invasive species + Habitat loss + Direct exploitation + Pollution + Disturbance | 37,510 / 48,475 | 1,536 [1,415, 1,677] | 528 [483, 578] | 457 [397, 527] | 551 [474, 634] | +488 / +61 | 34% / 30% / 36% | +56% |
| Invasive species + Habitat loss + Direct exploitation + Climate change + Disturbance | 38,858 / 47,929 | 1,447 [1,328, 1,578] | 481 [437, 528] | 493 [436, 562] | 473 [407, 544] | +439 / +32 | 33% / 34% / 33% | +49% |
| Invasive species + Habitat loss + Pollution + Climate change + Disturbance | 52,728 / 28,350 | 1,175 [1,077, 1,282] | 503 [445, 568] | 421 [370, 470] | 251 [206, 296] | +230 / +20 | 43% / 36% / 21% | +27% |
| Habitat loss + Direct exploitation + Pollution + Climate change + Disturbance | 37,960 / 47,766 | 1,027 [928, 1,133] | 363 [327, 401] | 234 [180, 301] | 427 [360, 493] | +425 / +3 | 35% / 23% / 42% | +72% |
| Invasive species + Direct exploitation + Pollution + Climate change + Disturbance | 44,397 / 19,850 | 567 [520, 621] | 251 [227, 278] | 267 [236, 297] | 50 [35, 68] | +44 / +6 | 44% / 47% / 9% | +10% |
| Invasive species + Habitat loss + Direct exploitation + Pollution | 38,891 / 46,694 | 1,493 [1,378, 1,634] | 537 [490, 589] | 441 [385, 511] | 516 [441, 598] | +451 / +64 | 36% / 30% / 35% | +53% |
| Invasive species + Habitat loss + Direct exploitation + Climate change | 40,212 / 46,169 | 1,414 [1,298, 1,541] | 488 [445, 536] | 480 [423, 547] | 444 [380, 513] | +403 / +39 | 35% / 34% / 32% | +46% |
| Invasive species + Habitat loss + Direct exploitation + Disturbance | 41,915 / 42,966 | 1,368 [1,245, 1,508] | 562 [509, 621] | 400 [349, 458] | 408 [348, 475] | +339 / +68 | 41% / 29% / 30% | +43% |
| Invasive species + Habitat loss + Pollution + Climate change | 54,617 / 25,955 | 1,143 [1,046, 1,251] | 510 [453, 577] | 406 [359, 457] | 225 [182, 269] | +198 / +26 | 45% / 36% / 20% | +24% |
| Invasive species + Habitat loss + Pollution + Disturbance | 55,838 / 22,929 | 1,096 [990, 1,211] | 579 [514, 655] | 332 [290, 373] | 185 [146, 226] | +137 / +48 | 53% / 30% / 17% | +20% |
| Invasive species + Habitat loss + Climate change + Disturbance | 57,583 / 21,857 | 1,044 [943, 1,161] | 537 [473, 613] | 362 [323, 402] | 144 [112, 180] | +114 / +29 | 52% / 35% / 14% | +16% |
| Habitat loss + Direct exploitation + Pollution + Climate change | 39,342 / 46,000 | 992 [891, 1,097] | 368 [330, 407] | 223 [171, 289] | 397 [332, 463] | +389 / +7 | 37% / 23% / 40% | +68% |
| Habitat loss + Direct exploitation + Pollution + Disturbance | 40,104 / 43,141 | 961 [863, 1,071] | 389 [349, 434] | 195 [144, 258] | 376 [311, 441] | +349 / +26 | 41% / 20% / 39% | +64% |
| Habitat loss + Direct exploitation + Climate change + Disturbance | 42,142 / 42,405 | 879 [780, 986] | 378 [336, 423] | 194 [151, 252] | 305 [251, 361] | +290 / +13 | 43% / 22% / 35% | +54% |
| Invasive species + Direct exploitation + Pollution + Climate change | 45,056 / 17,750 | 555 [507, 609] | 253 [230, 281] | 258 [228, 287] | 44 [31, 61] | +38 / +6 | 46% / 46% / 8% | +9% |
| Invasive species + Direct exploitation + Pollution + Disturbance | 45,766 / 14,171 | 537 [487, 590] | 328 [297, 363] | 176 [155, 197] | 32 [24, 40] | +26 / +6 | 61% / 33% / 6% | +6% |
| Invasive species + Direct exploitation + Climate change + Disturbance | 45,486 / 14,342 | 521 [475, 572] | 268 [243, 297] | 226 [199, 252] | 27 [16, 42] | +21 / +6 | 52% / 43% / 5% | +5% |
| Habitat loss + Pollution + Climate change + Disturbance | 56,698 / 21,878 | 634 [556, 727] | 401 [346, 466] | 121 [90, 160] | 112 [77, 145] | +108 / +4 | 63% / 19% / 18% | +21% |
| Invasive species + Pollution + Climate change + Disturbance | 24,358 / 10,949 | 465 [421, 514] | 240 [216, 266] | 203 [178, 226] | 22 [12, 37] | +19 / +3 | 52% / 44% / 5% | +5% |
| Direct exploitation + Pollution + Climate change + Disturbance | 44,694 / 14,266 | 132 [105, 162] | 96 [76, 116] | 21 [15, 28] | 16 [11, 22] | +16 / +1 | 72% / 15% / 12% | +14% |
| Invasive species + Habitat loss + Direct exploitation | 43,511 / 40,869 | 1,340 [1,217, 1,475] | 573 [517, 637] | 382 [335, 439] | 382 [327, 449] | +315 / +68 | 43% / 29% / 29% | +40% |

| Threat combination (S) | Exposed species (1-threat / ≥2-threat) | Joint rescue ($\Delta E_S$) | Disjoint pools ($\Delta E_{pool}$) | Concurrent 1-sum ($\Delta E_{conc,1}$) | Super-additive gain ($\Delta E_{sup}$) | Gain split (no ext. / +ext.) | Shares of $\Delta E_S$ (Pool / 1-sum / Gain) | Bonus versus 1-sum |
|---|---|---|---|---|---|---|---|---|
| Invasive species + Habitat loss + Pollution | 58,020 / 20,130 | 1,069 [967, 1,181] | 590 [524, 668] | 314 [275, 355] | 164 [128, 202] | +115 / +48 | 55% / 29% / 15% | +18% |
| Invasive species + Habitat loss + Climate change | 59,722 / 19,095 | 1,022 [922, 1,132] | 547 [481, 627] | 347 [309, 385] | 126 [99, 159] | +95 / +31 | 54% / 34% / 12% | +14% |
| Invasive species + Habitat loss + Disturbance | 61,974 / 14,977 | 983 [882, 1,105] | 627 [551, 719] | 259 [230, 289] | 97 [78, 121] | +56 / +41 | 64% / 26% / 10% | +11% |
| Habitat loss + Direct exploitation + Pollution | 41,753 / 41,000 | 929 [834, 1,037] | 396 [355, 443] | 182 [132, 245] | 351 [288, 413] | +323 / +27 | 43% / 20% / 38% | +61% |
| Habitat loss + Direct exploitation + Climate change | 43,768 / 40,296 | 853 [756, 955] | 385 [342, 431] | 182 [139, 238] | 283 [230, 338] | +267 / +15 | 45% / 21% / 33% | +50% |
| Habitat loss + Direct exploitation + Disturbance | 45,584 / 36,314 | 833 [736, 938] | 416 [367, 469] | 144 [106, 197] | 271 [221, 322] | +245 / +25 | 50% / 17% / 33% | +49% |
| Invasive species + Direct exploitation + Pollution | 46,305 / 11,861 | 526 [477, 577] | 336 [303, 371] | 163 [143, 183] | 27 [20, 34] | +22 / +6 | 64% / 31% / 5% | +5% |
| Invasive species + Direct exploitation + Climate change | 45,957 / 12,094 | 511 [466, 563] | 273 [247, 303] | 215 [189, 240] | 23 [13, 38] | +18 / +5 | 54% / 42% / 5% | +5% |
| Invasive species + Direct exploitation + Disturbance | 45,752 / 8,628 | 494 [447, 543] | 355 [322, 392] | 126 [110, 141] | 13 [9, 17] | +8 / +5 | 72% / 25% / 3% | +3% |
| Habitat loss + Pollution + Climate change | 58,886 / 19,095 | 611 [534, 701] | 407 [352, 474] | 109 [80, 145] | 94 [61, 125] | +89 / +5 | 67% / 18% / 15% | +18% |
| Habitat loss + Pollution + Disturbance | 60,281 / 15,178 | 586 [506, 679] | 432 [371, 506] | 76 [50, 109] | 77 [46, 105] | +64 / +12 | 74% / 13% / 13% | +15% |
| Invasive species + Pollution + Climate change | 23,381 / 9,342 | 456 [413, 503] | 243 [220, 271] | 193 [170, 216] | 18 [9, 33] | +16 / +3 | 53% / 42% / 4% | +4% |
| Invasive species + Pollution + Disturbance | 22,677 / 5,993 | 438 [395, 485] | 328 [296, 363] | 102 [88, 114] | 8 [4, 13] | +6 / +2 | 75% / 23% / 2% | +2% |
| Invasive species + Climate change + Disturbance | 21,116 / 6,744 | 432 [390, 478] | 274 [247, 305] | 145 [126, 164] | 12 [4, 26] | +11 / +1 | 63% / 34% / 3% | +3% |
| Habitat loss + Climate change + Disturbance | 62,505 / 14,044 | 533 [454, 625] | 424 [361, 501] | 74 [57, 96] | 33 [15, 53] | +29 / +4 | 80% / 14% / 6% | +7% |
| Direct exploitation + Pollution + Climate change | 45,317 / 11,911 | 123 [96, 152] | 94 [74, 115] | 17 [12, 23] | 12 [8, 16] | +12 / 0 | 76% / 13% / 10% | +11% |
| Direct exploitation + Pollution + Disturbance | 43,850 / 8,916 | 115 [92, 140] | 93 [74, 113] | 10 [7, 15] | 12 [7, 15] | +11 / +1 | 81% / 9% / 10% | +11% |
| Direct exploitation + Climate change + Disturbance | 45,407 / 8,128 | 97 [74, 123] | 82 [63, 104] | 11 [7, 14] | 4 [2, 6] | +4 / 0 | 85% / 11% / 4% | +4% |
| Pollution + Climate change + Disturbance | 21,876 / 5,741 | 45 [28, 68] | 36 [22, 52] | 5 [3, 10] | 4 [2, 6] | +4 / 0 | 80% / 12% / 9% | +9% |
| Invasive species + Habitat loss | 64,630 / 11,561 | 964 [863, 1,080] | 641 [564, 737] | 239 [211, 265] | 82 [67, 100] | +43 / +39 | 67% / 25% / 9% | +9% |
| Habitat loss + Direct exploitation | 47,713 / 33,574 | 809 [713, 914] | 424 [373, 483] | 129 [92, 180] | 252 [205, 301] | +227 / +24 | 53% / 16% / 31% | +46% |
| Invasive species + Direct exploitation | 46,089 / 6,062 | 486 [439, 534] | 368 [333, 405] | 108 [94, 121] | 10 [7, 13] | +6 / +4 | 76% / 22% / 2% | +2% |
| Habitat loss + Pollution | 62,951 / 11,757 | 564 [485, 655] | 441 [377, 517] | 62 [37, 92] | 61 [34, 87] | +51 / +10 | 78% / 11% / 11% | +12% |
| Invasive species + Pollution | 21,245 / 4,286 | 430 [387, 475] | 339 [305, 375] | 86 [74, 97] | 5 [3, 8] | +4 / +2 | 79% / 20% / 1% | +1% |
| Invasive species + Climate change | 19,615 / 5,108 | 424 [383, 469] | 281 [253, 313] | 132 [114, 149] | 11 [3, 24] | +10 / +1 | 66% / 31% / 2% | +3% |
| Invasive species + Disturbance | 17,390 / 2,161 | 408 [365, 452] | 382 [343, 423] | 25 [21, 28] | 1 [0, 3] | +1 / 0 | 94% / 6% / 0% | 0% |
| Habitat loss + Climate change | 65,151 / 10,664 | 514 [436, 605] | 433 [366, 511] | 60 [46, 79] | 21 [5, 37] | +19 / +2 | 84% / 11% / 4% | +4% |
| Habitat loss + Disturbance | 67,914 / 5,223 | 497 [418, 591] | 467 [395, 557] | 17 [11, 27] | 11 [2, 20] | +9 / +2 | 94% / 3% / 2% | +2% |
| Direct exploitation + Pollution | 44,096 / 6,415 | 106 [83, 130] | 91 [71, 112] | 7 [4, 10] | 8 [5, 11] | +8 / 0 | 86% / 6% / 8% | +9% |
| Direct exploitation + Climate change | 45,704 / 5,618 | 89 [67, 115] | 80 [60, 102] | 7 [5, 10] | 2 [1, 4] | +2 / 0 | 90% / 8% / 2% | +2% |
| Direct exploitation + Disturbance | 42,551 / 3,135 | 82 [63, 102] | 78 [60, 97] | 3 [2, 4] | 2 [0, 3] | +2 / 0 | 95% / 3% / 2% | +2% |

| Threat combination (S) | Exposed species (1-threat / ≥2-threat) | Joint rescue ($\Delta E_S$) | Disjoint pools ($\Delta E_{\text{pool}}$) | Concurrent 1-sum ($\Delta E_{\text{conc},1}$) | Super-additive gain ($\Delta E_{\text{sup}}$) | Gain split (no ext. / +ext.) | Shares of $\Delta E_S$ (Pool / 1-sum / Gain) | Bonus versus 1-sum |
|---|---|---|---|---|---|---|---|---|
| Pollution + Climate change | 20,524 / 4,010 | 37 [21, 59] | 32 [18, 50] | 3 [1, 7] | 2 [0, 3] | +2 / 0 | 87% / 9% / 5% | +5% |
| Pollution + Disturbance | 16,077 / 2,174 | 30 [17, 45] | 27 [16, 40] | 1 [1, 4] | 2 [0, 3] | +1 / 0 | 90% / 5% / 5% | +6% |
| Climate change + Disturbance | 15,941 / 2,249 | 17 [7, 38] | 16 [6, 35] | 1 [0, 3] | 0 [0, 1] | 0 / 0 | 93% / 5% / 2% | +2% |

*Notes:* For any multi-threat combination $S$ ($k \geq 2$), draw-level preventable extinctions satisfy the exact identity $\Delta E_S = \Delta E_{\text{pool}} + \Delta E_{\text{conc},1} + \Delta E_{\text{sup}}$, where $\Delta E_{\text{pool}} + \Delta E_{\text{conc},1} = \Sigma_{j \in S} \Delta E_{\{j\}}$ is the additive single-threat sum. Species exposed to only one threat in $S$ ($m_S = 1$; *Disjoint pools*) contribute purely additively ($\Delta E_{\text{sup}} \equiv 0$). All super-additive conservation gains ($\Delta E_{\text{sup}} > 0$) originate in species facing concurrent threats ($m_S \geq 2$), partitioned in *Gain split* between species facing no threats outside $S$ (*no ext.*, $m_{S^c} = 0$) and species also carrying unremoved outside threats (*+ext.*, $m_{S^c} \geq 1$).
